# Conformational plasticity of the binding cavity influences ligand recognition in *Bacillus cereus* TSPO

**DOI:** 10.64898/2026.12.20.775625

**Authors:** Mohyeddine Taleb, Eric Hénon, Julien Diharce, Catherine Etchebest, Catherine Duport, Frédéric Bihel, Jean-Jacques Lacapère, Luminita Duma

**Affiliations:** University of Reims Champagne-Ardenne, CNRS, ICMR UMR 7312, 51687 Reims, France; Université Paris Cité and Université de la Réunion, DSIMB, BIGR laboratory UMR S_1134, Hôpital Necker, 149 Rue de Sèvres, 75015 Paris, France; Avignon Université, INRAE, UMR SQPOV, F-84914, France; Laboratoire d’Innovation Therapeutique, UMR 7200, IMS MEDALIS, Faculty of Pharmacy, CNRS, Université de Strasbourg, Illkirch, France; Sorbonne Université, Ecole normale supérieure, PSL University, CNRS, Laboratoire des Biomolécules, LBM, 75005 Paris, France

**Keywords:** Molecular dynamics, Translocator protein (TSPO), Conformational analysis, Free energy landscape, IGMPlot, Ligand docking, Ligand-protein interaction, MM/PBSA

## Abstract

The Translocator Protein (TSPO) is an 18 kDa outer mitochondrial protein and a reference Positron Emission Tomography (PET) biomarker of neuroinflammatory and neurodegenerative diseases. How TSPO recognizes its chemically diverse ligands, and how its conformational dynamics shape the ligand recognition, remain poorly understood. We address this in *Bacillus cereus* TSPO (*Bc*TSPO), a bacterial homologue less characterized than its mammalian counterparts for its ligand interaction and physiological role. X-ray structures have been determined for *Bc*TSPO in apo and holo forms and show a tertiary fold and binding cavity similar to mouse TSPO (mTSPO). Triplicate 1 µs simulations of apo *Bc*TSPO in a DOPC bilayer identify six representative conformational states which differ in the geometry of the end of TM1 and of the loop Lp_1,2_. PK 11195, diazepam, Ro5-4864, protoporphyrin IX (PPIX), and HEME were docked into these clusters and into the X-ray conformation, and the resulting complexes simulated for 300 ns to test their stability. Among the obtained docked ligand into *Bc*TSPO (4RYI), our lowest-energy HEME pose reproduces the experimental hematin orientation in *Bc*TSPO reported in the literature (8VGU). Analysis by the independent gradient model (IGM) and molecular mechanics Poisson-Boltzmann surface area (MM/PBSA) decomposition shows that each protein conformation is retained over the simulations, while the ligand adapts its position into the binding cavity depending on the conformational evolution of the protein. Effective interaction enthalpies depend on the protein conformation. The the most favorable conformation differs among ligands and cannot be predicted from cavity volume only. Once normalized by ligand size, the four ligands are no longer energetically distinguishable. Therefore, these calculations discriminate between protein conformations rather than between ligands. In conclusion, ligand recognition in *Bc*TSPO appears as a mutual adjustment between a plastic cavity and a mobile ligand, mediated by conformation-specific contacts rather than by cavity size. These results will inform interaction studies of TSPO with its diverse ligands and guide the design of new ones.

## 1 Introduction

The Translocator Protein (TSPO) is an evolutionarily conserved protein mainly located in the outer mitochondrial membrane (OMM) (Veenman et al. 2004; Papadopoulos et al. 2006). TSPO was identified in peripheral tissues as a diazepam binding sites and therefore originally named the peripheral benzodiazepine receptor (PBR) (Braestrup et al. 1977). Various studies have demonstrated its implication in several key cellular processes, including homeostasis, mitochondrial respiration, apoptosis, porphyrin transport and stress induced cellular responses (Rupprecht et al. 2010; Lacapère and Papadopoulos 2024; Morin and Lacapère 2025). TSPO’s expression is upregulated in response to cellular stress and inflammation and its overexpression has been associated with various pathological conditions (Lacapère et al. 2020; Hiser et al. 2021). Notably, increased TSPO levels have been observed in neurodegenerative disorders such as Alzheimer’s disease and Parkinson’s disease, where TSPO is involved in neuroinflammation and contributes to the progression of neuronal damage, as well as in brain tumors and traumatic brain injury (Calsolaro and Edison 2016; Javalgekar et al. 2026). TSPO has therefore become not only a promising pharmacological target but also a potential biomarker of reactive gliosis and inflammation linked to various brain diseases or injuries and myocardial infarction (Lee et al. 2020; MacAskill et al. 2021; El Chemali et al. 2022; Laudette et al. 2025; Li et al. 2025). However, the precise physiological function of TSPO remains largely unknown. Numerous TSPO ligands have been developed and explored for the treatment of various diseases, including anxiety, depression, and neurodegenerative disorders. PK 11195 (isoquinoline carboxamide) is a high affinity ligand frequently used in Positron Emission Tomography (PET) as a biomarker for the diagnosis and the visualization of brain inflammation (El Chemali et al. 2022). Understanding the TSPO-ligand interactions at atomic level is crucial for elucidating the role of TSPO in the regulation of various physiological and pathological processes.

Although the first structures of mammalian and bacterial, included structures from mouse (mTSPO), *Bacillus cereus*, (*Bc*TSPO) and *Rhodobacter sphaeroides* (*Rs*TSPO) were published around the same time (Jaremko et al. 2014; Guo et al. 2015; Li et al. 2015b; Liu et al. 2023), *Bc*TSPO remains far less characterized compared to its mammalian counterparts with regard to its ligand interaction and physiological role. Among the bacterial species, *Bc*TSPO is known to bind various ligands, including PK 11195 and protoporphyrin IX (PPIX) (Issop et al. 2024). The protein has been implicated in several physiological processes in *B. cereus*, including energy metabolisms, redox homeostasis, porphyrin homeostasis, and virulence-associated functions (Duport et al. 2024; Duport and Armengaud 2025). These effects are influenced by oxygen availability (Duport et al. 2026). The involvement of *Bc*TSPO in redox homeostasis echoes the broader association between TSPO and oxidative stress described in other biological systems. Morin and Lacapère (Morin and Lacapère 2025) concluded that the most available evidence associates increased TSPO levels or ligand binding with elevated resistance to oxidative stress.

TSPO is an 18 kDa transmembrane protein comprising five transmembrane helices, (TM1-5) and a partially structured loop connecting TM1 and TM2 (residues 25-43 in the *Bc*TSPO sequence) referred to as Lp_1,2_, which has been proposed to contribute to ligand binding (Yeh et al. 2023). The alpha-helical organization of the transmembrane domains of mTSPO was initially demonstrated by solution NMR and further supported by circular dichroism analysis of the full-length protein (Murail et al. 2008). The first structure of bacterial *Rs*TSPO was obtained by cryo electron microscopy from tubular crystals (Korkhov et al. 2010). The experimentally determined structures of TSPO from *Bc*TSPO (Guo et al. 2015), *Rs*TSPO (Li et al. 2015a; Liu et al. 2023), and mTSPO (Jaremko et al. 2014) reveal a conserved overall fold across bacterial and mammalian TSPOs (Lacapère et al. 2020; Hiser et al. 2021). These structures were determined in the presence of different ligands: PK 11195 for mTSPO (Jaremko et al. 2014), PK 11195 or HEME for *Bc*TSPO (Guo et al. 2015; Qiu et al. 2025) and PPIX (Li et al. 2015b) or HEME for *Rs*TSPO (Liu et al. 2023). The structures of PK 11195 bound within the cavity of mTSPO and *Bc*TSPO are different (Lacapère et al. 2020; Hiser et al. 2021). The crystal structure of *Bc*TSPO in complex with hematin (8VGU) reveals that the porphyrin moiety is deeply embedded within the ligand cavity. The vinyl groups are inside the binding pocket formed by the upper region of the 5 α-helices, whereas the propionate groups are located between TM1 and TM2, at the bilayer contact surface (Qiu et al. 2025). It’s worth mentioning that the orientation of PPIX within the interaction site of *Rs*TSPO (4UC1) is inverted compared to that of hematin in *Bc*TSPO. This change in the ligand orientation questions the binding mode of heme derivatives. NMR, light, X-ray and neutron scattering studies have shown that mTSPO exhibits high conformational flexibility in the absence of bound ligands (Jaremko et al. 2015; Rivière et al. 2021; Combet et al. 2023; Duma et al. 2023). In contrast, several monomeric structures have been obtained for apo bacterial TSPOs (Guo et al. 2015) suggesting that their reduced conformational flexibility in the absence of the ligand may facilitate their crystallization.

Despite relatively low amino acid sequence identity (<30%) across species, TSPO proteins display conserved three-dimensional (3D) structure and share several biochemical properties, including the ability to bind structurally diverse ligands (Yeliseev et al. 1997; Fan et al. 2012). Early evidence for shared biochemical properties between bacterial and mammalian TSPOs came from the replacement of *Rs*TSPO by rat TSPO (Yeliseev et al. 1997), which retained ligand binding capacity and function. Qiu and coworkers showed that human TSPO1 can bind porphyrins, diazepam and PK 11195 within a “cavity” located in the middle of the five-helices bundle (Qiu et al. 2025). In contrast, cholesterol and its derivatives bind at the mammalian TSPO surface facing the membrane (Li and Papadopoulos 1998; Lacapère et al. 2001). If sterols are essential structural bricks of eukaryotic membranes, they are rare in bacteria (Rao et al. 2024). The broad ligand binding capacity of TSPO may suggest that despite sequence divergence, the protein maintains a conserved structural architecture. The recently determined crystal structure of the *Bc*TSPO-hematin complex confirms a highly conserved active site and a porphyrin-binding mode identified initially in *Rs*TSPO and found to be similar to that observed in mammalian TSPO (Li et al. 2015b; Liu et al. 2023; Qiu et al. 2025).

In this study, we investigate the conformational flexibility of apo *Bc*TSPO embedded in a DOPC membrane bilayer and characterize its interaction with structurally diverse ligands using molecular dynamics (MD) simulations and docking calculations. We selected the *Bc*TSPO structure (PDB ID 4RYI) as a relevant model system, given its structural similarity to mammalian and other bacterial TSPO species, as well as its suitability for in-depth computational studies (Guo et al. 2015). Thus, we first explored the conformational space of the *Bc*TSPO and identified six representative conformations from the clustering based on the contact maps. These clusters were then used to study the cluster-ligand binding with AutoDock. Structural stability of the predicted complexes was further assessed using MD simulations. Our approach provides a clear visualization of the binding patterns and the identification of key amino acid residues contributing to *Bc*TSPO-ligand complex stability. To our knowledge, this study provides the first comparative MD analysis of apo and ligand-bound *Bc*TSPO in lipid bilayers. Indeed, so far, most MD-based studies focused either on mTSPO structures from NMR or homology models from bacterial *Rs* and/or *Bc*TSPO X-ray structures (Xia et al. 2019; Dixon et al. 2021; Rao et al. 2024).

## 2 Materials and methods

### 2.1 Apo *Bc*TSPO molecular dynamics

#### 2.1.1 System building

The X-ray structure of *Bc*TSPO-ligand complex (4RYI), chain A only, was used for MD simulations and docking. The quality of the structure has been analyzed with ResProx server and compared to other TSPO structures available (Table S1). Prior to building the membrane system with CHARMM-GUI Membrane Builder web interface (Jo et al. 2007; Jo et al. 2008; Wu et al. 2014; Lee et al. 2016), hydrogen atoms were added with the PDB Reader & Manipulator tool (Jo et al. 2014; Park et al. 2023) apo *Bc*TSPO was obtained from 4RYI chain A by removing PK 11195. A DOPC (1,2-Dioleoyl-sn-glycero-3-phosphocholine) lipid bilayer consisting of 301 lipids (151 and 150 in the upper and lower leaflet, respectively) was constructed. The system was solvated with TIP3P water model (Jorgensen et al. 1983) and neutralized with NaCl (0.15 M, pH 7). To neutralize the net charge of the apo *Bc*TSPO (+4) 52 Na⁺ and 56 Cl⁻ were added.

#### 2.1.2 Simulation conditions

All minimization, equilibration and production steps were performed using GROMACS 2024.3 (Abraham et al. 2015). For apo *Bc*TSPO, we performed triplicate 1 µs calculations (distinct system preparation for each replicate to provide a statistical ensemble of trajectories rather a single trajectory). The Amber force field (ff19SB) was chosen for the protein (Tian et al. 2020) and lipid21 for the DOPC lipids (Dickson et al. 2022). Although the ff19SB force field was originally optimized with the OPC water model to improve the prediction of helical content, the TIP3P water model (Jorgensen et al. 1983) was explicitly selected here to maintain optimal thermodynamic consistency with the lipid21 force field, which was primarily parameterized and validated using TIP3P for an accurate reproduction of lipid bilayer properties (Tian et al. 2020; Dickson et al. 2022).

Long-range electrostatic interactions were computed using particle mesh Ewald (PME) algorithm (Darden et al. 1993) with a 0.9 nm cutoff while short-range van der Waals interactions were truncated at 0.9 nm with energy and pressure dispersion corrections applied (DispCorr = EnerPres). All bonds involving hydrogen atoms were constrained using the LINCS algorithm under rectangular periodic boundary conditions with a 2 fs integration timestep (1 fs during early NVT equilibration). Energy minimization was performed using the steepest descent method for 5000 steps, with the maximum force convergence criterion of F_max_ < 1000 kJ mol^-1^ nm^-1^, to remove any initial steric clashes and hindrances. Position restraints were applied to the protein backbone (4000 kJ mol^-1^ nm^-2^), side chains (2000 kJ mol^-1^ nm^-2^), and lipids (1000 kJ mol^-1^ nm^-2^), along with dihedral restraints 1000 kJ mol^-1^ rad^-2^).

A 6-step equilibration phase was performed to relax the membrane and solvent environment around the protein or protein-ligand complex. Steps 6.1 and 6.2 were run under the NVT ensemble (1 fs step; 125 ps each). Steps 6.3 to 6.6 were conducted under the NPT ensemble (2 fs step; 250 to 500 ps each) with progressive relaxation of positional and dihedral restraints down to a residual backbone restraint of 50 kJ mol^-1^ rad^-2^ in step 6.6. Temperature was maintained at 303.15 K using the V-rescale thermostat (τ_t_ = 1.0 ps) across the different components, and pressure was coupled semi-isotropically at 1.0 bar from step 6.3 onward using the C-rescale barostat with a coupling time constant of τ_p_ = 5.0 ps and a compressibility of 4.5×10^-5^ bar^-1^ in both directions. Simulations were run under rectangular periodic boundary conditions. Fully unrestrained production runs were executed in the NPT ensemble under identical temperature and pressure conditions. The choice of performing the simulations at ∼30°C is motivated by different reasons: DOPC lipids are in the liquid-disordered phase which mimics the fluidity and dynamics of biological membranes; compatibility with the growing temperature range of *B. cereus* bacteria; proximity to physiological 37°C without potential noise or artifacts induced by increased lipid and protein dynamics. The system composition and simulation parameters for all steps are summarized in Tables S2 and S4.

### 2.2 Ligand preparation

*Bc*TSPO-ligand interactions were probed with five ligands which represent structural diversity: synthetic (PK 11195, diazepam, and Ro5-4864) and porphyrin (PPIX and HEME) ligands (Chart 1). Their 3D coordinates were obtained from established databases: either the PDB (https://www.rcsb.org/) or the ZINC database (https://zinc.docking.org/). HEME was extracted from 8E7W X-ray structures of *Rs*TSPO (central Fe^2+^ ion was treated as a rigid, non-covalent metal core during the rigid-receptor docking).

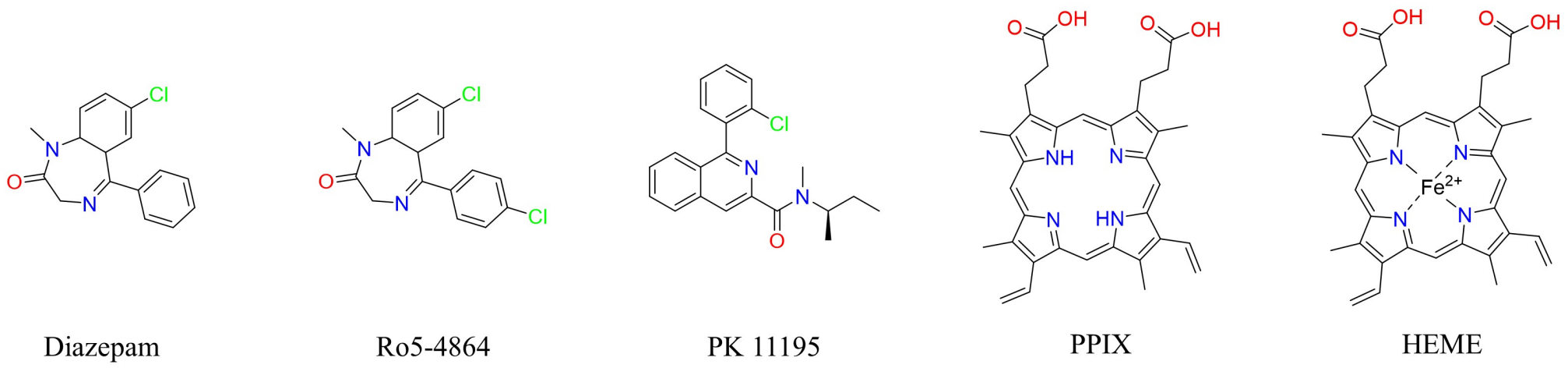

**Chart 1.** 2D structures of ligands for the complex studies with *Bc*TSPO. Synthetic ligands: diazepam (Valium), Ro5-4864 (4’-Chlorodiazepam), PK 11195 (isoquinoline carboxamide); porphyrin ligands: PPIX (Protoporphyrin IX), HEME.

### 2.3 Docking protocol

Prior to docking, both receptor and ligands were processed with MGL Tools (Sanner 1999; Morris et al. 2009). Rotatable bonds were defined for each ligand, and Gasteiger charges (Gasteiger and Marsili 1980) were calculated to ensure compatibility with the AutoDock 4.2.6 scoring function (Morris et al. 2009). Ligand volumes were computed and are reported in Table S9. The receptor was maintained as a rigid body (no flexible side chains were defined), while all ligands were treated as flexible with their active rotatable bonds allowed to rotate. Kollman charges were assigned to the protein atoms (Kollman et al. 2000). Docking calculations were carried out with AutoDock 4.2.6 using the Lamarckian Genetic Algorithm (LGA; population size of 300, maximum of 2.5 10^6^ energy evaluations per run, triplicate 20 independent runs).

To encompass the experimental binding site, ligands’ docking into the original X-ray *Bc*TSPO structure (4RYI) was performed by considering a grid box of 8000 Å³ (40×40×40 points, 0.5 Å) centered on the co-crystallized PK 11195 (coordinates (32.7, 31.6, 24.4) Å). Although the docking energies E_int_ of HEME reflect the steric and non-covalent fitting of the tetrapyrrole macrocycle within the cavity, explicit iron-coordination was not modeled in the calculations performed with AutoDock 4.2.6. To account for *Bc*TSPO conformational diversity, ensemble docking was performed against the six representative rigid cluster centroids (C1-C6) obtained from the 3 µs apo MD trajectory. A uniform grid box of 60×60×60 points (27000 Å³) with 0.5 Å spacing, centered at coordinates (50.9, 52.1, 39.5) Å corresponding to the W51 residue, was applied across all clusters to ensure identical binding site coverage. For each ligand-protein system (X-ray and C1-C6 clusters), the most favorable (lowest-energy) binding pose was selected for analysis.

### 2.4 Holo *Bc*TSPO molecular dynamics

All ligand poses come from docking. Like for apo *Bc*TSPO, docked *Bc*TSPO-ligand complexes were processed using CHARMM-GUI. Each complex was embedded in a DOPC lipid membrane bilayer, solvated with TIP3P water, and neutralized with 0.15 M NaCl following the same ion placement workflow. System-specific dimensions, total lipid counts, solvent molecules, and counter-ion numbers of the different docked clusters are summarized in Table S3. All components were assembled into the final system and simulation input files for GROMACS were generated using the same minimization, equilibration, and production protocols as for apo *Bc*TSPO (GROMACS 2024.3, ff19SB for the protein, lipid21 for lipid) and summarized in Table S4. The ligands were parameterized using the OpenFF force field. While docking was successfully performed for all five ligands, the subsequent MD simulations were restricted to complexes containing PK 11195, diazepam, Ro5-4864 and PPIX. Finally, for each docked complex, a 300 ns MD simulation was performed.

### 2.5 Data analysis

#### 2.5.1 Principal component analysis (PCA) of apo *Bc*TSPO data

PCA was conducted on the concatenated 3 µs trajectory. Motions from flexible loop regions and N-, C-termini were excluded (Amadei et al. 1993) to focus only on the backbone atoms of the transmembrane helical regions (TM1: residues 5-25; TM2: 43-70; TM3: 73-96; TM4: 99-122; TM5: 125-152). The covariance matrix of the atomic coordinates was constructed and diagonalized using the *gmx covar* and *gmx anaeig* tools from GROMACS (Abraham et al. 2015). The trajectory was then projected onto the first two principal components (PC1 and PC2). These projections were used to construct a 2D Gibbs free energy landscape (FEL) using *gmx sham* tools.

#### 2.5.2 Clustering analysis of apo *Bc*TSPO data

Intermolecular contacts and interaction matrices throughout the concatenated 3 µs production trajectory (30000 frames) were analyzed with CONAN (COntact ANalysis) tools (Mercadante et al. 2018) only on the Cα TM helical regions. The clustering was performed based on similarity of inter-residue contact maps calculated for all the frames of the trajectory and generated 10 clusters based on the analysis of the generated dendrograms. The representative conformations (centroids) from the most populated clusters were subsequently extracted from the trajectory using the MDAnalysis library (Michaud-Agrawal et al. 2011; Gowers et al. 2016). Based on PCA and CONAN analysis, six clusters were selected to serve as receptor for subsequent docking with diazepam, Ro5-4864, PK 11195, PPIX, and HEME ligands (Chart 1).

#### 2.5.3 Molecular Mechanics/Poisson-Boltzmann Surface Area (MM/PBSA)

The non-covalent interactions for each *Bc*TSPO-ligand complex during 300 ns trajectory were analyzed by estimating the binding free energy (Δ*G_bind_*) using the MM/PBSA approach (Genheden and Ryde 2015): Δ*G_bind_* = Δ*G_MM_* + Δ*G_solvation_* -*T*Δ*S*, where Δ*G_MM_* represents the molecular (electrostatic and van der Waals) mechanics energy, Δ*G_solvation_* the solvation free energy calculated with the Poisson-Boltzmann solvation model and *T*Δ*S* the entropy contribution, which was omitted (Δ*S* = 0). This approximation avoids high computational cost and statistical uncertainties associated with normal mode analysis, which can otherwise compromise relative binding energy ranking across complex receptor ensembles (Valdés-Tresanco et al. 2021). All calculations were performed with the gmx_MMPBSA tool and parameters used are all indicated in the SM. Each complex (four ligands: diazepam, Ro5-4864, PK 11195, PPIX; seven states: X-ray BcTSPO and up to six CONAN cluster conformations), was analyzed over frames saved every 100 ps, i.e. from 500 to 3000 of the 300 ns trajectory (first 50 ns discarded as equilibration). The final reported *ΔG_bind_* (ΔTOTAL) represents the average value over all processed snapshots for each ligand. Per residue energy decomposition analysis identified strongest contributions.

#### 2.5.4 Independent Gradient Model (IGM)

To further quantify the non-covalent interactions (NCIs) in each protein-ligand complex, we used the IGM approach (Lefebvre et al. 2017) implemented in the IGMPlot software (Lefebvre et al. 2023). This original approach characterizes and quantifies electronic interactions between molecular fragments based on a local descriptor, δg, which here refers to its intermolecular component between the two defined fragments. δg is computed at each node of a grid encompassing the molecular system. This versatile methodology, applicable to both wave-function-derived and promolecular electron densities, extends to intermolecular fragment analysis of large assemblies (Wu et al. 2023a), including protein-ligand complexes (Wu et al. 2023b). The grid step employed for IGM analyses was 0.09 Å in each of the x, y and z dimensions.

The analysis was uniquely adapted to assess protein-ligand contacts in both static docked poses and MD simulations. In the case of static docked poses, the best-scoring docked pose for each protein-ligand complex was analysed and the 3D δg isosurfaces were visualized in ChimeraX to locate key intermolecular contact regions (promolecular electron density). Their shapes confirm the interaction nature: disc-like for directional hydrogen bonds and extended, sheet-like for dispersion-dominated (van der Waals) contacts. In addition, the integrated local descriptor δg was used to quantify the protein-ligand contact (Δg), and to estimate the individual contribution (Δg_i_) of each amino acid to complex formation, plotting the resulting values as histograms.

The IGM analysis was also extended to the molecular dynamics trajectories. Individual frames were extracted from each trajectory, with the protein and ligand defined as separate fragments, to compute the global interaction (Δg) and individual amino acid contributions (Δg_i_) for each snapshot. These values were then time-averaged across all analyzed frames to characterize the persistent interaction footprint. Compared to traditional binary contact analyses based on arbitrary distance cutoffs (e.g., 3.5-4.0 Å), this IGM-based approach provides a continuous, electron density-based measure of contact intensity over time. This allowed us to track how per-residue Δg_i_ profiles evolve along the MD trajectories and across conformational clusters, directly capturing how protein flexibility modulates ligand-protein contacts and distinguishing persistent anchor residues from transient or peripheral ones. It is worth noting that, while IGM is an effective cutoff-free visualization tool on static docked poses, its global integrated score (Δg) should not be directly compared to docking scores. This mismatch stems from AutoDock softening the repulsive van der Waals potential to mimic local protein breathing, allowing minor steric clashes that cause massive spikes in Δg. MD trajectories, which avoid such substantial steric clashes, provide a better framework for leveraging the integrated Δg score.

## 3 Results

### 3.1 Validation of 3D *Bc*TSPO structure

Since the experimental structures can be affected by different parameters (solubilization conditions, non-native environment, etc.), we first performed a structure validation check (Guo 2020). The structure of *Bc*TSPO was evaluated using the validation tools ResProx (http://www.resprox.ca/) and compared to other experimental structures from *Rs*TSPO and mTSPO (Table S1). The analysis revealed that the *Bc*TSPO X-ray structure exhibits favorable structural quality scores across most MolProbity metrics. This includes low clash scores, excellent Ramachandran plot statistics (>98% in favored regions), and good rotamer geometry. Furthermore, the 2.01 Å resolution predicted by ResProx for the *Bc*TSPO structure is better than dimer reported resolution (4RYI, 3.49 Å). This confirms that the *Bc*TSPO X-ray structure represents a suitable model for the present docking and simulation studies.

### 3.2 Apo *Bc*TSPO stability and flexibility

The *Bc*TSPO’s dynamics throughout the 1 µs trajectory was evaluated by analyzing the overall stability of the protein structure for three replicates. After 200 ns, the backbone root mean square deviation (RMSD) (Figure 1A) reaches a plateau at 2.0 Å on average. As expected for a transmembrane protein, the gyration radius (Rg) remained stable at around 16.3 ± 0.1 Å throughout the simulation with minor fluctuations (Figure S1), suggesting that the apo *Bc*TSPO’s structure maintains its overall fold and membrane anchoring in the absence of ligand.

**Figure 1:**
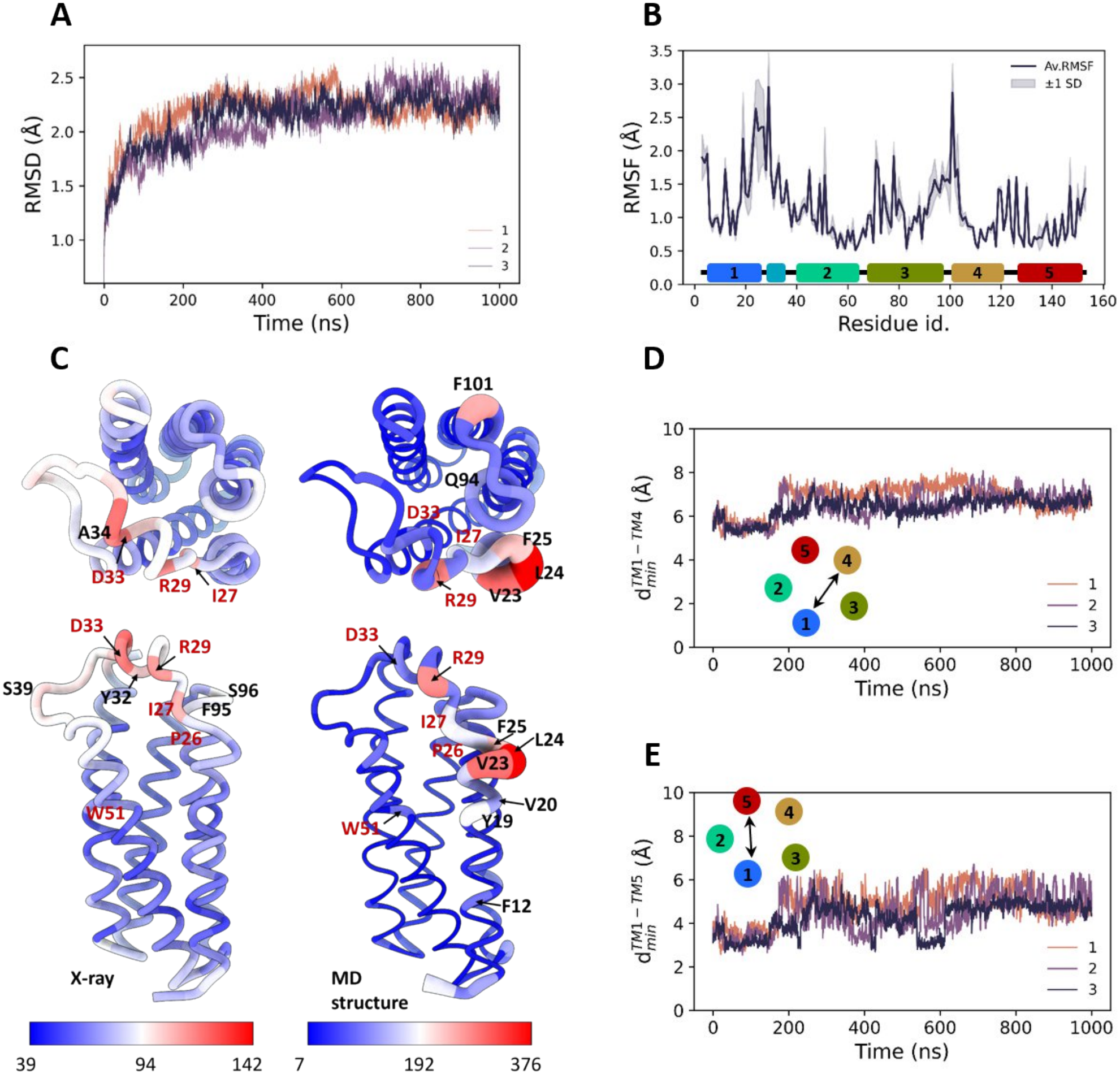
Molecular dynamics analysis of apo BcTSPO for three independent 1 µs replicates. A) RMSD of the protein backbone over time. B) Protein RMSF (black line) of individual residues over time calculated over the three replicates. The light grey region corresponds to the standard deviation of the replicates. The secondary structure is illustrated above the x axis. C) Top and lateral views of the 3D BcTSPO structure cartoon colored by B-factor to highlight flexible residues. If the B-factor of the experimental X-ray structure is stabilized by the presence of the PK 11195 ligand, this is not the case for the apo BcTSPO MD structure. The protein B-factor values were obtained from the RMSF values averaged over the replicates. The color gradient ranges from blue (low RMSF) to white (intermediate RMSF) and red (high RMSF, highly flexible regions). D) Minimum distance between transmembrane helices TM1 and TM4, 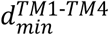. E) Minimum distance between transmembrane helices TM1 and TM5, 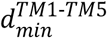, over time.

Figure 1B shows the Cα *Bc*TSPO root mean square fluctuation (RMSF) of each residue with least-square fit on experimental orientation (step2_orient.gro from CHARMM-GUI, with no prior minimization) to identify flexible residues and therefore regions undergoing conformational change. The shaded regions correspond to the standard deviation and highlight residues undergoing significant movement over the three replicates. As expected, due to motion restrictions caused by the lipid bilayer, RMSF values are lower for residues in TM helices than for those located in the loops. However, moderate fluctuations (1.5 to 2 Å) are observed for residues of the TM domains, like F12, M45, M49, W51, F71, K72, F78 and W147, which may contribute to local conformational changes. Residues spanning positions at the end of TM1 and the loop Lp_1,2_ (Y19, V23 to I27), as well as F101 located at the beginning of TM4, are characterized by high fluctuations (i.e., above 2 Å). The highest RMSF (∼3 Å) is obtained for R29 in the flexible Lp_1,2_ loop (Figure 1B). We compared B-factors estimated from the apo *Bc*TSPO RMSF to those of two experimental structures: 4RYI for the complex formed with PK 11195 and 4RYM for *Bc*TSPO without ligand bound (Table S5). The RMSF values were converted into a theoretical B-factor (Figure S2) and mapped onto the 3D structure using ChimeraX (Figure 1C). These results show that the most flexible regions are located near the ligand binding cavity and could therefore influence protein-ligand interactions.

It has been shown that the space within the 5 helices can accommodate not only ligands but also water, solvent molecules and ions (Lacapère et al. 2020). We therefore monitored its evolution over time by measuring the minimum distance between the transmembrane helices. While the 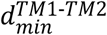 and 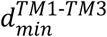 remain constant (Figure S3), 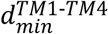 has a larger average minimum distance (6.6 ± 0.7 Å, Figure 1D) than 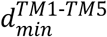 (4.5 ± 1.0 Å, Figure 1E) whereas its temporal evolution has a smaller amplitude. These changes of the minimum distance between transmembrane helices reflect size and shape modulation of the ligand binding cavity across the trajectory (see Figure S4). Visual inspection of the trajectory (Video 1) highlights a correlated motion of helices TM1 and TM4 that modulates the binding cavity volume.

To investigate the nature of the inter-helical dynamics identified above, we performed a contact map analysis across the 3 µs concatenated trajectories using the CONAN tool (Figure 2). The average contact map reveals a well-defined diagonal pattern corresponding to intra-helical contacts, as well as stable off-diagonal regions reflecting persistent inter-helical packing interactions, notably between TM1-TM2 and TM1-TM3. Interestingly, the contact map results are consistent with the large fluctuations of 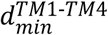 and 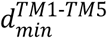 described above, and with the correlated motion observed in Video1. The analysis of specific residue pairs defining the minimum inter-helical distances (Table S6) provides further details. At the TM1-TM2 interface, closest contacts between the side chains of Y15-A52 and S7-N67 are dominant across the three replicates. The TM1-TM3 minimum distance is replicate-dependent: S21-Y84 represents the most frequent contact pair in replicates 1 and 2, whereas L17-Y84 and S21-Q88 become predominant in replicate 3. This variability indicates that TM1-TM3, despite maintaining a constant minimum distance, is sensitive to the local side-chain rearrangements across independent trajectories. In contrast, the TM1-TM4 and TM1-TM5 interfaces, which exhibit fluctuations, are characterized by consistent residue-pair contacts across all replicates. While TM1-TM2/TM3 maintain a stable core, TM1-TM4/TM5 undergo coordinated breathing motions that modulate binding cavity shape, as corroborated by dynamic cross-correlation matrix (DCCM) analysis. Overall, these contact distributions indicate a clear dynamic asymmetry across the helical bundle.

**Figure 2:**
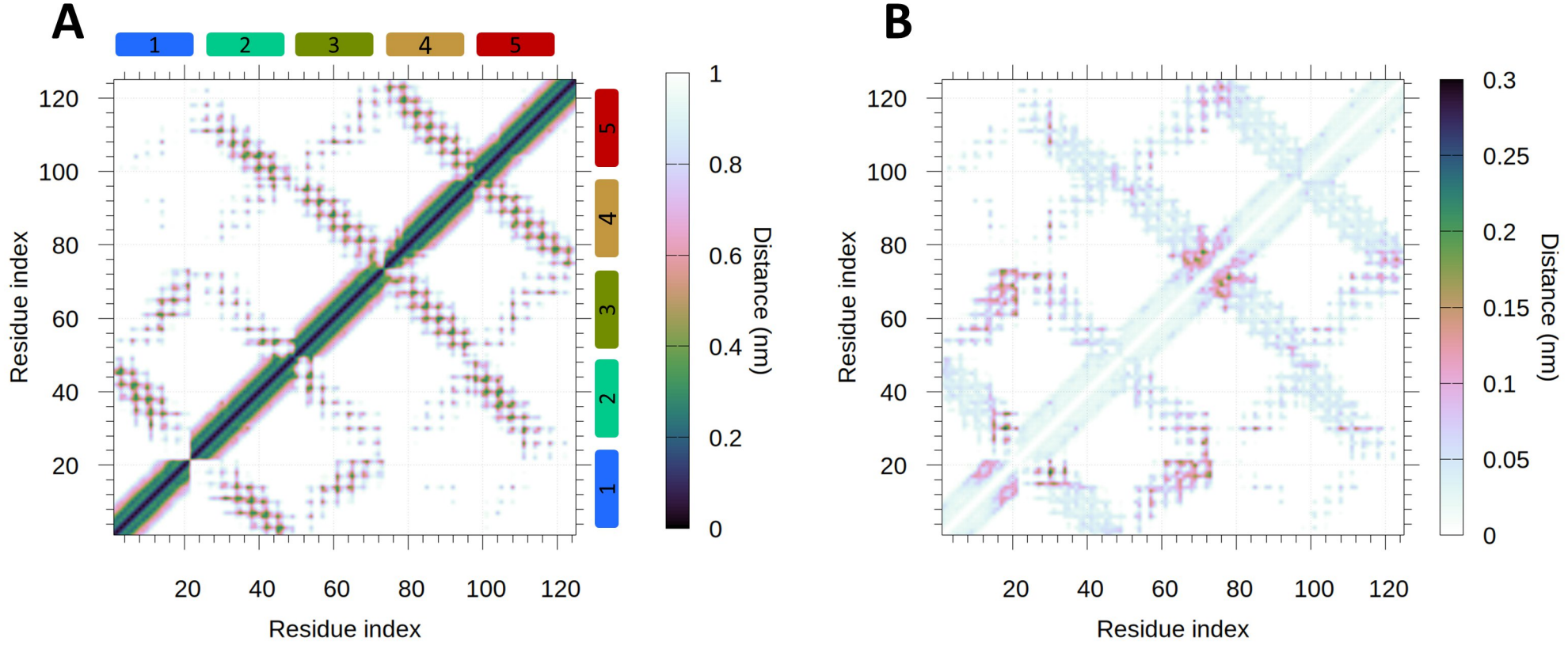
Conformational analysis of the concatenated 3 µs molecular dynamics trajectory of the apo BcTSPO. All analyses were performed using the CONAN tool by focusing only on the TM helical regions. A) The average contact map shows the mean distance between all residue pairs. Dark colors represent persistent contacts, such as those within helices (diagonal line) or stable inter-helical packing (off-diagonal spots). Helical regions are highlighted with a color code on each side of the graphic. The residue index corresponds to the concatenated TM1-TM5 residues. B) The standard deviation map of the average contact map.

To explore the dominant conformational motions of apo *Bc*TSPO, a principal component analysis (PCA) analysis (Amadei et al. 1993) was performed on the backbone atoms of the protein for the 3 µs concatenated trajectory. The resulting free energy landscapes (FELs), projected onto the first two principal components (PC1 and PC2), are shown as 2D and 3D views in Figure 3. PC1 represents the most important individual contribution (37.1% of variance) of the protein conformational motion (Figure 3). Visual inspection of the motion along PC1 (Video 2) reveals a concerted “breathing” movement involving a significant displacement of the TM1 helix relative to TM4, TM5 on the opposite side of the helical bundle as well as minor rearrangements in the flexible loop Lp_1,2_ and the region between TM3 and TM4. This motion may be attributed to the opening and closing of the binding cavity, consistent with the fluctuations observed previously in the minimum distance between TM1-4, TM1-5 (Figure 1D, E), and the presence of few contacts at these interfaces (Figure 2). Importantly, the binding cavity volume (Table S7) analysis performed with KVFinder (Guerra et al. 2021; Meng et al. 2023) confirms that these inter-helical distance changes contribute to volume variations of the binding pocket. The PC1/PC2 FEL plot in Figure 3 reveals that apo *Bc*TSPO explores multiple low-energy basins.

**Figure 3:**
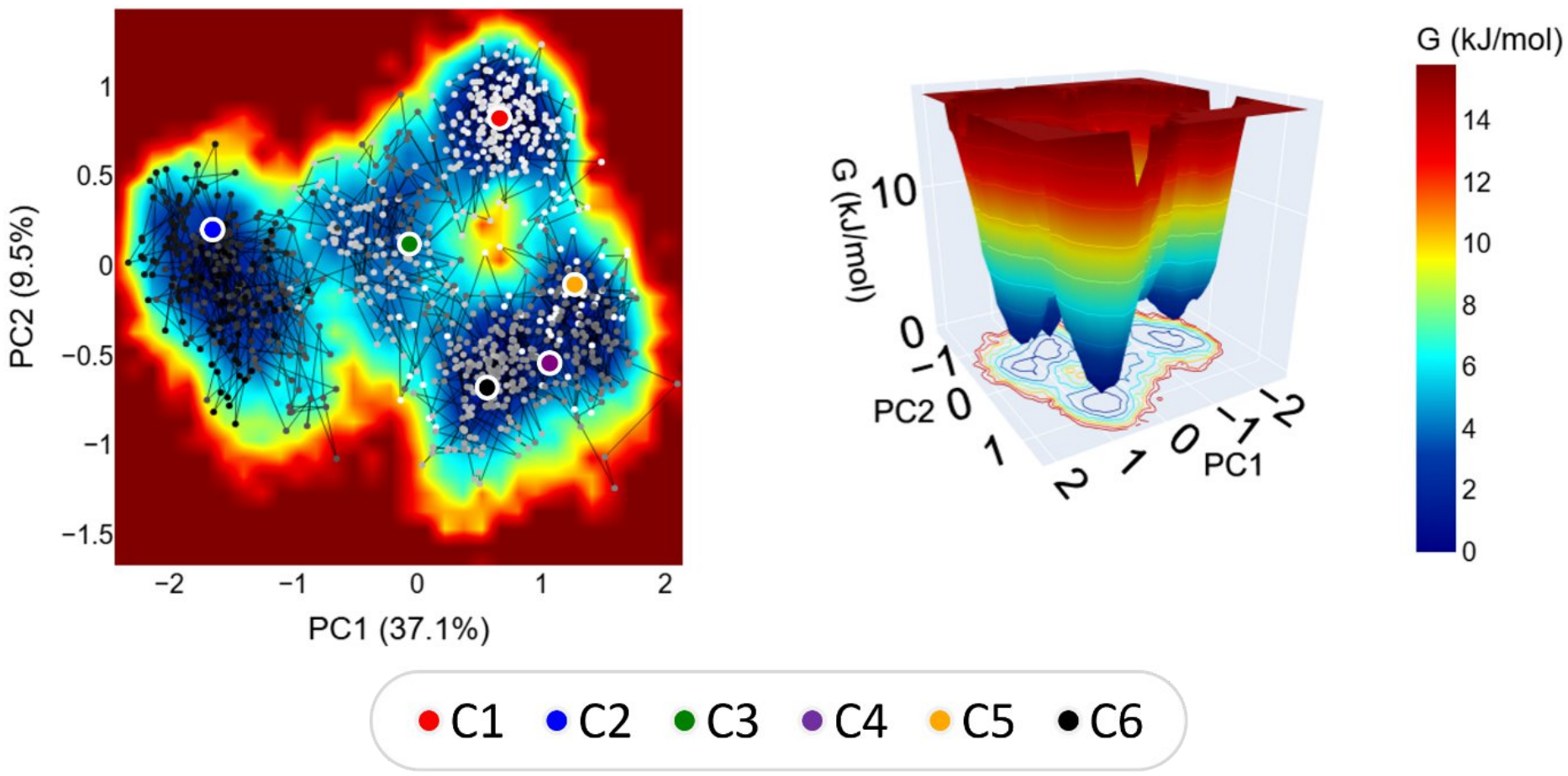
Conformational landscape of apo BcTSPO from PCA on the concatenated 3 µs trajectories while considering only the TM1-5 domains for the analysis of the major motions. The PCA was performed on the backbone atoms of the protein and the resulting conformational space is projected onto the first two principal components (PC1 and PC2). Clusters C1 to C6 identified with the CONAN tool were manually represented on the PCA conformational landscape based on the correspondence of frame numbers (see SM for details).

To further explore these conformational states, we performed a clustering analysis on the 3 µs concatenated trajectory using the CONAN tool, focusing again only on the TM1-5 domains (30000 frames). The trajectory frames were grouped based on shared inter-residue interaction networks (Figure S5). The resulting hierarchical dendrogram and interframe RMSD matrix reveal distinct periods of structural stability separated by transitional states. This analysis successfully identified six clusters (C1-C6): some shared across replicates (C4 sampled in all three replicates and C5 sampled in runs 1 and 3) and others mainly sampled in a single replicate (C1 in run 1, C2 and C3 in run 2, C6 in run 3). Figure 3 shows that they are distributed across the principal conformational basins identified in the PCA represented as colored circles on the 2D FEL and are situated within the main low-energy basins (under the cyan level in 3D FEL Figure 3). Their relative free energies range from ∼0.7 kJ/mol for C1 to a maximum of only ∼5.9 kJ/mol for C3. While some clusters, such as C2 and C5, possess similar low free energy values (∼1.3 kJ/mol), they occupy distinct local minima on the landscape (Figure 3). The CONAN methodology distinguishes them as structurally distinct conformers based on their unique inter-residue contact maps. This indicates they represent separate, stable sub-states rather than transient or high-energy conformations.

The six cluster centroids were structurally compared to the X-ray conformation using matchmaker tools in ChimeraX (Meng et al. 2023). The close alignment of all six clusters with 4RYI (Table S7, Figure S6) confirms that the global helical bundle fold is preserved throughout the simulation. The structural deviations of the clusters from 4RYI (Figure 4) are not uniformly spread across the whole protein but localized in the loop Lp_1,2_, particularly near the highly flexible residues V23-R29 identified in the RMSF analysis, and the inter-helical loop between TM3 and TM4, while the TM helical core remains well preserved (Table S7, Figure S6). These are precisely the regions that contribute most to PC1 motion (Video 2). The TM helix cores remain well-superposed to 4RYI across all clusters, indicating that helical geometry is conserved even in the absence of the ligand. C4 shows the best overall agreement with 4RYI (Table S7) and therefore represents the closest conformation to the crystal structure geometry. In contrast, C5 is the structure that diverges most from the crystal structure. We have evaluated the volume of each cluster and of the reference X-ray structure using the KVFinder plugin in ChimeraX (Guerra et al. 2021; Meng et al. 2023). The estimated cavity volume ranges from 318 Å^3^ (C2) to 673 Å^3^ (C4) for clusters, and 660 Å^3^ (X-ray). This volume variability may originate in the loop flexibility, since secondary structure has been shown to be well conserved.

**Figure 4:**
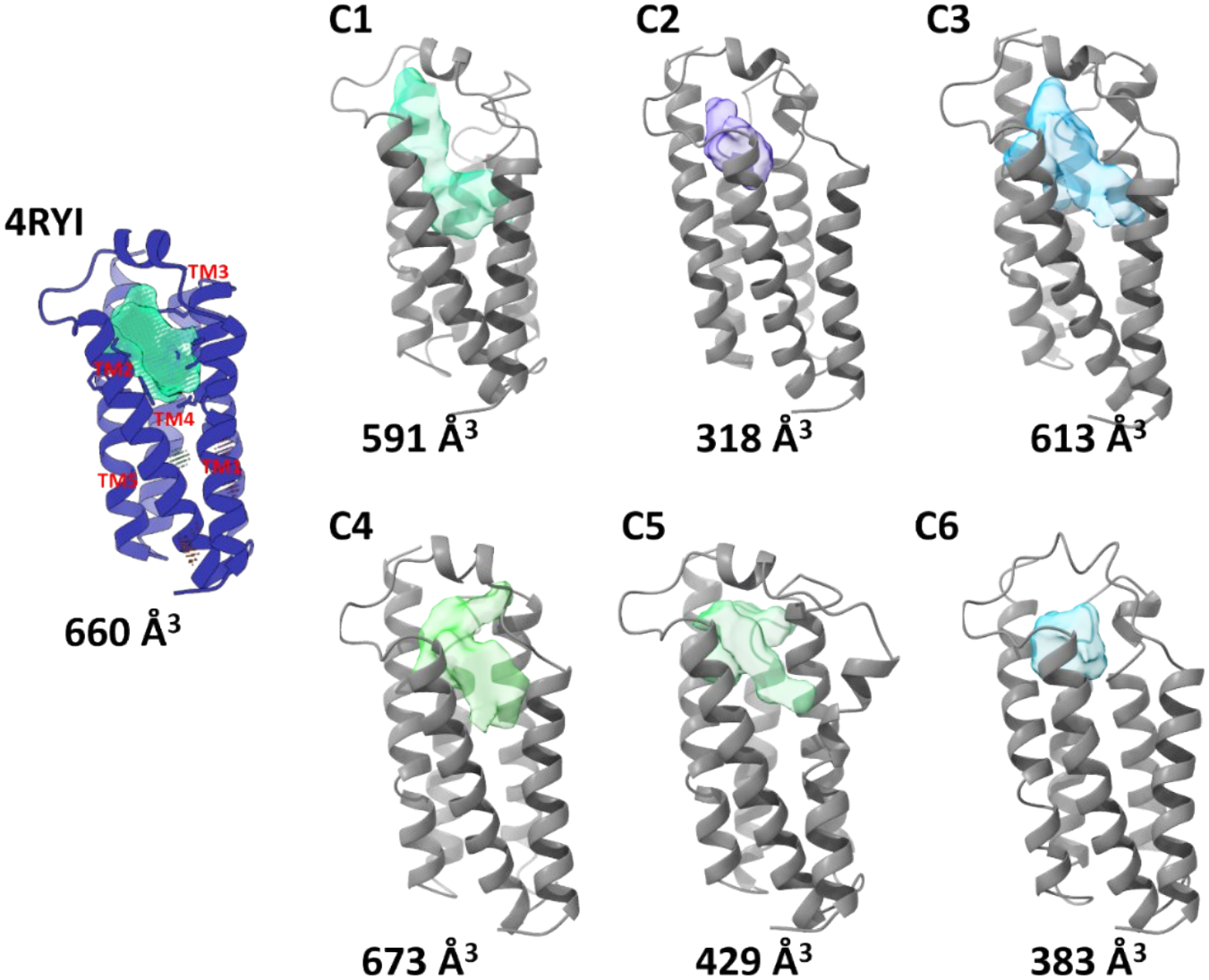
Structural representations of the cavity volume for the X-ray BcTSPO structure (4RYI) and the C1-C6 clusters identified from the 3 µs trajectory (3 replicates) of the BcTSPO apo form. The protein structure is shown as a cartoon. The binding cavity was calculated with the KVFinder plugin integrated in ChimeraX software (Guerra et al. 2020; Guerra et al. 2021).

### 3.3 Analysis of protein-ligand docked complexes

#### Docking and interaction analysis on the X-ray structure (4RYI)

Since receptor flexible docking is in general limited to few binding-site residues, we instead performed rigid-receptor docking into previously identified clusters for account for protein flexibility. Docking into the original X-ray structure served as a reference. Prior to docking the ligands into the C1-C6 conformations, the protocol was validated by re-docking the co-crystallized ligand PK 11195 into the *Bc*TSPO crystal structure (4RYI). The docking protocol accurately reproduced the experimental crystallographic pose (RMSD of 0.7 ± 0.0 Å) with a predicted binding free energy E_int_ = -10.1 ± 0.1 kcal/mol, closely matching the single-point energy scored on the native crystal complex (EPDB = -10.4 kcal/mol). Identical validation performed across bacterial (*Rs*TSPO) and mammalian (mTSPO) complexes further confirmed the reliability of the grid setup and scoring parameters (Figure S7, Table S8). In addition to PK 11195 (the isoquinoline carboxamide ligand originally co-crystallized with *Bc*TSPO), we evaluated the binding of other synthetic ligands (diazepam and the benzodiazepine analogue Ro5-4864) and porphyrins (PPIX and heme) to both the *Bc*TSPO crystal structure and six representative conformational clusters. The resulting interaction energies (E_int_) are summarized in Table 1. Similarly to the binding efficiency index (BEI) used in drug discovery (Abad-Zapatero and Metz 2005), we have also calculated the interaction energy normalized by the ligand molecular weight E_int, norm_ as previously proposed by Pan *et al*. (Pan et al. 2003).

**Table 1:** Docking interaction energies (E_int_, kcal/mol) and the corresponding interaction energies normalized by the ligand molecular weight interaction energy (E_int, norm_) for diazepam (Zinc database), Ro5-4864 (Zinc database), PK 11195 (4RYI), PPIX (4UC1) and HEME (8E7W) docked into *Bc*TSPO (X-ray structure) and six *Bc*TSPO clusters (C1-C6). Values represent the mean ± standard deviation of three independent docking runs in AutoDock 4.2.6. Due to a small cavity volume, docking of large porphyrin ligands (PPIX and HEME) has not been successful for C2 and C6 conformations, respectively.

|  | **Diazepam** |  | **Ro5-4864** |  | **PK 11195** |  | **PPIX** |  | **HEME** |  |
|  | **E<sub>int</sub> <sup>a</sup>** | E<sub>**int, norm**</sub> <sup>**b**</sup> | **E<sub>int</sub>** | E<sub>**int, norm**</sub> | **E<sub>int</sub>** | E<sub>**int, norm**</sub> | **E<sub>int</sub>** | E<sub>**int, norm**</sub> | **E<sub>int</sub>** | E<sub>**int, norm**</sub> |
|---|---|---|---|---|---|---|---|---|---|---|
| **4RYI** | -8.2 ± 0.0 | -28.8 | -8.1 ± 0.0 | -28.5 | -10.1 ± 0.1 | -28.6 | -10.8 ± 0.2 | -19.2 | -11.3 ± 0.1 | -18.4 |
| **C1** | -6.3 ± 0.0 | -22.1 | -6.6 ± 0.0 | -20.7 | -5.8 ± 0.0 | -16.4 | -4.1 ± 0.1 | -7.3 | -2.3 ± 0.2 | -3.7 |
| **C2** | -5.9 ± 0.1 | -20.7 | -6.4 ± 0.0 | -20.1 | -5.3 ± 0.3 | -15.0 | - | - | - | - |
| **C3** | -8.3 ± 0.0 | -29.1 | -8.4 ± 0.0 | -26.3 | -8.9 ± 0.0 | -25.2 | -8.6 ± 0.4 | -15.3 | -10.4 ± 0.2 | -16.9 |
| **C4** | -7.6 ± 0.0 | -26.7 | -8.4 ± 0.0 | -26.3 | -9.0 ± 0.1 | -25.5 | -5.0 ± 0.6 | -8.9 | -5.9 ± 0.2 | -9.6 |
| **C5** | -7.1 ± 0.0 | -24.9 | -7.5 ± 0.0 | -23.5 | -7.3 ± 0.0 | -20.7 | -8.4 ± 0.1 | -14.9 | -7.7 ± 0.4 | -12.5 |
| **C6** | -7.2 ± 0.0 | -25.3 | -6.4 ± 0.0 | -20.1 | -8.3 ± 0.6 | -24.5 | - | - | - | - |

**<sup>a</sup> E<sub>int</sub> (kcal/mol) <sup>b</sup> E<sub>int, norm</sub> (kcal/mol/kDa)**

Docking of different ligands into *Bc*TSPO X-ray structure predicts the lowest energies with the porphyrin ligands PPIX and HEME (E_int_ of -10.8 and -11.3 kcal/mol, respectively). Among the synthetic ligands, PK 11195 (E_int_ of -10.1 kcal/mol) exhibits an interaction energy in the same range as the porphyrin ligands whereas less favorable energies (weaker predicted binding) were obtained for diazepam and Ro5-4864 (E_int_ of -8.2 and -8.1 kcal/mol, respectively). To account for differences in ligand size, normalizing E_int_ by molecular weight (E_int, norm_) yields comparable values within each ligand family, with synthetic ligands being more favorable than porphyrins.

Figure 5 shows the orientation of the docked PK 11195 pose in the binding pocket and the key residues stabilizing the complex, obtained with LigPlot+ using geometric criteria (Laskowski and Swindells 2011). Like in the experimental structure, the oxygen atom of this ligand forms hydrogen bonds (Figure 5A) with the indole side chain of W51 (3.1 Å) and W138 (2.8 Å) residues. The ligand is further stabilized by hydrophobic contacts with W51, F90 aromatic residues. To complement this analysis, the IGM method (Lefebvre et al. 2017) was used to characterize the non-covalent contacts at the binding interface. The 3D representation of the docked complex in Figure 5B highlights the *Bc*TSPO’s residues within 4 Å around the ligand and the regions of non-covalent interaction via IGM δg isosurfaces (isovalue 0.013 a.u., colored according to the signed density from blue = attractive interactions to red = non-bonding). The strength of the contact can be further quantified by calculating the integral of the local descriptor δg (Δg) and the contributions Δg_i_ of the *Bc*TSPO amino acids. This analysis (Figure 5C) identifies the main residues engaged in key non-covalent contacts across the binding pocket without relying on arbitrary geometric cutoffs. We observe major contributions (Δg > 2) from aromatic residues W51 (TM2) and F90 (TM3). Above a 0.5 Δg threshold, we find other hydrophobic residues (I47, N87, V110, W138, A142 and L145) and, in addition, polar amino acids (S22, S91, C107, S146). A comparative analysis of all five ligands (Figure 5, 6 and S9) demonstrates that they occupy a conserved binding site located within the 5-helix bundle of *Bc*TSPO. This binding pocket is defined by a common set of residues that consistently contribute to ligand stabilization, including S22 (TM1), W51 (TM2), F90 (TM3), and W138, A142 (TM5). While diazepam and PK 11195 are additionally stabilized by S22 (TM1), Ro5-4864 preserves an interaction with only two polar residues (N87 and C107) and is the unique ligand interacting with P42. Conversely, the large PPIX and HEME ligands, extend deeper into the cavity. They form additional stabilizing contacts, particularly through extensive π-π stacking with the aromatic W51, F55 and F90 side-chains, which may contribute to their strong binding energies and high IGM contact density. These findings suggest that while *Bc*TSPO possesses a conserved binding region, the size, flexibility (via torsion rotations) and chemical nature of a ligand influence the specific sub regions and residues engaged in the stabilization of the protein-ligand complex.

**Figure 5:**
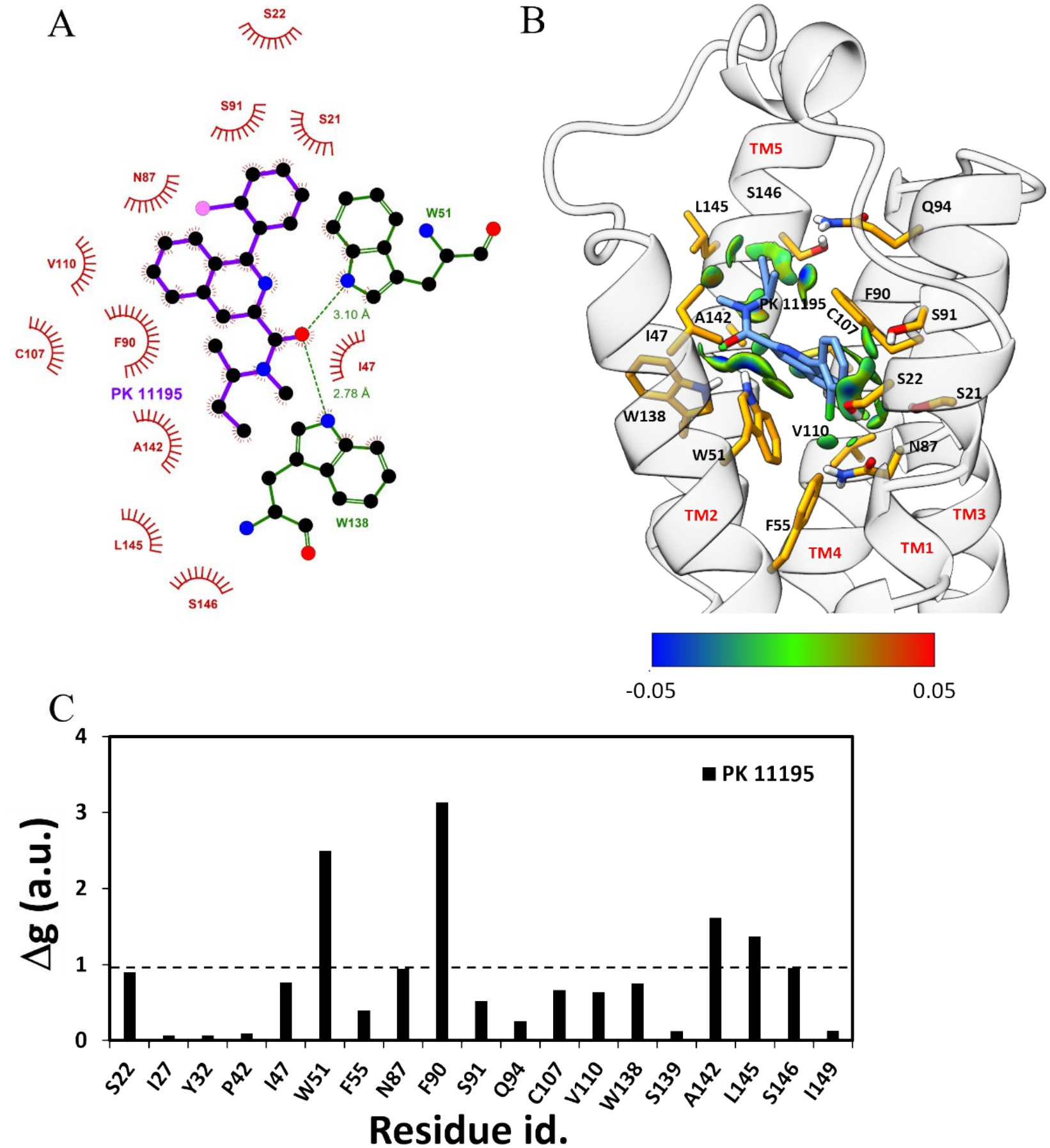
A) 2D interaction diagram of the PK 11195-BcTSPO complex (4RYI), obtained with LigPlot+, showing the amino acids of the binding cavity. B) 3D view of the binding cavity highlighting BcTSPO’s residues (S21, S22 (TM1); I47, W51, F55 (TM2); N87, F90, S91, Q94, F95 (TM3); C107, V110 (TM4); W138, A142, L145, S146, I149 (TM5)) within 4 Å of the ligand (sticks in gold) and PK 11195 shown in blue. IGM δg isosurfaces (isovalue 0.013 a.u., colored according to the signed density from blue = attractive interactions to red = non-bonding) reveal regions of strong contacts with the ligand. The image was obtained with ChimeraX 1.9. C) Per-residue IGM contact scores Δg_i_ of interacting BcTSPO residues, obtained by summing the atomic δg contributions within each residue.

**Figure 6:**
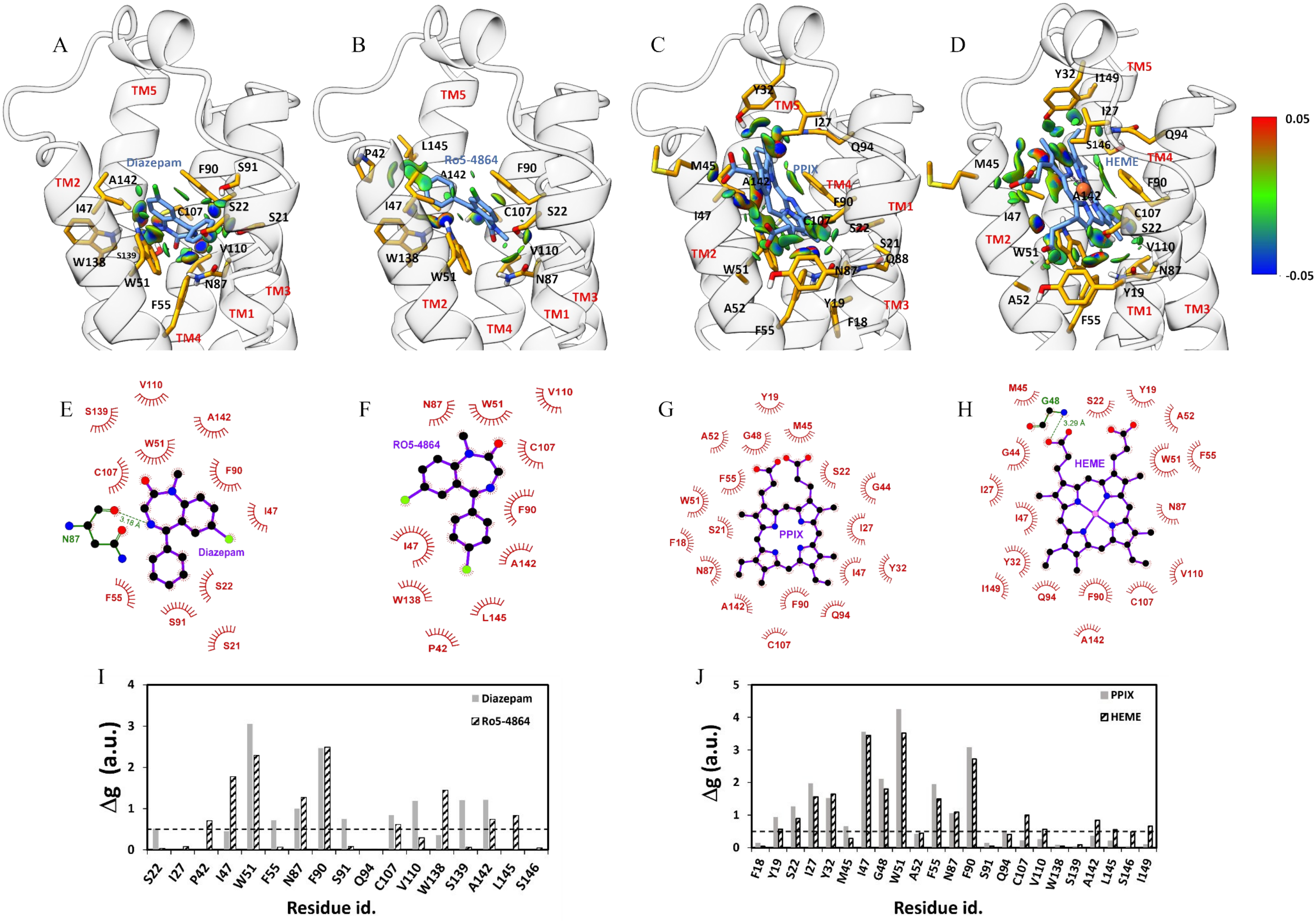
A-D) 3D views of the binding cavities and their corresponding IGM δg isosurfaces for BcTSPO (4RYI) with diazepam, Ro5-4864, PPIX and HEME (isovalue 0.013, colored according to the signed density from blue = attractive interactions to red = non-bonding). BcTSPO’s residues within 4 Å of the ligand (sticks in gold) are highlighted, and the ligand shown in blue. The images were obtained with ChimeraX 1.9. (E-H) 2D interaction diagrams of BcTSPO complex obtained with LigPlot+ showing the amino acids of the binding cavity. The 2D LigPlot+ diagrams show the hydrogen bonds (green dashed lines) between the ligand and protein atoms, and the hydrophobic contacts (represented as red spoke arcs) with surrounding residues. I, J) Per-residue IGM contact scores Δg_i_ of interacting BcTSPO residues, obtained by summing the atomic δg contributions within each residue for diazepam, Ro5-4864 (I) and PPIX, HEME (J), respectively.

#### Extension to the representative MD clusters (C1-C6)

To assess the impact of the *Bc*TSPO conformational diversity on ligand binding, the same five ligands were evaluated against the MD-derived conformational ensemble (C1-C6 clusters), via rigid docking (Table 1). Ligand docking into these clusters yields binding energies less favorable than docking with the X-ray structure (Table 1, Table S9). Due to restricted cavities of C2 and C6 clusters, no viable docking pose could be obtained for porphyrin ligands. To attempt to rationalize these conformation-dependent binding energies at the residue level, we extended the IGM analysis to the six representative C1-C6 clusters (Figure S9). The resulting 3D δg isosurfaces and per-residue Δg_i_ profiles provide a detailed interaction footprint, showing how conformational shifts across the clusters directly reorient non-covalent contact networks along the transmembrane helices.

The docked complexes obtained with porphyrin ligands, PPIX and HEME, illustrate the structural plasticity of the clusters. C1 and C3 allow the ligands’ carboxyl groups to reorient compared to C4 and C5. Among all clusters, C1 is the only one without contact with TM3 (Figure S9D–E). In C4-C5, the binding pocket of HEME orients further towards the loop Lp_1,2_ and deepens within the space between the helices, allowing these large ligands to make more extensive contacts with amino acids within the loop but also TM3. The IGM data quantify this shift: while core interactions with residues like W51 are maintained, significant new contributions arise from loop residues such as Y92, S96, and Q97 in these specific conformations.

Unlike the porphyrins, the small synthetic ligands adapt differently to pocket remodeling. Due to their distinct chemical scaffolds, each molecule interacts with specific sub-regions of the cavity as the protein undergoes conformational transitions (Figure S9A–C). A common observation, for the synthetic ligands in clusters C3-C6, is the recruitment of a flexible region near the loop connecting TM3 and TM4 (residues ∼86-99). We also note the appearance of a novel interaction contact on TM5 with W147 exploited by diazepam (C3, C4, C6), Ro5-4864 (C4, C6) and PK 11195 (C3, C6). The IGM analysis of the 300 ns trajectory demonstrates that the protein’s dynamics do not simply alter the initial docking binding site but actively create new, transient interaction contacts. The ability of each synthetic ligand to uniquely recognize and exploit these different conformational states provides a clear molecular basis for their distinct binding profiles.

### 3.4 Ligand binding stability with *Bc*TSPO in MD simulations

To evaluate the stability of the docked ligand binding poses within the *Bc*TSPO states (X-ray structure and clusters C1-C6), 300 ns MD simulations were conducted within a DOPC bilayer for each complex. During the MD simulation, all ligands were treated as fully flexible, allowing for a dynamic exploration of internal torsions and side chain orientation. The resulting trajectories were analyzed based on their RMSD, binding energy calculated using the MM/PBSA method, and protein-ligand contacts profiling with IGM. RMSDs were calculated for the protein backbone and for the ligand pose. Hence, the protein RMSD measures how far protein structure drifted from its initial run conformation whereas the ligand RMSD provides the displacement of the ligand within the binding pocket rather than internal flexibility.

Both RMSDs were computed against the starting structure of their own run. The mean protein backbone RMSD for all complexes ranges from 1.44 to 2.12 Å (Figure 7 and Figure S10A) and suggests that none of the protein conformations relaxes away over the production run. Instead, ligand pose means span 0.88 to 7.52 Å, a factor of 8.5 (Figure 7 and Figure S10B). The variation across all the complexes comes almost entirely from the ligand. Run of the docked PK 11195-*Bc*TSPO X-ray complex is the only one with a two-peaked distribution for both protein backbone and ligand pose RMSDs. This observation indicates that they span two different poses. Analysis of this complex over three (500, 1500, and 2500) frames (Figure S10C), covering the two poses, reveals that the ligand remains in the cavity while adapting its position as the protein’s conformation changes. Investigation of PK 11195-C3 complex with single RMSD distribution brings to the same conclusion. To compare the behavior of ligands of different sizes, a similar visualization was done for PPIX-X-ray and PPIX-C3 complexes (single distribution). The propionate groups of PPIX orient towards the space within Lp_1,2_ and TM2 in PPIX-X-ray complex whereas they point towards the space between TM1 and TM2 in PPIX-C3 complex (Figure S10D). This behavior may be attributed to its numerous rotatable bonds, which allow PPIX to dynamically reorient and explore a wide conformational space within the binding site during the simulation.

**Figure 7:**
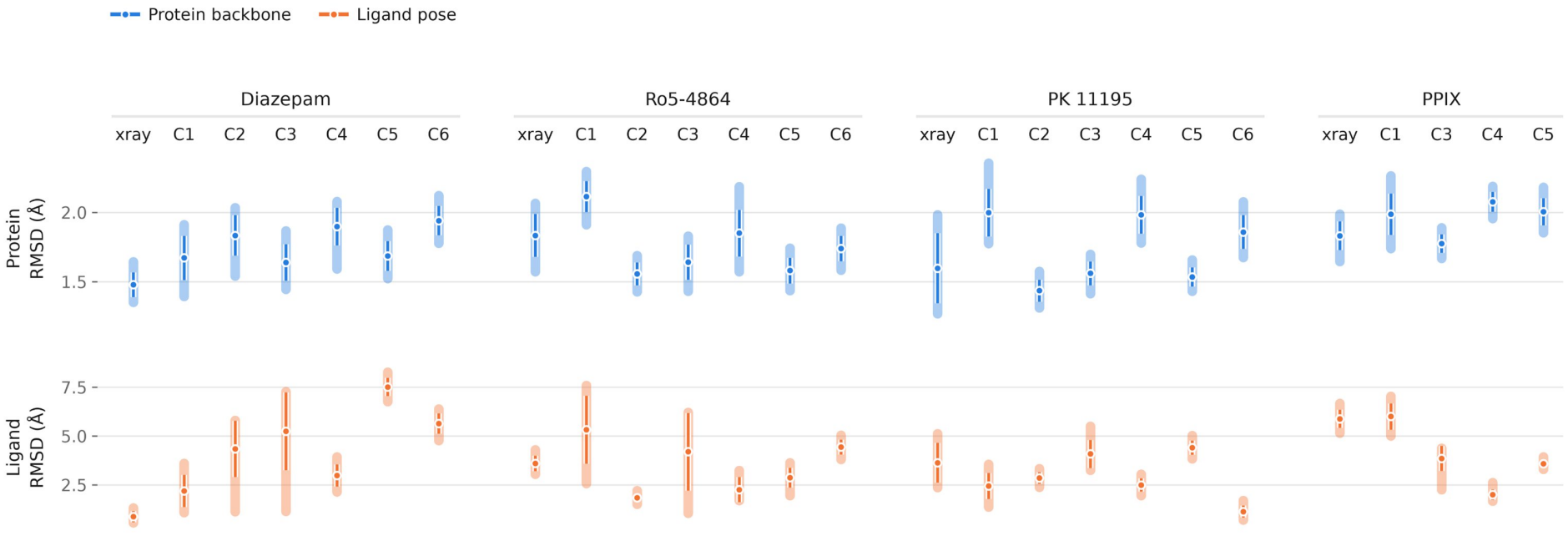
Protein backbone and ligand pose RMSDs, over frames 500 to 3000 of 300 ns (initial 50 ns discarded for equilibration). The protein was aligned based on its backbone atoms and the ligand on protein backbone so that the ligand RMSD represents the displacement of the ligand pose. The dot is the mean and the bar ± SD, and the pale band the 5^th^-95^th^ percentile.

MM/PBSA calculations were conducted across four ligands and the total energy ΔTOTAL for each protein-ligand complex (Figure 8) calculated over frames 500-3000, with the standard deviation measured across these frames. The time-evolution of these energies (Figure S11) demonstrates that several clusters are characterized by a stable convergence when the first 50 ns is discarded, in agreement with the previous RMSD analysis of 300 ns runs. The energy of each protein conformation (Figure S13) changes, depending on the ligand, the effective total enthalpy between best and worst value by ∼5 (Ro5-4864: C2 versus X-ray) to 31 kcal/mol (PPIX: C3 versus C1), far more than the uncertainty. This large deviation comes from C1, an outlier with the most unfavorable energy already for the initial docked complex. C2 and C6 are absent for PPIX as their cavities, 318 and 383 Å^3^, are too small to accommodate the ligand. Except PPIX, the spreads are near uniform within a ligand and scale with its size. Considering all the conformations, PPIX exhibits by far the most favorable energy at -53.5 kcal/mol against -28.2 kcal/mol for PK 11195. Each ligand prefers a different protein conformation: diazepam the X-ray one, Ro5-4864 C2, PK 11195 C6 or C3, PPIX C3. Cavity volume decides whether a ligand can be docked but doesn’t predict how favorably it binds. IGM analysis is complementary to the previous RMSD and MM/PBSA screen of the different protein-ligand runs. Indeed, it identifies non-covalent contacts based on the per-residue IGM contact scores Δg_i_ (Figure S12). The structural inspection of these data reveals, for the C4-diazepam complex for example, that C4 displaces diazepam towards the flexible loop Lp_1,2_ regions.

**Figure 8:**
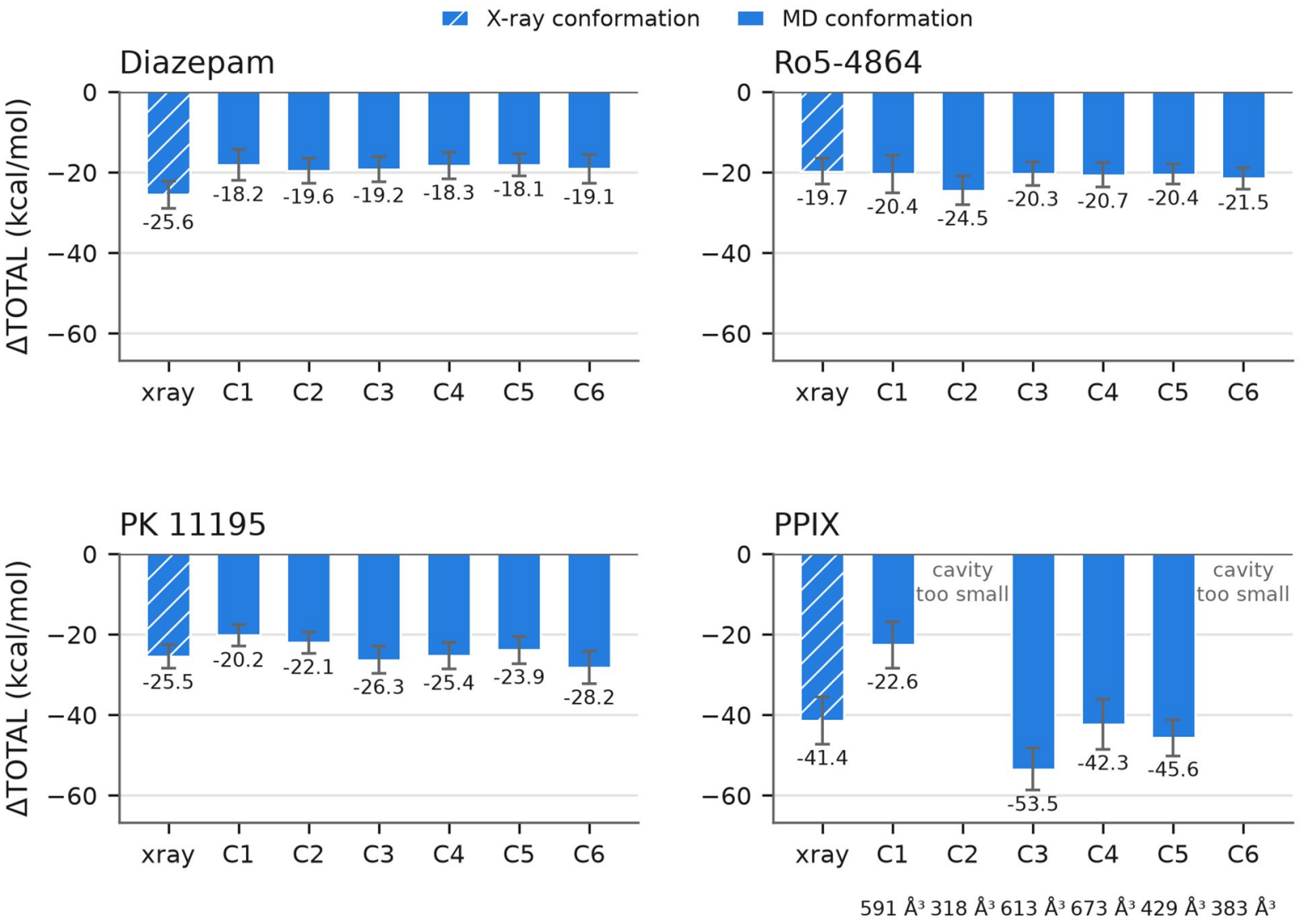
The total energy ΔTOTAL (kcal/mol) for four ligands over frames 500-3000 frames of 300 ns runs with MM/PBSA. Since entropy was neglected, these values are effective enthalpies. Binding cavity volume in Å^3^ is indicated under each complex for PPIX. Error bars correspond to standard deviations.

## 4 Discussion

While several atomic TSPO 3D structures are available, the utility of some of them for molecular modeling was debated (Xia et al. 2019; Dixon et al. 2021; Rao et al. 2024) due to species-dependent sequence differences (Figure S14) and experimental conditions under which they were obtained, particularly the DPC detergent used for the mTSPO NMR structure determination (Guo et al. 2015; Chipot et al. 2018; Guo 2020). The availability of these structural data represents however a rich source of information on the topology conservation between species, although different TM1, TM2 orientations between mTSPO and *Bc*TSPO as well as conformational variability between the bacterial *Rs*TSPO and *Bc*TSPO homologs were observed (Jaremko et al. 2015; Lacapère et al. 2020). It is likely that the dynamic features of the structures from different TSPO are specific to each species and depend on the environment surrounding the protein. Indeed, recent MD simulations have shown that the NMR mTSPO structure in DOPC bilayers is flexible even in the presence of the ligand and an unbinding event is partially sampled on the trajectory of the complex formed by the ligand with the homology model obtained from the bacterial X-ray structures (Rao et al. 2024). This context raises fundamental questions that our study aims to address for *Bc*TSPO, for which apo and holo forms exist: i) how does the protein intrinsic flexibility modulate its binding cavity and influence ligand recognition in a lipid environment? ii) which specific residues and inherent atomic interactions drive the binding of key porphyrin and pharmaceutical ligands? To answer these questions, the present computational approach probes in detail the apo *Bc*TSPO dynamics in DOPC bilayers and further explores the interaction of the identified conformations with a set of structurally diverse ligands (Chart 1). The choice of *Bc*TSPO X-ray structure (4RYI) as a model is motivated by its structural conservation across species (Yeliseev et al. 1997; Fan et al. 2012; Qiu et al. 2025) and its capacity to bind a diverse range of ligands (going from the high affinity drug PK 11195, to PPIX and δ-aminolevulinic acid) (Issop et al. 2024).

### 4.1 Conformational plasticity of *Bc*TSPO cavity and ligand recognition

Interestingly, the apo MD simulations identified structural conformations different from the ones obtained experimentally for *Bc*TSPO alone and in complex with PK 11195 (Guo et al. 2015). The PCA and RMSF analyses indicate that this flexibility is not uniform across the structure but concentrates in specific regions, particularly the loops connecting TM1-TM2 (or Lp_1,2_), structurally conserved in bacterial *Rs*TSPO and *Bc*TSPO structures (Li et al. 2016), and Lp_3,4_ (connecting TM3-TM4). The Lp_1,2_-Lp_3,4_ interaction with ligand has been shown to play a role in PPIX degradation mediated by TSPO (Yeh et al. 2023). Herein, the motion of the loop Lp_1,2_ translates into a dynamic “breathing” of the binding cavity (Video2.mp4) and is consistent with studies on mTSPO that also highlighted substantial flexibility and large-scale motions that modulate cavity size for the homology model determined from the bacterial structures (Rao et al. 2024). The six representative conformational states of *Bc*TSPO in DOPC identified by clustering were docked against different ligands to study the impact of conformational dynamics on ligand recognition.

Across all investigated complexes, a consistent set of residues including hydrophobic and key evolutionarily conserved aromatic residues of the 5 TMs were identified as major contributors to protein binding: S22 (TM1); I47, W51 (TM2); N87, F90 (TM3); C107 and V110 (TM4); A142 and L145 (TM5) (Figure 5-6, S9). Five of these nine residues are strictly conserved across *Bc*, *Rs*, *Ct*, mouse and human TSPO (Figure S14), corroborating experimental protein-ligand contacts for complexes involving *Rs*TSPO and its mutants (Li et al. 2015b; Liu et al. 2023). In open conformations, such as C3 and C4 (Figure 4), cavity expansion allows the recruitment of transient interactions with TM3 and the Lp_3,4_ loop, including Y92, S96, and Q97 (Figure S9), establishing contact networks that cannot form within the X-ray structure. In the docked complexes formed with the *Bc*TSPO X-ray and cluster structures, all three synthetic ligands occupy the same conserved binding cavity but with different interaction energies and orientations (Figure S9). The porphyrins, HEME and PPIX, followed by the PK 11195, were identified by docking as the ligands with the lowest interaction energies (strongest protein-ligand complex). The comparison of the interaction energy with its molecular-weight-normalized counterpart (E_int_/MW) clearly distinguishes between the synthetic and porphyrin ligands (E_int_synthetic < E_int_ porphyrin ligands).

A close inspection of the X-ray structure of *Bc*TSPO in complex with hematin (8VGU; Figure 9) shows that the position of the ligand fits particularly well the docked HEME obtained in this work. The central iron Fe²⁺ core imposes a rigid, planar geometry on HEME (Figure 6D), enabling stable π–π stacking with aromatic anchors such as W51, F55, and F90. In contrast, the absence of this coordinating metal core renders PPIX conformationally more flexible (Figure 6C). In our MD simulations, this flexibility allows PPIX to adjust its propionate and vinyl substituents dynamically to optimize contacts across cavity geometries. It might be part of the illumination producing ROS that modifies the vinyl groups (Duport et al. 2024; Issop et al. 2024). It is worth noting that while the docking of HEME reliably reproduces the experimental 8VGU pose, explicit MD simulations were not pursued for HEME to avoid the known force-field limitations in describing non-bonded iron coordination without quantum mechanical parameters.

**Figure 9:**
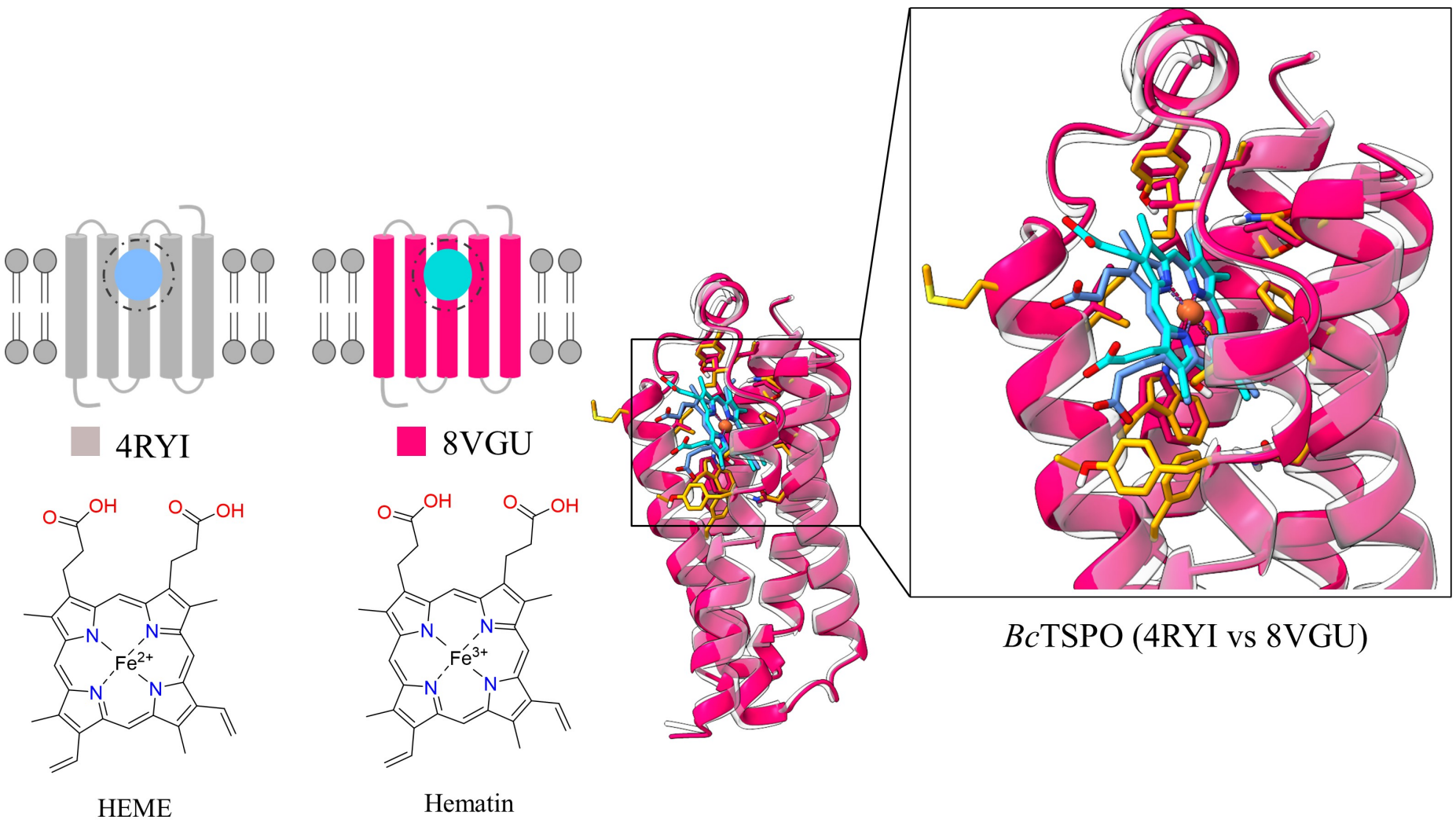
Validation of the HEME docking pose against the experimental BcTSPO-hematin structure. The alignment of the two structures shows the predicted HEME-docked 4RYI complex (HEME in blue and protein in gray) superimposed with the recently published experimental structure of BcTSPO-hematin complex (hematin in cyan and protein in hot pink).

### 4.2 Binding and conformational stability

The MM/PBSA analysis of the 300 ns trajectories (Figures 8, S12) shows that some conformations sampled during the apo simulation led to more stable complexes than those formed with the static X-ray. As presented previously, PK 11195 and, to a lesser extent Ro5-4864, consistently achieve stronger binding energy compared to Diazepam in clusters C2 and C6 and not with the X-ray structure. This effect was even more pronounced for the PPIX ligand, which exhibited its strongest interaction with the C3 cluster compared to the X-ray pose, which also corresponds to one of its most stable RMSD profiles over 300 ns simulation (Figure 7). These observations provide some answers to our first question: the protein’s flexibility actively creates an ensemble of states, allowing ligands to select and bind to the most energetically favorable conformation, a mechanism observed also for *Rs*TSPO (Dixon et al. 2021). This dynamic interplay, where the protein’s flexibility modulates ligand affinity, can play a fundamental role in its function as it has been observed in other complex systems like the GPCRs (Tarcsay et al. 2013).

In comparing the synthetic ligands, it is noteworthy that while PK 11195 and Ro5-4864 are selective for the peripheral binding receptor (TSPO), Diazepam is a classical central benzodiazepine receptor ligand with very weak affinity for TSPO (K_i_ > 1 µM). Among the five docked ligands, we count two pairs that are structurally very close: Ro5-4864 and Diazepam differ by a chlorine whereas PPIX and HEME by an iron atom. Interestingly, indicative binding values of the synthetic ligands have been obtained in vitro and in vivo for different organs in rat (Le Fur et al. 1983). Despite magnitude differences across organs, PK 11195 affinity is in the nM range with the following trend compared to the other ligands: PK 11195 > Ro5-4864 > Diazepam.

This ranking is consistent with competition experiments showing that inhibition of [^3^H]PK 11195 binding in rat kidney mitochondria membranes by porphyrins is in the tens of nM range with a stronger potency compared to hemin(Verma et al. 1987). Furthermore, recent studies focusing specifically on *B. cereus*, have shown the pivotal role of TSPO in porphyrin metabolism and cellular transport pathways (Duport et al. 2024; Issop et al. 2024). It was notably demonstrated that the bacterial TSPOs can modify PPIX upon UV irradiation and that some TSPO ligands can inhibit the photochemical reaction: Diazepam shows much less inhibition efficiency than PK 11195 and HEME, the latter with a complete inhibition (Ginter et al. 2013; Issop et al. 2024; Qiu et al. 2025). Previous binding results with recombinant human and bovine TSPO expressed in yeast have suggested overlapping but not identical binding sites for PK 11195 and Ro5-4864 (Farges et al. 1993; Farges et al. 1994). Among the 4 residues (E29, R32, K39, V154) identified by mutagenesis to be essential for Ro5-4864 binding to human TSPO (Farges et al. 1994), only K39 is conserved across species (Figure S14) but we did not identify this residue among the *Bc*TSPO binding-site residues.

In summary, our protein-ligand simulations with the *Bc*TSPO X-ray structure showed that the evolutionarily conserved W51 consistently maintained a strong contribution to ligand binding, acting as a primary anchor. It is precisely the flexibility of these fluctuating regions (e.g., Y19-R29, F101; Figures 1 and S2) identified by RMSF analysis that allows the binding pocket to adapt and form the transient, high-affinity interactions we observed. This dynamic network of contacts is likely a defining feature of TSPO pharmacology (Dixon et al. 2021).

## 5 Conclusion and perspectives

In conclusion, we performed an extensive computational study, integrating apo *Bc*TSPO MD simulations, conformational clustering, docking, and detailed ligand-protein interaction energy analyses (MM/PBSA, IGM), to provide a deep exploration of *Bc*TSPO’s conformational landscape and describe its interaction with key pharmacological and porphyrin ligands. The results obtained in this work clearly show that *Bc*TSPO’s conformational plasticity modifies the geometry of the binding pocket and thus influences the interactions with the different ligands. We have shown that the X-ray *Bc*TSPO conformation does not always represent the optimal ligand binding conformation. Indeed, specific dynamic conformations offer significantly enhanced binding energies for PK 11195, Ro5-4864 and PPIX ligands. The detailed characterization of these dynamic protein-ligand interactions, including the identification of evolutionary conserved aromatic amino acids like W51 and F90, offers valuable mechanistic insights to better understand TSPO’s ability to bind a wide range of chemical scaffolds.

To build on these findings, future research should focus on longer timescale simulations to probe kinetic parameters like ligand residence time, to study the *Bc*TSPO-ligand complex during binding/unbinding processes (Bruno et al. 2019). Another particularly challenging and relevant aspect to explore *in silico* is the interaction of *Bc*TSPO with its protein partners (Duport et al. 2024). Since *Bc*TSPO’s interaction properties depend highly on its conformation, it is therefore expected that *Bc*TSPO-protein contacts will modify its conformational space and therefore its ligand binding cavity.

## Acknowledgments

The present work was performed on computing resources of ROMEO (Université de Reims Champagne-Ardenne (URCA), France) and CRIANN (Normandy, France). The authors acknowledge stimulating discussions during the monthly meetings of the French TSPO group.

## Funding Sources

This work was supported by URCA (MT, EH), CNRS (LD, JJL, FB), Sorbonne Université (JJL), Université Paris Cité (JD, CE), Avignon Université (CD) and Université de Strasbourg (FB). LD and MT acknowledge URCA for the funding of the PhD project INTERDY (2022-2025).

## Declaration of competing interest

The authors have nothing to disclose.

## Declaration of generative AI and AI-assisted tools

During the preparation of this work, W.T. and L.D. used Gemini, Claude and Chat to write python codes for the analysis of part of the data, and to improve the language and readability of the manuscript. After using them, the authors reviewed and edited the content and take full responsibility for the content of the publication.

## Acronyms

ALA: δ-aminolevulinic acid
*At*TSPO: *Arabidopsis thaliana* TSPO
*Bc*TSPO: *Bacillus cereus* TSPO
CONAN: COntact ANalysis
DCCM: dynamic cross-correlation matrix
DPC: Dodecylphosphocholine
DOPC: 1,2-Dioleoyl-sn-glycero-3-phosphocholine
EPDB: Estimated Potential of Binding
FEL: Free Energy Landscape
ff19SB: Amber Force Field 19SB
GROMACS: Groningen Machine for Chemical Simulations
IGM: Independent Gradient Model
LINCS: LINear Constraint Solver
Lp_1,2_: Loop between TM1 and TM2
MD: Molecular Dynamics
MM/PBSA: Molecular Mechanics/Poisson-Boltzmann Surface Area
NCIs: Non-covalent interactions
OMM: Outer Mitochondrial Membrane
PCA: Principal Component Analysis
PDB: Protein Data Bank
PME: Particle Mesh Ewald
PPIX: Protoporphyrin IX
Rg: Radius of gyration
*Rs*TSPO: *Rhodobacter sphaeroides* TSPO
RMSD: Root Mean Square Deviation
RMSF: Root Mean Square Fluctuation
TSPO: Translocator Protein
TM: Transmembrane

## Notes

### Competing Interest Statement

The authors have declared no competing interest.

## References

Abad-Zapatero C, Metz JT (2005) Ligand efficiency indices as guideposts for drug discovery. Drug Discov Today 10:464–469. 10.1016/S1359-6446(05)03386-6

Abraham MJ, Murtola T, Schulz R, Páll S, Smith JC, Hess B, Lindahl E (2015) GROMACS: High performance molecular simulations through multi-level parallelism from laptops to supercomputers. SoftwareX 1-2:19–25. 10.1016/j.softx.2015.06.001

Amadei A, Linssen ABM, Berendsen HJC (1993) Essential dynamics of proteins. Proteins Struct Funct Bioinforma 17:412–425. 10.1002/prot.340170408

Braestrup C, Albrechtsen R, Squires RF (1977) High densities of benzodiazepine receptors in human cortical areas. Nature 269:702–704. 10.1038/269702a0

Bruno A, Barresi E, Simola N, Da Pozzo E, Costa B, Novellino E, Da Settimo F, Martini C, Taliani S, Cosconati S (2019) Unbinding of translocator protein 18 kDa (TSPO) ligands: From in vitro residence time to in vivo efficacy via in silico simulations. ACS Chem Neurosci 10:3805–3814. 10.1021/acschemneuro.9b00300

Calsolaro V, Edison P (2016) Neuroinflammation in Alzheimer’s disease: Current evidence and future directions. Alzheimers Dement 12:719–732. 10.1016/j.jalz.2016.02.010

Chipot C, Dehez F, Schnell JR, Zitzmann N, Pebay-Peyroula E, Catoire LJ, Miroux B, Kunji ERS, Veglia G, Cross TA, Schanda P (2018) Perturbations of native membrane protein structure in alkyl phosphocholine detergents: A critical assessment of NMR and biophysical studies. Chem Rev 118:3559–3607. 10.1021/acs.chemrev.7b00570

Combet S, Bonneté F, Finet S, Pozza A, Saade C, Martel A, Koutsioubas A, Lacapère J-J (2023) Effect of amphiphilic environment on the solution structure of mouse TSPO translocator protein. Biochimie 205:61–72. 10.1016/j.biochi.2022.11.014

Darden T, York D, Pedersen L (1993) Particle mesh Ewald: An N⋅log(N) method for Ewald sums in large systems. J Chem Phys 98:10089–10092. 10.1063/1.464397

Dickson CJ, Walker RC, Gould IR (2022) Lipid21: Complex lipid membrane simulations with AMBER. J Chem Theory Comput 18:1726–1736. 10.1021/acs.jctc.1c01217

Dixon T, Uyar A, Ferguson-Miller S, Dickson A (2021) Membrane-mediated ligand unbinding of the PK-11195 ligand from TSPO. Biophys J 120:158–167. 10.1016/j.bpj.2020.11.015

Duma L, Senicourt L, Rigaud B, Papadopoulos V, Lacapère J-J (2023) Solid-state NMR study of structural heterogeneity of the apo WT mouse TSPO reconstituted in liposomes. Biochimie 205:73–85. 10.1016/j.biochi.2022.08.013

Duport C, Armengaud J (2025) Exoproteomic evidence for BcTSPO-mediated regulation of virulence factors in *Bacillus cereus*. Proteomics 25:e202400293. 10.1002/pmic.202400293

Duport C, Armengaud J, Schmitt C, Morin D, Lacapère J-J (2024) Elucidating the pivotal role of TSPO in porphyrin-related cellular processes, in Bacillus cereus. Biochimie 224:51–61. 10.1016/j.biochi.2024.02.008

Duport C, Schmitt C, Armengaud J (2026) TSPO safeguards porphyrin–iron balance under anoxic conditions in *Bacillus cereus*. mSystems 11:e01738–25. 10.1128/msystems.01738-25

El Chemali L, Akwa Y, Massaad-Massade L (2022) The mitochondrial translocator protein (TSPO): a key multifunctional molecule in the nervous system. Biochem J 479:1455–1466. 10.1042/BCJ20220050

Fan J, Lindemann P, Feuilloley MGJ, Papadopoulos V (2012) Structural and functional evolution of the translocator protein (18 kDa). Curr Mol Med 12:369–386. 10.2174/1566524011207040369

Farges R, Joseph-Liauzun E, Shire D, Caput D, Le Fur G, Ferrara P (1994) Site-directed mutagenesis of the peripheral benzodiazepine receptor: identification of amino acids implicated in the binding site of Ro5-4864. Mol Pharmacol 46:1160–1167. 10.1016/S0026-895X(25)09864-5

Farges R, Joseph-Liauzun E, Shire D, Caput D, Le Fur G, Loison G, Ferrara P (1993) Molecular basis for the different binding properties of benzodiazepines to human and bovine peripheral-type benzodiazepine receptors. FEBS Lett 335:305–308. 10.1016/0014-5793(93)80407-L

Gasteiger J, Marsili M (1980) Iterative partial equalization of orbital electronegativity - a rapid access to atomic charges. Tetrahedron 36:3219–3228. 10.1016/0040-4020(80)80168-2

Genheden S, Ryde U (2015) The MM/PBSA and MM/GBSA methods to estimate ligand-binding affinities. Expert Opin Drug Discov 10:449–461. 10.1517/17460441.2015.1032936

Ginter C, Kiburu I, Boudker O (2013) Chemical catalysis by the translocator protein (18 kDa). Biochemistry 52:3609–3611. 10.1021/bi400364z

Gowers R, Linke M, Barnoud J, Reddy T, Melo M, Seyler S, Domański J, Dotson D, Buchoux S, Kenney I, Beckstein O (2016) MDAnalysis: A python package for the rapid analysis of molecular dynamics simulations. Austin, Texas, pp 98–105

Guerra JVDS, Ribeiro-Filho HV, Bortot LO, Honorato RV, Pereira JGDC, Lopes-de-Oliveira PS (2020) ParKVFinder: A thread-level parallel approach in biomolecular cavity detection. SoftwareX 12:100606. 10.1016/j.softx.2020.100606

Guerra JVDS, Ribeiro-Filho HV, Jara GE, Bortot LO, Pereira JGDC, Lopes-de-Oliveira PS (2021) pyKVFinder: An efficient and integrable Python package for biomolecular cavity detection and characterization in data science. BMC Bioinformatics 22:607. 10.1186/s12859-021-04519-4

Guo Y (2020) Be cautious with crystal structures of membrane proteins or complexes prepared in detergents. Crystals 10:86. 10.3390/cryst10020086

Guo Y, Kalathur RC, Liu Q, Kloss B, Bruni R, Ginter C, Kloppmann E, Rost B, Hendrickson WA (2015) Structure and activity of tryptophan-rich TSPO proteins. Science 347:551–555. 10.1126/science.aaa1534

Hiser C, Montgomery BL, Ferguson-Miller S (2021) TSPO protein binding partners in bacteria, animals, and plants. J Bioenerg Biomembr 53:463–487. 10.1007/s10863-021-09905-4

Issop L, Duma L, Finet S, Lequin O, Lacapère J-J (2024) Among the recombinant TSPOs, the BcTSPO. Biochimie 224:16–28. 10.1016/j.biochi.2024.01.011

Jaremko Ł, Jaremko M, Giller K, Becker S, Zweckstetter M (2014) Structure of the mitochondrial translocator protein in complex with a diagnostic ligand. Science 343:1363–1366. 10.1126/science.1248725

Jaremko Ł, Jaremko M, Giller K, Becker S, Zweckstetter M (2015) Conformational flexibility in the transmembrane protein TSPO. Chem – A Eur J 21:16555–16563. 10.1002/chem.201502314

Javalgekar M, Thergarajan P, Silva J, Braine E, Brkljača R, Casillas-Espinosa PM, Dedeurwaerdere S, Haskali M, Kamil U, O’Brien TJ, Jones NC, Wright DK, Jupp B, Vivash L, Ali I (2026) Translocator protein positron emission tomography as a biomarker for posttraumatic epilepsy and behavioral comorbidities following traumatic brain injury. Epilepsia 67:6047–6060. 10.1002/epi.70410

Jo S, Cheng X, Islam SM, Huang L, Rui H, Zhu A, Lee HS, Qi Y, Han W, Vanommeslaeghe K, MacKerell ADJ, Roux B, Im W (2014) CHARMM-GUI PDB manipulator for advanced modeling and simulations of proteins containing nonstandard residues. Adv Protein Chem Struct Biol 96:235–265. 10.1016/bs.apcsb.2014.06.002

Jo S, Kim T, Im W (2007) Automated builder and database of protein/membrane complexes for molecular dynamics simulations. PloS One 2:e880. 10.1371/journal.pone.0000880

Jo S, Kim T, Iyer VG, Im W (2008) CHARMM-GUI: a web-based graphical user interface for CHARMM. J Comput Chem 29:1859–1865. 10.1002/jcc.20945

Jorgensen WL, Chandrasekhar J, Madura JD, Impey RW, Klein ML (1983) Comparison of simple potential functions for simulating liquid water. J Chem Phys 79:926–935. 10.1063/1.445869

Kollman PA, Massova I, Reyes C, Kuhn B, Huo S, Chong L, Lee M, Lee T, Duan Y, Wang W, Donini O, Cieplak P, Srinivasan J, Case DA, Cheatham TE (2000) Calculating structures and free energies of complex molecules: Combining molecular mechanics and continuum models. Acc Chem Res 33:889–897. 10.1021/ar000033j

Korkhov VM, Sachse C, Short JM, Tate CG (2010) Three-dimensional structure of TspO by electron cryomicroscopy of helical crystals. Structure 18:677–687. 10.1016/j.str.2010.03.001

Lacapère J-J, Delavoie F, Li H, Péranzi G, Maccario J, Papadopoulos V, Vidic B (2001) Structural and functional study of reconstituted peripheral benzodiazepine receptor. Biochem Biophys Res Commun 284:536–541. 10.1006/bbrc.2001.4975

Lacapère J-J, Duma L, Finet S, Kassiou M, Papadopoulos V (2020) Insight into the structural features of tspo: implications for drug development. Trends Pharmacol Sci 41:110–122. 10.1016/j.tips.2019.11.005

Lacapère J-J, Papadopoulos V (2024) Translocator protein (TSPO), still an enigmatic transmembrane protein: From structures to functions. Biochimie 224:1–2. 10.1016/j.biochi.2024.07.015

Laskowski RA, Swindells MB (2011) LigPlot+: multiple ligand-protein interaction diagrams for drug discovery. J Chem Inf Model 51:2778–2786. 10.1021/ci200227u

Laudette M, Lindbom M, Cinato M, Bergh P-O, Skålén K, Arif M, Miljanovic A, Czuba T, Perkins R, Smith JG, Lezoualc’h F, Levin MC, Borén J (2025) PCSK9 regulates cardiac mitochondrial cholesterol by promoting TSPO degradation. Circ Res 136:924–942. 10.1161/CIRCRESAHA.124.325629

Le Fur G, Vaucher N, Perrier ML, Flamier A, Benavides J, Renault C, Dubroeucq MC, Guérémy C, Uzan A (1983) Differentiation between two ligands for peripheral benzodiazepine binding sites, [3H]R05-4864 and [3H]PK 11195, by thermodynamic studies. Life Sci 33:449–457. 10.1016/0024-3205(83)90794-4

Lee J, Cheng X, Swails JM, Yeom MS, Eastman PK, Lemkul JA, Wei S, Buckner J, Jeong JC, Qi Y, Jo S, Pande VS, Case DA, Brooks CL III, MacKerell AD Jr, Klauda JB, Im W (2016) CHARMM-GUI input generator for NAMD, GROMACS, AMBER, OpenMM, and CHARMM/OpenMM simulations using the CHARMM36 additive force field. J Chem Theory Comput 12:405–413. 10.1021/acs.jctc.5b00935

Lee Y, Park Y, Nam H, Lee J-W, Yu S-W (2020) Translocator protein (TSPO): the new story of the old protein in neuroinflammation. BMB Rep 53:20–27. 10.5483/BMBRep.2020.53.1.273

Lefebvre C, Klein J, Khartabil H, Boisson J -C., Hénon E (2023) IGMPlot: A program to identify, characterize, and quantify molecular interactions. J Comput Chem 44:1750–1766. 10.1002/jcc.27123

Lefebvre C, Rubez G, Khartabil H, Boisson J-C, Contreras-García J, Hénon E (2017) Accurately extracting the signature of intermolecular interactions present in the NCI plot of the reduced density gradient versus electron density. Phys Chem Chem Phys 19:17928–17936. 10.1039/C7CP02110K

Li F, Liu J, Garavito RM, Ferguson-Miller S (2015a) Evolving understanding of translocator protein 18kDa (TSPO). Pharmacol Res 99:404–409. 10.1016/j.phrs.2015.03.022

Li F, Liu J, Liu N, Kuhn LA, Garavito RM, Ferguson-Miller S (2016) Translocator protein 18 kDa (TSPO): An old protein with new functions? Biochemistry 55:2821–2831. 10.1021/acs.biochem.6b00142

Li F, Liu J, Zheng Y, Garavito RM, Ferguson-Miller S (2015b) Crystal structures of translocator protein (TSPO) and mutant mimic of a human polymorphism. Science 347:555–558. 10.1126/science.1260590

Li H, Papadopoulos V (1998) Peripheral-type benzodiazepine receptor function in cholesterol transport. Identification of a putative cholesterol recognition/interaction amino acid sequence and consensus pattern. Endocrinology 139:4991–4997. 10.1210/endo.139.12.6390

Li X, Chen X, Yang F, Shu T, Jiang L, He B, Tang M, Li X, Fang D, Jose PA, Han Y, Yang Y, Zeng C (2025) Effect of mitochondrial translocator protein TSPO on LPS-induced cardiac dysfunction. J Adv Res 74:455–469. 10.1016/j.jare.2024.10.004

Liu J, Hiser C, Li F, Hall R, Garavito RM, Ferguson-Miller S (2023) New TSPO crystal structures of mutant and heme-bound forms with altered flexibility, ligand binding, and porphyrin degradation activity. Biochemistry 62:1262–1273. 10.1021/acs.biochem.2c00612

MacAskill MG, Stadulyte A, Williams L, Morgan TEF, Sloan NL, Alcaide-Corral CJ, Walton T, Wimberley C, McKenzie C-A, Spath N, Mungall W, BouHaidar R, Dweck MR, Gray GA, Newby DE, Lucatelli C, Sutherland A, Pimlott SL, Tavares AAS (2021) Quantification of macrophage-driven inflammation during myocardial infarction with^18^F-LW223, a novel TSPO radiotracer with binding independent of the rs6971 human polymorphism. J Nucl Med 62:536–544. 10.2967/jnumed.120.243600

Meng EC, Goddard TD, Pettersen EF, Couch GS, Pearson ZJ, Morris JH, Ferrin TE (2023) UCSF ChimeraX : Tools for structure building and analysis. Protein Sci 32:e4792. 10.1002/pro.4792

Mercadante D, Gräter F, Daday C (2018) CONAN: A tool to decode dynamical information from molecular interaction maps. Biophys J 114:1267–1273. 10.1016/j.bpj.2018.01.033

Michaud-Agrawal N, Denning EJ, Woolf TB, Beckstein O (2011) MDAnalysis: A toolkit for the analysis of molecular dynamics simulations. J Comput Chem 32:2319–2327. 10.1002/jcc.21787

Morin D, Lacapère J-J (2025) TSPO, reactive oxygen species and oxidative stress in physiological and pathological situations: a complex relationship. Biochimie 238:125–142. 10.1016/j.biochi.2025.08.002

Morris GM, Huey R, Lindstrom W, Sanner MF, Belew RK, Goodsell DS, Olson AJ (2009) AutoDock4 and AutoDockTools4: Automated docking with selective receptor flexibility. J Comput Chem 30:2785–2791. 10.1002/jcc.21256

Murail S, Robert J-C, Coïc Y-M, Neumann J-M, Ostuni MA, Yao Z-X, Papadopoulos V, Jamin N, Lacapère J-J (2008) Secondary and tertiary structures of the transmembrane domains of the translocator protein TSPO determined by NMR. Stabilization of the TSPO tertiary fold upon ligand binding. Biochim Biophys Acta BBA - Biomembr 1778:1375–1381. 10.1016/j.bbamem.2008.03.012

Pan Y, Huang N, Cho S, MacKerell AD (2003) Consideration of molecular weight during compound selection in virtual target-based database screening. J Chem Inf Comput Sci 43:267–272. 10.1021/ci020055f

Papadopoulos V, Baraldi M, Guilarte TR, Knudsen TB, Lacapère J-J, Lindemann P, Norenberg MD, Nutt D, Weizman A, Zhang M-R, Gavish M (2006) Translocator protein (18kDa): new nomenclature for the peripheral-type benzodiazepine receptor based on its structure and molecular function. Trends Pharmacol Sci 27:402–409. 10.1016/j.tips.2006.06.005

Park S-J, Kern N, Brown T, Lee J, Im W (2023) CHARMM-GUI PDB manipulator: Various PDB structural modifications for biomolecular modeling and simulation. Comput Resour Mol Biol 435:167995. 10.1016/j.jmb.2023.167995

Qiu W, Trinh TKH, Catalano C, Mehta A, Desai UR, Kellogg GE, Hendrickson WA, Guo Y (2025) Cholesterol-dependent enzyme activity of human TSPO1. Proc Natl Acad Sci 122:e2323045122. 10.1073/pnas.2323045122

Rao RM, El Dhaybi I, Cadet F, Etchebest C, Diharce J (2024) The mutual and dynamic role of TSPO and ligands in their binding process: An example with PK-11195. Biochimie 224:29–40. 10.1016/j.biochi.2024.03.009

Rivière G, Jaipuria G, Andreas LB, Leonov A, Giller K, Becker S, Zweckstetter M (2021) Membrane-embedded TSPO: an NMR view. Eur Biophys J 50:173–180. 10.1007/s00249-020-01487-0

Rupprecht R, Papadopoulos V, Rammes G, Baghai TC, Fan J, Akula N, Groyer G, Adams D, Schumacher M (2010) Translocator protein (18 kDa) (TSPO) as a therapeutic target for neurological and psychiatric disorders. Nat Rev Drug Discov 9:971–988. 10.1038/nrd3295

Sanner MF (1999) Python: a programming language for software intergration and development. J Mol Graph Model 17:57–61

Tarcsay Á, Paragi G, Vass M, Jójárt B, Bogár F, Keserű GM (2013) The Impact of Molecular Dynamics Sampling on the Performance of Virtual Screening against GPCRs. J Chem Inf Model 53:2990–2999. 10.1021/ci400087b

Tian C, Kasavajhala K, Belfon KAA, Raguette L, Huang H, Migues AN, Bickel J, Wang Y, Pincay J, Wu Q, Simmerling C (2020) ff19SB: Amino-acid-specific protein backbone parameters trained against quantum mechanics energy surfaces in solution. J Chem Theory Comput 16:528–552. 10.1021/acs.jctc.9b00591

Valdés-Tresanco MS, Valdés-Tresanco ME, Valiente PA, Moreno E (2021) gmx_MMPBSA: A new tool to perform end-state free energy calculations with GROMACS. J Chem Theory Comput 17:6281–6291. 10.1021/acs.jctc.1c00645

Veenman L, Levin E, Weisinger G, Leschiner S, Spanier I, Snyder SH, Weizman A, Gavish M (2004) Peripheral-type benzodiazepine receptor density and in vitro tumorigenicity of glioma cell lines. Biochem Pharmacol 68:689–698. 10.1016/j.bcp.2004.05.011

Verma A, Nye JS, Snyder SH (1987) Porphyrins are endogenous ligands for the mitochondrial (peripheral-type) benzodiazepine receptor. Proc Natl Acad Sci 84:2256–2260. 10.1073/pnas.84.8.2256

Wu EL, Cheng X, Jo S, Rui H, Song KC, Dávila-Contreras EM, Qi Y, Lee J, Monje-Galvan V, Venable RM, Klauda JB, Im W (2014) CHARMM-GUI Membrane Builder toward realistic biological membrane simulations. J Comput Chem 35:1997–2004. 10.1002/jcc.23702

Wu H, Wang Y, Tang C, Jones LO, Song B, Chen X-Y, Zhang L, Wu Y, Stern CL, Schatz GC, Liu W, Stoddart JF (2023a) High-efficiency gold recovery by additive-induced supramolecular polymerization of β-cyclodextrin. Nat Commun 14:1284. 10.1038/s41467-023-36591-0

Wu Z, Han Z, Tao L, Sun X, Su J, Hu J, Li C (2023b) Dynamic insights into the self-activation pathway and allosteric regulation of the orphan g-protein-coupled receptor gpr52. J Chem Inf Model 63:5847–5862. 10.1021/acs.jcim.3c00672

Xia Y, Ledwitch K, Kuenze G, Duran A, Li J, Sanders CR, Manning C, Meiler J (2019) A unified structural model of the mammalian translocator protein (TSPO). J Biomol NMR 73:347–364. 10.1007/s10858-019-00257-1

Yeh P-S, Li C-C, Lu Y-S, Chiang Y-W (2023) Structural insights into the binding and degradation mechanisms of protoporphyrin ix by the translocator protein TSPO. JACS Au 3:2918–2929. 10.1021/jacsau.3c00514

Yeliseev AA, Krueger KE, Kaplan S (1997) A mammalian mitochondrial drug receptor functions as a bacterial “oxygen” sensor. Proc Natl Acad Sci 94:5101–5106. 10.1073/pnas.94.10.5101

