## Supplementary material for "Conformational plasticity of the binding cavity influences ligand recognition in *Bacillus cereus* TSPO": SM 1

### *In-silico* exploration of *Bc*TSPO: protein-ligand interactions probed by docking and molecular dynamics simulations


#### 1. Validation of TSPO experimental structures

##### 1.1 Validation of the 3D structure

**Table S1:** Validation scores using ResProx web server for various experimental TSPO structures using Probity tools: 2MGY (model 1), 4RYI (chain A), 4UC1 (chain A), and 8E7W (chain A). Key quality metrics (Score Name) are reported with their corresponding Z-scores, and "Good" (green) or "Bad" (red) classifications, indicating structural quality.

| | 2MGY, model 1 | | 4RYI, chain A | | 4UC1, chain A | | 8E7W, chain A | |
|---|---|---|---|---|---|---|---|---|
| **Score Name** | **Quality** | **Z-score** | **Quality** | **Z-score** | **Quality** | **Z-score** | **Quality** | **Z-score** |
| **Standard deviation of $\chi1$ pooled** | Bad | 3.00 | Good | 1.69 | Good | 0.64 | Good | 1.02 |
| **Clash score** | Bad | 3.63 | Good | 1.01 | Good | 0.92 | Good | 0.27 |
| **Ramachandran outside of most favored** | Bad | 3.78 | Good | -0.70 | Good | -0.73 | Good | -1.10 |
| **RosettaHoles 1.0 score** | Bad | -3.64 | Bad | -2.10 | Good | -0.40 | Good | -0.55 |
| **Deviation of $\Theta$ angles** | Bad | 3.26 | Good | 0.33 | Good | -0.03 | Good | -0.74 |
| **Bump score** | Bad | 2.25 | Good | -0.16 | Good | -0.16 | Good | -0.16 |
| **Mean H-bond energy** | Good | 1.32 | Good | -0.70 | Good | -0.03 | Good | 0.65 |
| **$\chi1$ score** | Bad | 2.63 | Good | -0.68 | Good | 0.92 | Good | 1.02 |
| **Radius gyration score** | Good | 1.51 | Good | 0.72 | Good | 0.89 | Good | 0.90 |
| **Percentage of generously allowed $\Omega$ angles** | Good | -1.60 | Good | -1.60 | Good | -1.60 | Good | -1.60 |
| **Percentage of packing defects** | Good | 1.13 | Good | 0.01 | Good | 0.51 | Good | 0.75 |

| | | | | | | | | |
|---|---|---|---|---|---|---|---|---|
| **Percentage of 95% buried residues** | Good | -0.78 | Good | -0.78 | Good | -0.68 | Good | -0.68 |
| **Percentage of bad bond length** | Good | -0.33 | Good | -0.33 | Good | -0.33 | Good | -0.33 |
| **Percentage of bad bond angles** | Good | -0.69 | Good | -0.69 | Good | -0.69 | Good | -0.69 |
| **Ramachandran plot outliers** | Bad | 3.16 | Good | -0.11 | Good | -0.11 | Good | -0.11 |
| **Resolution (Å)** | Bad | 3.61 | Good | 2.01 | Good | 1.43 | Good | 1.47 |

### 2. MD simulation of apo *Bc*TSPO and *Bc*TSPO-ligand complexes

#### 2.1 System building

**Table S2:** MD simulation parameters.

| Parameter / Component | Details |
|---|---|
| Software | GROMACS 2024.3 |
| System Composition | DOPC membrane, TIP3P water, 0.15 M NaCl (neutralized) |
| System shape (Box) | Rectangular |
| Force Fields | Amber ff19SB (Protein), Lipid21 (Membrane), OpenFF (Ligands) |
| Non-bonded Interactions | Verlet cut-off scheme; rlist/rvdw/rcoulomb = 0.9 nm (vdW force-switch 1.0 to 1.2 nm); PME electrostatics (rcoulomb = 1.2 nm) |
| Constraints & Corrections | LINCS (H-bond constraints); EnerPres dispersion correction |
| Temperature Coupling | V-rescale/C-rescale; Groups: SOLU, MEMB, SOLV ; $\tau_t$ = 1.0 ps; ref_t = 303.15 K |
| Pressure Coupling | C-rescale (1.0 bar); Semi-isotropic; Compressibility: $4.510^{-5}$ $bar^{-1}$; $\tau_p$ = 5.0 ps |
| Replicates | 3 per system |

**Table S3:** System composition for apo and holo forms.

| System / Ligand | Cluster | DOPC | $Na^+$ | $Cl^-$ | Water (TIP3P) |
|---|---|---|---|---|---|
| Apo *Bc*TSPO | X-ray | 301 | 52 | 56 | 19797 |
| *Bc*TSPO-PPIX | C1 | 267 | 46 | 48 | 17341 |
| | C3 | 268 | 47 | 49 | 17736 |
| | C4 | 267 | 45 | 47 | 16996 |
| | C5 | 267 | 46 | 48 | 17322 |
| | X-ray | 268 | 47 | 49 | 17669 |
| *Bc*TSPO-Diazepam | C1 | 267 | 46 | 50 | 17344 |
| | C2 | 268 | 46 | 50 | 17383 |
| | C3 | 268 | 47 | 51 | 17684 |
| | C4 | 267 | 45 | 49 | 16982 |
| | C5 | 267 | 46 | 50 | 17276 |
| | C6 | 269 | 47 | 51 | 17773 |
| | X-ray | 269 | 47 | 51 | 17788 |
| *Bc*TSPO-PK11195 | C1 | 267 | 46 | 50 | 17367 |

| System / Ligand | Cluster | DOPC | $Na^+$ | $Cl^-$ | Water (TIP3P) |
|---|---|---|---|---|---|
| | C2 | 268 | 46 | 50 | 17304 |
| | C3 | 268 | 47 | 51 | 17760 |
| | C4 | 267 | 45 | 49 | 16976 |
| | C5 | 267 | 46 | 50 | 17245 |
| | C6 | 269 | 47 | 51 | 17711 |
| | X-ray | 268 | 47 | 51 | 17750 |
| *Bc*TSPO-Ro5-4864 | C1 | 267 | 46 | 50 | 17370 |
| | C2 | 268 | 46 | 50 | 17334 |
| | C3 | 268 | 47 | 51 | 17831 |
| | C4 | 267 | 45 | 49 | 16982 |
| | C5 | 267 | 46 | 50 | 17220 |
| | C6 | 269 | 47 | 51 | 17764 |
| | X-ray | 268 | 47 | 51 | 17761 |

**Table S4: Equilibration and production protocols**

| Step | Label | Ensemble | Time step (fs) | Duration | Restraints BB / SC / Lipid(kJ $mol^{-1}$ $nm^{-2}$) / Dih (kJ $mol^{-1}$ $rad^{-2}$) | Thermostat (303.15 K) | Barostat (1.0 bar) |
|---|---|---|---|---|---|---|---|
| 6.0 | Minimization | - | - | Until F < 1000 $mol^{-1}$ $rad^{-2}$ | 4000 / 2000 / 1000 / 1000 | - | - |
| 6.1 | Equilibration 1 | NVT | 1 | 125 ps | 4000 / 2000 / 1000 / 1000 | V-rescale | None |
| 6.2 | Equilibration 2 | NVT | 1 | 125 ps | 2000 / 1000 / 400 / 400 | V-rescale | None |
| 6.3 | Equilibration 3 | NPT | 2 | 250 ps | 1000 / 500 / 400 / 200 | V-rescale | C-rescale |
| 6.4 | Equilibration 4 | NPT | 2 | 500 ps | 500 / 200 / 200 / 200 | V-rescale | C-rescale |
| 6.5 | Equilibration 5 | NPT | 2 | 500 ps | 200 / 50 / 40 / 100 | V-rescale | C-rescale |
| 6.6 | Equilibration 6 | NPT | 2 | 500 ps | 50 / 0 / 0 / 0 | V-rescale | C-rescale |
| 7.0 | Production (apo BcTSPO) | NPT | 2 | 1000 ns | 0 / 0 / 0 / 0 | V-rescale | C-rescale |
| 7.0 | Production (holo BcTSPO) | NPT | 2 | 300 ns | 0 / 0 / 0 / 0 | V-rescale | C-rescale |

#### 2.2 Analysis of MD trajectories

All post-processing analyses were performed using tools from the GROMACS 2024.3 suite unless otherwise specified. Prior to analysis, periodic boundary conditions (PBC) were removed from the trajectories using the gmx trjconv command to ensure molecules remained whole. The analyses were conducted on the three independent replicas for each simulated system.

**Root Mean Square Deviation (RMSD)** The overall structural stability of the protein during the simulations was evaluated by calculating the Root Mean Square Deviation (RMSD). The `gmx rms` tool was used to compute the RMSD of the protein's Backbone atoms over time relative to the initial oriented structure (`step2_orient.gro`). To isolate the protein's internal motions, rotational and translational movements of the whole protein were removed by fitting to the reference structure's backbone atoms before the calculation.

**Root Mean Square Fluctuation (RMSF)** To identify local flexibility along the protein chain, the Root Mean Square Fluctuation (RMSF) was calculated for the Cα atoms of each residue. The `gmx rmsf -res` command was used for each 1 µs trajectory, with fit on the experimental orientation (step2_orient.gro from CHARMM-GUI with no prior minimization). This analysis highlights flexible residues and therefore regions with significant conformational changes in contrast to more rigid domains like the transmembrane helices.

**Radius of gyration (Rg)** The compactness of the protein structure throughout the simulation was monitored by calculating the Radius of Gyration (Rg) using the `gmx gyrate` tool. Rg was calculated for the protein's atoms, providing a measure of its overall dimensions and indicating any significant unfolding or compaction events.

**Minimum distance between transmembrane (TM) helices:** To monitor the relative movements between transmembrane (TM) helices, the minimum distance between specific helical pairs (e.g., TM1-TM2, TM1-TM3, TM1-TM4, TM1-TM5) was calculated. Custom index groups corresponding to the atoms of each TM helix were created using `gmx make_ndx`. The `gmx mindist` tool was then used to compute the minimum distance between these predefined groups over the course of the simulation trajectory.

**Data visualization and plotting:** The numerical output from the GROMACS analyses, typically in `.xvg` or `.xpm` formats, was processed, analyzed, and visualized using custom Python scripts. The `pandas` library was utilized for efficient data manipulation and management of the time-series data. Numerical operations and array manipulations were handled by the `numpy` library. All 2D plots, such as RMSD, RMSF, and Rg over time, were generated using `matplotlib.pyplot`. For more complex and interactive visualizations, including the 3D representation of the free energy landscapes and other multi-dimensional data, the `plotly` library (specifically `plotly.graph_objects` and `plotly.figure_factory`) was employed.

#### 2.3 Radius of gyration over the 1 μs trajectory

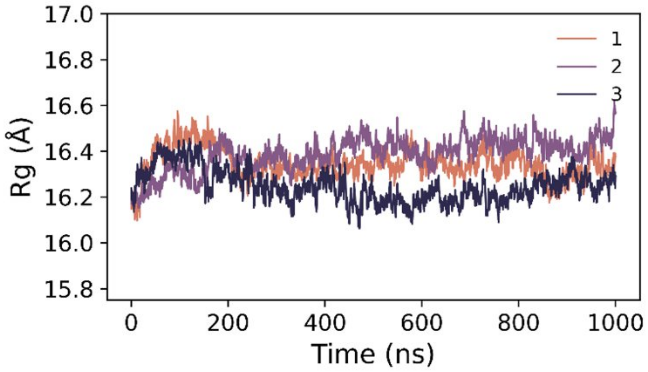


**Figure S1:** Protein radius of gyration of apo *Bc*TSPO in a DOPC bilayer over time for three independent replicas.

#### 2.4 B-factor estimation from RMSF

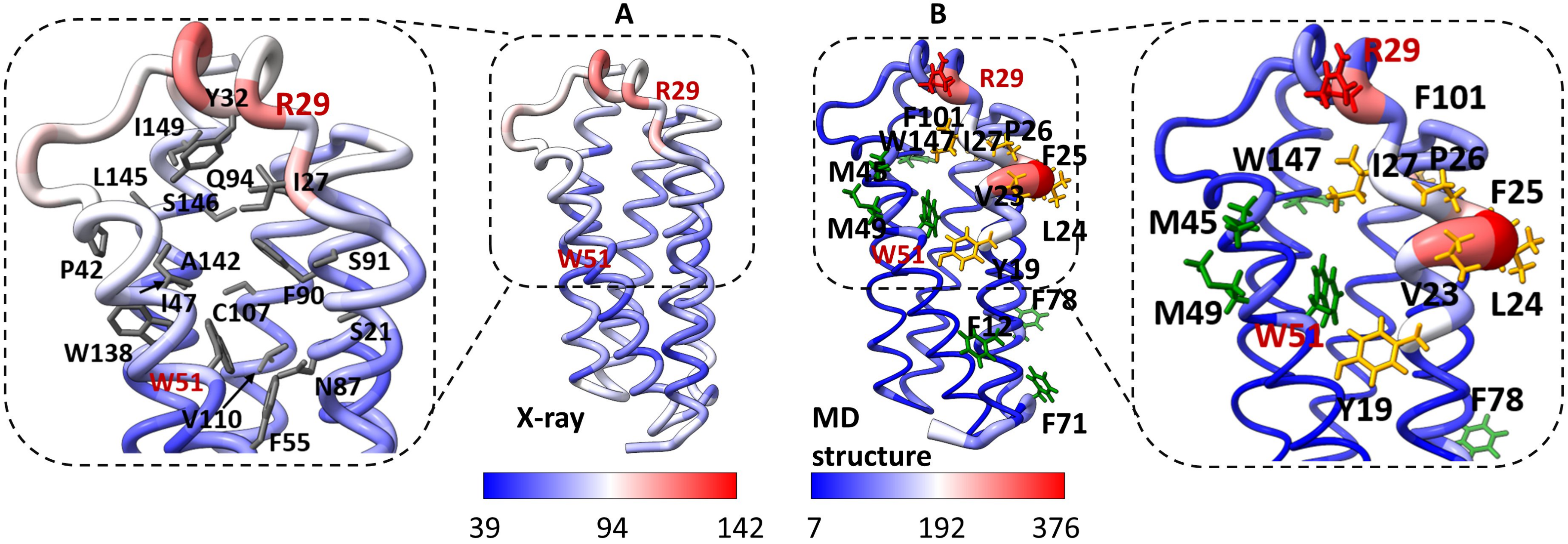


**Figure S2:** Structural mapping of apo *Bc*TSPO flexibility and ligand binding cavity. A) View of the binding cavity on the *Bc*TSPO (4RYI) structure colored according to the experimental B-factor with the constituent residue sidechains highlighted in gray. B) The 3D structure colored according to the theoretical B-factor derived from RMSF values of the apo *Bc*TSPO MD simulation in DOPC bilayers. The theoretical B-factor was obtained using the following equation $B_i = \frac{8\pi^2}{3}(\rho_i^{RMSF})^2$. Colors indicate the degree of flexibility: sidechains of regions with the highest fluctuations (RMSF > 2.9 Å) are shown in red, with moderate-high fluctuations (~2 Å) in orange, and with moderate fluctuations (1.5 to 2 Å) in green, respectively.

**Table S5:** Comparison of experimental holo and apo B-factors with the theoretical ones estimated from the RMSF values of the MS concantenated 3 µs trajectory for highly fluctuating residues. The standard deviation for the experimental holo (4RYI) and apo (4RYM) were calculated by taking into account the variation of the B factor over all amino acids of each residue. For the apo MD, the standard deviation was calculated over the three replicates.

| Residue | Holo (4RYI) | Apo (4RYM) | Apo MD | Residue | Holo (4RYI) | Apo (4RYM) | Apo MD |
|---|---|---|---|---|---|---|---|
| **F12** | 60.3 ± 7.7 | 57.2 ± 4.6 | 78.6 ± 15.6 | **M49** | 71.0 ± 9.2 | 67.2 ± 11.0 | 60.0 ± 7.5 |
| **Y19** | 67.1 ± 6.7 | 59.0 ± 8.5 | 133.0 ± 85.0 | **W51** | 73.4 ± 6.5 | 60.0 ± 4.9 | 79.2 ± 54.5 |
| **V20** | 63.2 ± 8.3 | 60.5 ± 5.9 | 49.4 ± 13.2 | **F71** | 60.9 ± 6.7 | 70.7 ± 6.5 | 92.2 ± 29.5 |
| **S21** | 74.7 ± 5.2 | 65.3 ± 7.0 | 46.3 ± 19.1 | **K72** | 83.1 ± 11.7 | 65.6 ± 5.2 | 79.2 ± 4.1 |
| **S22** | 77.8 ± 9.6 | 69.2 ± 6.7 | 69.6 ± 40.2 | **F78** | 62.7 ± 12.0 | 73.4 ± 10.5 | 97.8 ± 21.5 |
| **V23** | 74.6 ± 8.8 | 67.1 ± 5.6 | 124.4 ± 26.3 | **Q94** | 76.9 ± 12.3 | 79.4 ± 11.8 | 66.1 ± 26.9 |
| **L24** | 69.2 ± 6.2 | 87.0 ± 9.9 | 184.8 ± 60.6 | **F95** | 87.6 ± 15.2 | 81.9 ± 9.6 | 55.9 ± 8.1 |
| **F25** | 78.0 ± 4.5 | 76.8 ± 9.5 | 149.4 ± 100.1 | **S96** | 85.4 ± 7.0 | 83.3 ± 18.9 | 49.8 ± 6.0 |
| **P26** | 81.6 ± 3.4 | 78.8 ± 7.7 | 151.7 ± 72.9 | **Q97** | 92.1 ± 18.7 | 79.7 ± 11.9 | 70.7 ± 19.0 |
| **I27** | 108.5 ± 17.2 | 76.9 ± 11.4 | 151.7 ± 65.2 | **K98** | 76.7 ± 9.4 | 60.5 ± 5.8 | 62.6 ± 2.4 |
| **D28** | 85.4 ± 13.4 | 76.0 ± 11.8 | 77.2 ± 12.7 | **N99** | 67.8 ± 6.3 | 68.1 ± 11.4 | 66.0 ± 16.6 |
| **R29** | 114.3 ± 6.0 | 79.0 ± 4.5 | 234.3 ± 76.7 | **F101** | 73.0 ± 7.6 | 65.0 ± 9.9 | 219.8 ± 65.8 |
| **Y32** | 99.1 ± 8.7 | 65.5 ± 7.0 | 66.3 ± 11.1 | **A103** | 72.0 ± 5.3 | 69.4 ± 6.3 | 83.1 ± 44.7 |
| **D33** | 117.2 ± 7.7 | 85.1 ± 14.4 | 86.7 ± 12.0 | **W147** | 77.1 ± 10.3 | 54.3 ± 7.8 | 60.1 ± 33.8 |
| **M45** | 82.9 ± 11.2 | 90.5 ± 16.4 | 76.9 ± 5.1 | | | | |

#### 2.5 Minimum distance between TM1 and TM2, TM1 and TM3

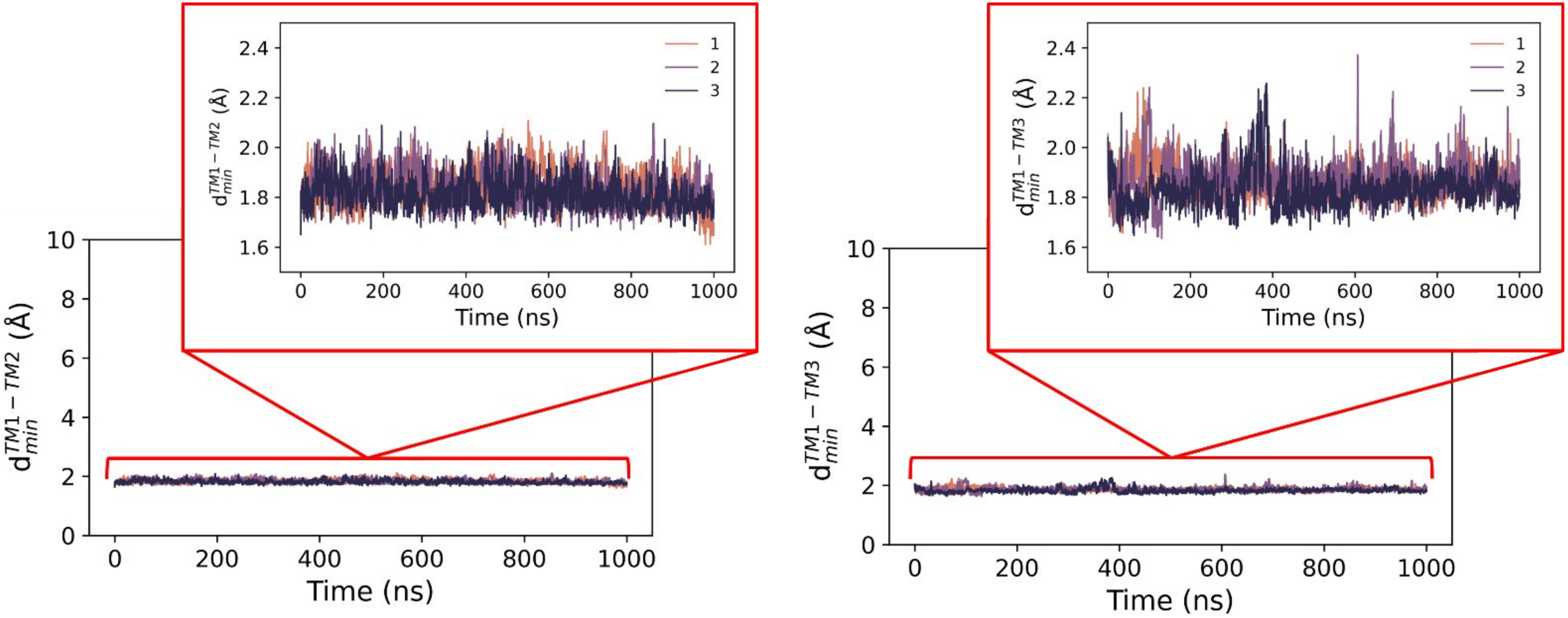


**Figure S3:**Minimum distance between transmembrane helices TM1-TM2, $d_{min}^{TM1\text{-}TM2}$ (left panel) and TM1-TM3, $d_{min}^{TM1\text{-}TM3}$ (right panel) over time for three independent replicas. Insets provide zoomed views of the respective y-axis ranges to highlight local fluctuating minimum distance between transmembrane helices TM1-TM2, $d_{min}^{TM1\text{-}TM2}$ (left panel) and TM1-TM3, $d_{min}^{TM1\text{-}TM3}$ (right panel) over time for three independent replicas. Insets provide zoomed views of the respective y-axis ranges to highlight local fluctuations

#### 2.6 Cavity volume evolution over the 1 µs trajectory

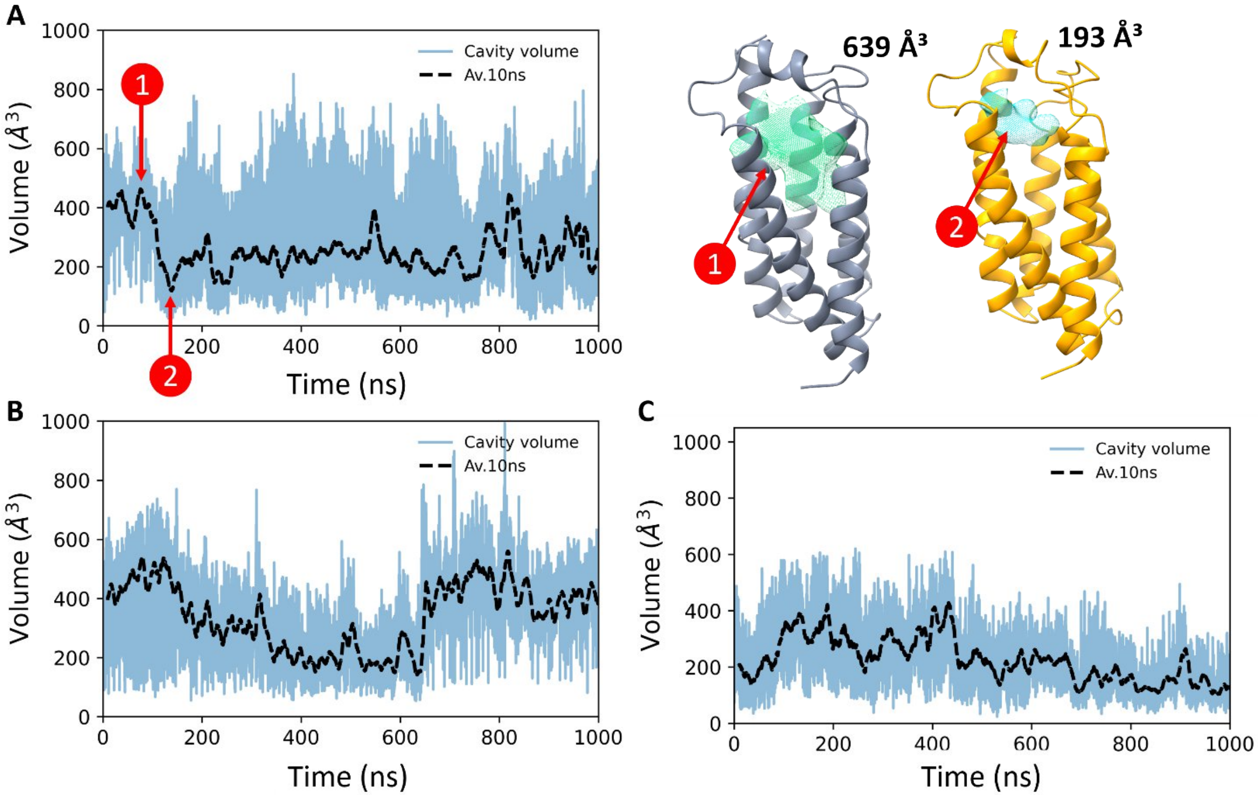


**Figure S4:** Cavity volume analysis of apo *Bc*TSPO over time for three independent replicas. A) replica 1, alongside 3D representations showing the internal cavity (cyan mesh) at two points on the trajectory for high (1) and low (2) volume states. B) replica 2; C) replica 3. The light blue line represents the cavity volume using KVFinder, and the black dotted line (Av. 10 ns) represents the average of the volume calculated over a 10 ns window.

#### 2.7 Clustering using CONAN tools over the 3 μs concatenated trajectories

Interaction matrices were generated by enabling matrix outputs (“RUN_MDMAT yes”, “MATRICES yes”) with defined truncation cutoffs (“TRUNC 1.0”, “TRUNC_INTER 0.5”) and an economy mode (“ECONOMY yes”) to optimize computational efficiency. To identify distinct, stable conformational states of the apo *Bc*TSPO, clustering was performed based on similarity of inter-residue contact maps calculated for all the frames of the trajectory. For this step, CONAN was configured to generate 10 clusters (“K_TRAJ_CLUSTERS 1-10”) based on the analysis of the generated dendrograms without recalculating the matrices (“RUN_MDMAT no”).

**A**

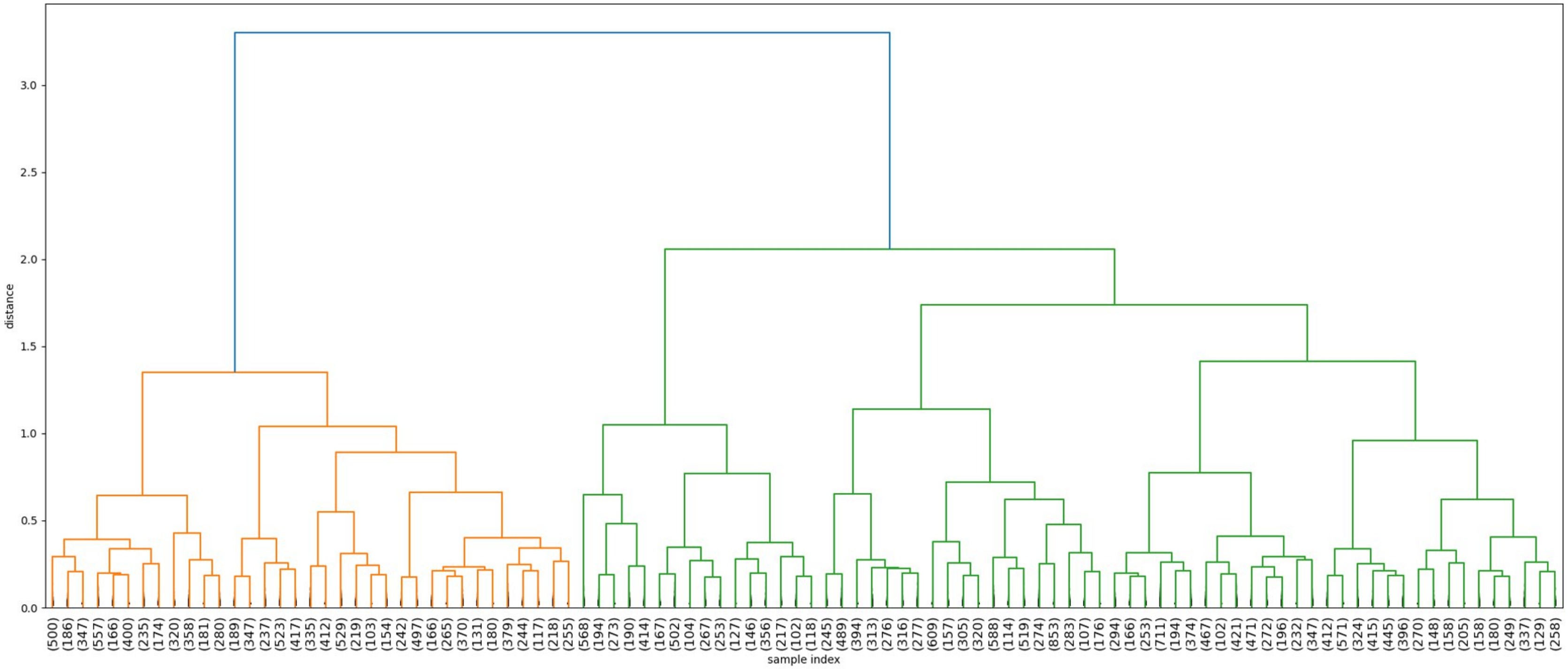

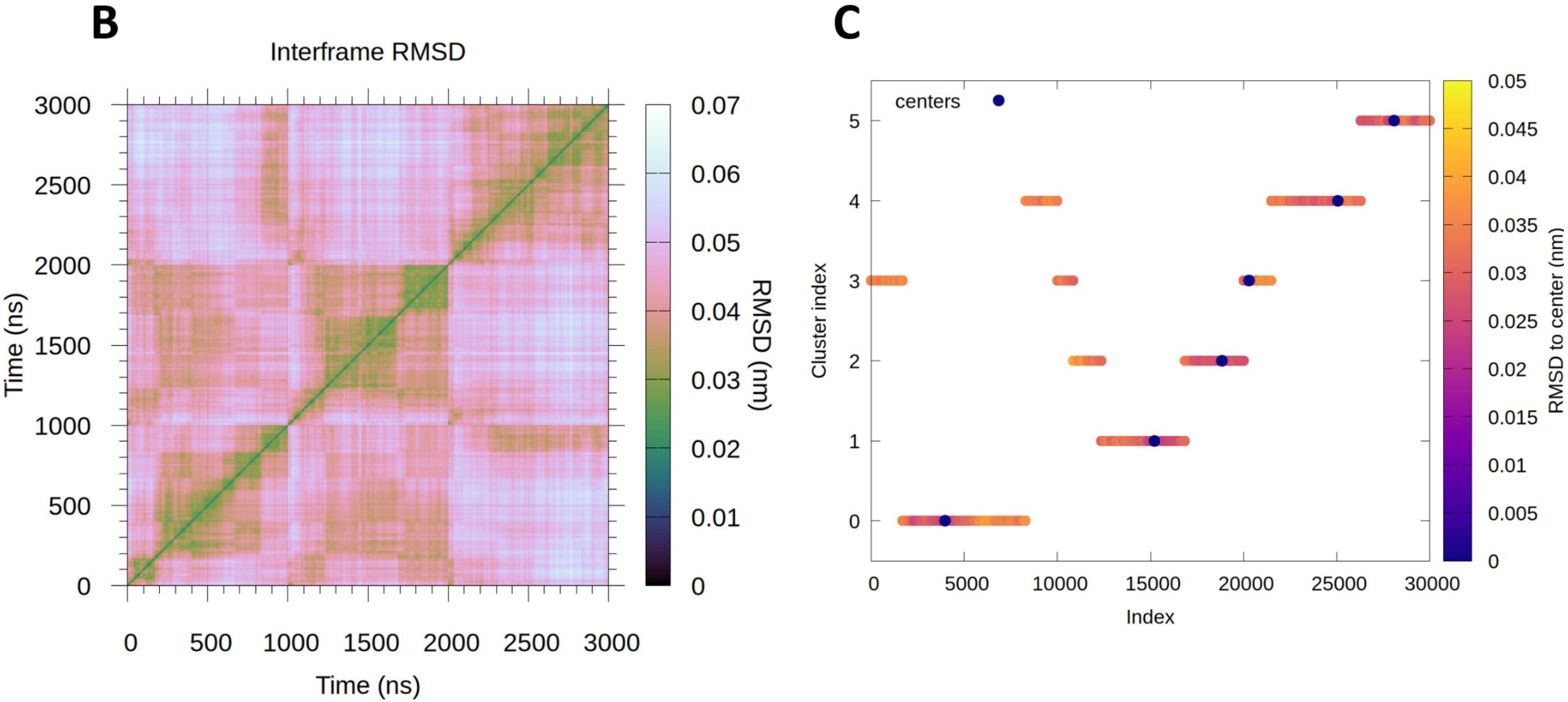


**Figure S5:** Conformational analysis of the 3 µs molecular dynamics trajectory of the *Bc*TSPO apo form. All analyses were performed using the CONAN tool. A) Hierarchical clustering dendrogram showing the structural relationship between simulation frames. The y-axis represents the RMSD distance between clusters. B) Interframe RMSD matrix. The color scale indicates the interframe RMSD (nm) between any two frames of the trajectory, highlighting periods of conformational stability (dark squares along the diagonal) and transitions. C) Distribution of simulation frames among the six identified conformational clusters. Each point's color corresponds to its RMSD from the cluster's center (centroid), which is marked by a blue dot. Two clusters are shared across replicates: C4 is sampled in all three replicates (13.3 % of frames: 1673 (replicate 1), 845 (replicate 2), 1480 (replicate 3)); C5 is sampled in replicated 1 and 3 (21.8 %: 1712 (replicate 1), 4816 (replicate 3)) whereas the remaining four clusters are mainly sampled within a single replicate: C1 22.1% (replicate 1), C2 15.0% (replicate 2), C3 15.5% (replicate 2), C6 12.3% (replicate 3).

**Table S6:** Closest contacts for the minimum inter-helical distances for the 1 µs replicates of apo *Bc*TSPO MD simulations.

| | **Closest contacts** | **% of frames** |
| --- | --- | --- |
| **TM1-TM2** | OH Y15 - CO A52 | 68 ± 5 [a] |
| | Hg S7 - Od1 N67 | 19 ± 7 [a] |
| **TM1-TM3** | OH S21 - OH Y84 | 72 [b]; 67 [c]; 1 [d] |
| | L17 - Y84 | 37 [d] |
| | S21 - Q88 | 21 [d] |
| **TM1-TM4** | F18 - L117 | 49 ± 16 [a] |
| | F18 - V110 | 46 ± 13 [a] |
| **TM1-TM5** | F18 - Y135 | 95 ± 4 [a] |

[a] across the 3 replicates; [b] replicate 1; [c] replicate 2; [d] replicate 3;

**Table S7:** Summary of the six CONAN clusters identified from the 3 µs apo *Bc*TSPO trajectory. Pruned RMSD was used here to evaluate mainly the deviation of the structurally conserved transmembrane core of the protein while excluding the most fluctuating loop regions, ligand volumes ($Å^3$) are indicated and were calculated with KVFinder (Guerra et al. 2020).

| Cluster | Free energy (kJ/mol) | Pruned RMSD | All pair RMSD | Pruned pairs | Binding cavity volume ($Å^3$) |
| --- | --- | --- | --- | --- | --- |
| **4RYI (ref)** | - | - | - | - | 660 |
| **C1** | 0.7 | 0.9 | 1.5 | 128 | 591 |
| **C2** | 1.3 | 1.0 | 1.5 | 127 | 318 |
| **C3** | 5.9 | 1.0 | 1.7 | 129 | 613 |
| **C4** | 2.1 | 0.9 | 1.0 | 143 | 673 |
| **C5** | 1.3 | 0.9 | 1.8 | 125 | 429 |
| **C6** | 3.4 | 1.1 | 1.5 | 125 | 383 |

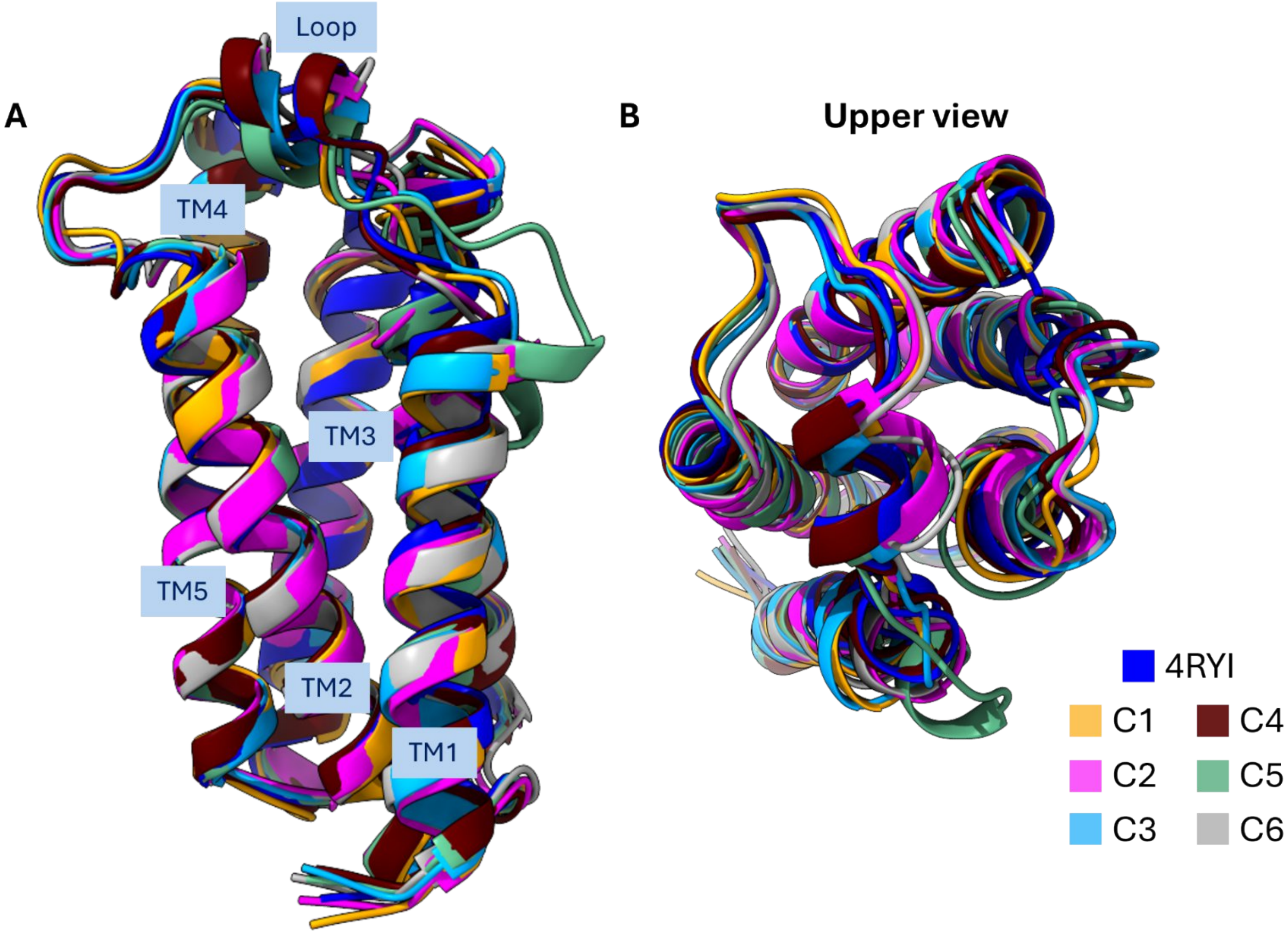


**Figure S6:** Structural alignment between X-ray structure of *Bc*TSPO (4RYI) and the C1-C6 clusters identified from the 3 µs trajectory (3 replicates) of the *Bc*-TSPO apo form.

### 3. Docking validation

#### 3.1 TSPO-ligand docking protocol

**Table S8:** Docking interaction energy ($E_{int}$), its normalized by the ligand molecular weight values $E_{int, norm}$, reference RMSD (Ref RMSD) and Estimated Potential of Binding (EPDB) (Morris, Goodsell, et al. 2009) of the experimental structures *Bc*TSPO (4RYI), mTSPO (2MGY), and *Rs*TSPO (4UC1 and 8E7W). The binding energies $E_{int}$ (kcal/mol) were obtained using AutoDock 4.2.6 with a grid box volume of 8000 $Å^3$ (40x40x40, 0.5 Å spacing) centred on the center of mass of each ligand.

| TSPO-ligand | $E_{int}$ (kcal/mol) | $E_{int, norm}$ (kcal/mol/kDa) | Ref RMSD (Å) | EPDB (kcal/mol) |
| --- | --- | --- | --- | --- |
| *Bc*TSPO-PK 11195 | -10.1 ± 0.1 | -28.6 | 0.7 ± 0.0 | -10.4 |
| mTSPO-PK 11195 | -9.3 ± 0.0 | -26.4 | 2.4 ± 0.1 | -9.2 |
| *Rs*TSPO-PPIX | -12.6 ± 0.1 | -22.4 | 0.5 ± 0.0 | -12.7 |
| *Rs*TSPO-HEME | -16.4 ± 0.0 | -26.7 | 0.9 ± 0.1 | -16.1 |

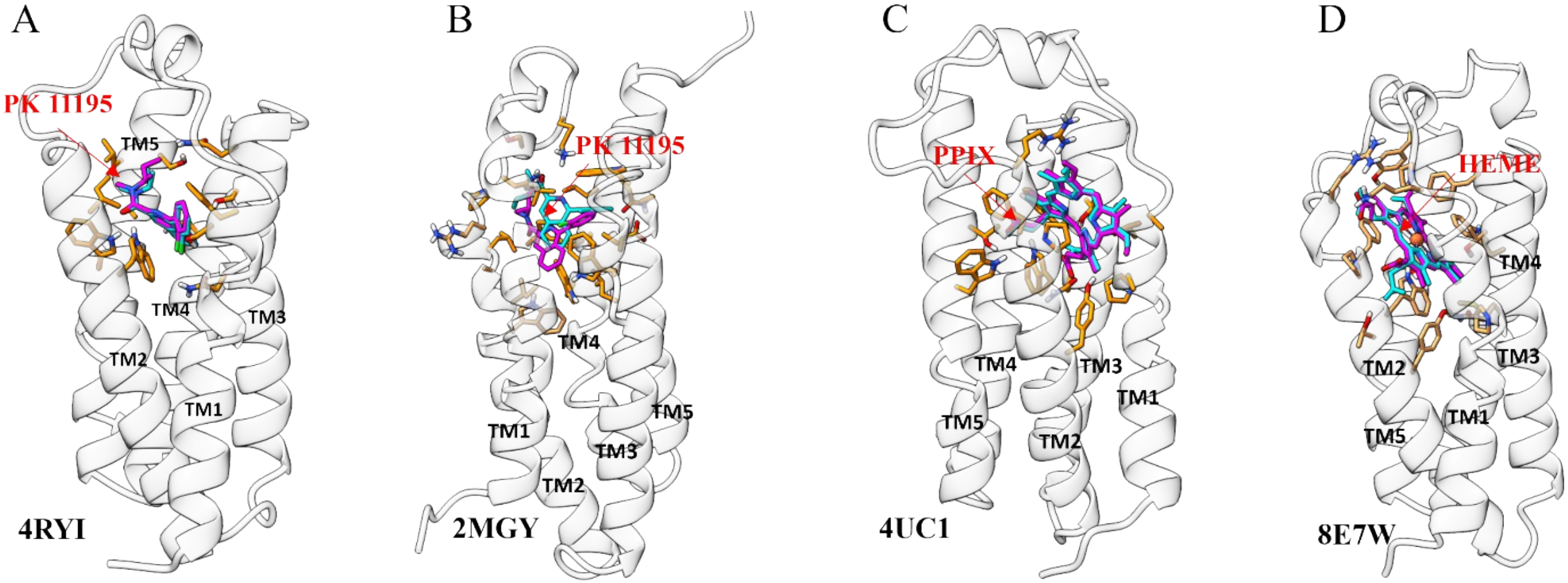


**Figure S7:** Overlay of experimental (ligand in cyan) and docked (ligand in magenta) structures of TSPO-ligand complexes: A) *Bc*TSPO with PK 11195, B) mTSPO with PK 11195, C) *Rs*TSPO with PPIX, and D) *Rs*TSPO with HEME. The ligands are represented in cyan (experimental X-ray or NMR structure) or in magenta (best scoring docked position with Autodock 4.2.6). Protein residues within 4 Å of the ligand docked pose are represented in orange.

#### 3.2 Docking poses

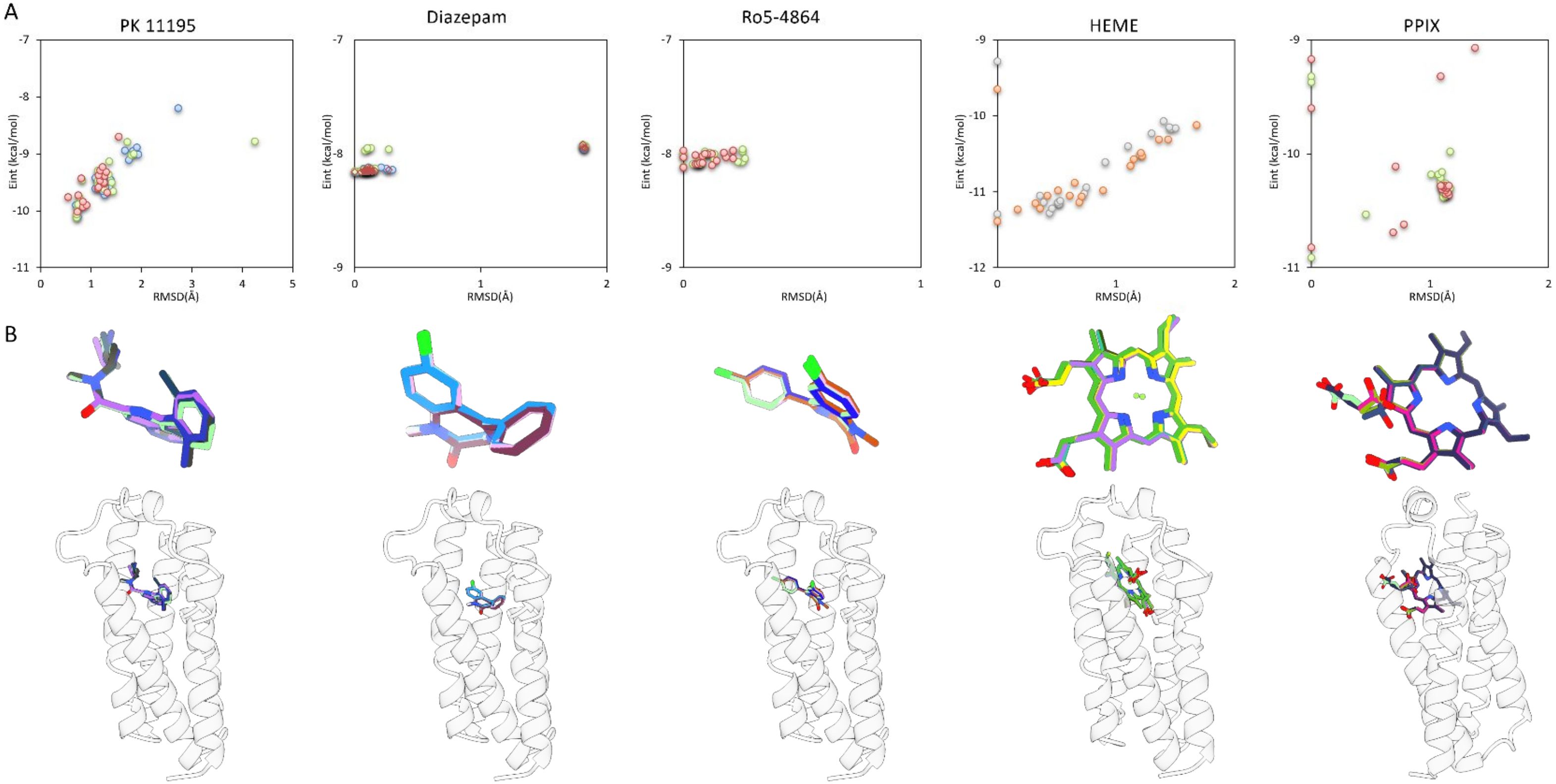


**Figure S8:** Molecular docking analysis of ligands with *Bc*TSPO protein (4RYI). A) 2D plot illustrating the relationship between the binding energy ($E_{int}$, kcal/mol) and RMSD for ligand clusters. Each plot represents a different ligand: PK 11195, Diazepam, Ro5-4864, HEME, and PPIX. Data point represents docked poses from three independent replicates distinguished by colour (light red, light blue and light green), with each replicate consisting of 20 runs. The binding energy indicates predicted interaction strength, while RMSD reflects the ligand poses across runs. B) 3D structural representations of docked ligands within the *Bc*TSPO binding pocket. For each ligand, the top 5 ranked poses from the first replicate are shown in varying colours to illustrate conformational convergence, with the protein backbone shown in white ribbon.

**Table S9**: Interaction energies $E_{int}$, (kcal/mol) for diazepam (Zinc database), Ro5-4864 (Zinc database), PK 11195 (PDB: 4RYI), PPIX (4UC1) and HEME (8E7W) docked to *Bc*TSPO (X-ray 4RYI structure) and six *Bc*TSPO clusters (C1-C6) obtained from 3 µs concatenated trajectory. Values represent the mean ± standard deviation of three independent docking runs using Autodock 4.2. Binding cavity volumes ($Å^3$) for each structure and ligand volumes ($Å^3$), are indicated and were calculated with KVFinder (Guerra et al. 2020). Due to a small binding cavity volume, docking of large ligands (PPIX and HEME) has not been successful for C2 and C6 conformations, respectively. Ligand volumes have been calculated with a python script in PyMOL after adding hydrogens. Atoms are modelled in PyMOL by their van der Waals radius found in a.vdw. For the calculation, each ligand was approximated by a grid with points spaced by 0.2 Å such as the calculated volume corresponds to the number of point inside the grid x 0.002 $Å^3$.

| | **Binding cavity volume ($Å^3$)** | **Diazepam** | **Ro5-4864** | **PK 11195** | **PPIX** | **HEME** |
|---|---|---|---|---|---|---|
| | | **$E_{int}$** [a] | **$E_{int}$** | **$E_{int}$** | **$E_{int}$** | **$E_{int}$** |
| **Ligand volume ($Å^3$)** | **-** | 237 | 251 | 322 | 510 | 534 |
| **4RYI** | 660 | -8.2 ± 0.0 | -8.1 ± 0.0 | -10.1 ± 0.1 | -10.8 ± 0.2 | -11.3 ± 0.1 |
| **C1** | 591 | -6.3 ± 0.0 | -6.6 ± 0.0 | -5.8 ± 0.0 | -4.1 ± 0.1 | -2.3 ± 0.2 |
| **C2** | 318 | -5.9 ± 0.1 | -6.4 ± 0.0 | -5.3 ± 0.3 | - | - |
| **C3** | 613 | -8.3 ± 0.0 | -8.4 ± 0.0 | -8.9 ± 0.0 | -8.6 ± 0.4 | -10.4 ± 0.2 |
| **C4** | 673 | -7.6 ± 0.0 | -8.4 ± 0.0 | -9.0 ± 0.1 | -5.0 ± 0.6 | -5.9 ± 0.2 |
| **C5** | 429 | -7.1 ± 0.0 | -7.5 ± 0.0 | -7.3 ± 0.0 | -8.4 ± 0.1 | -7.7 ± 0.4 |
| **C6** | 383 | -7.2 ± 0.0 | -6.4 ± 0.0 | -8.3 ± 0.6 | - | - |

[a] $E_{int}$ (kcal/mol)

#### 3.3 Clusters versus X-ray: docking & IGMPlot analysis

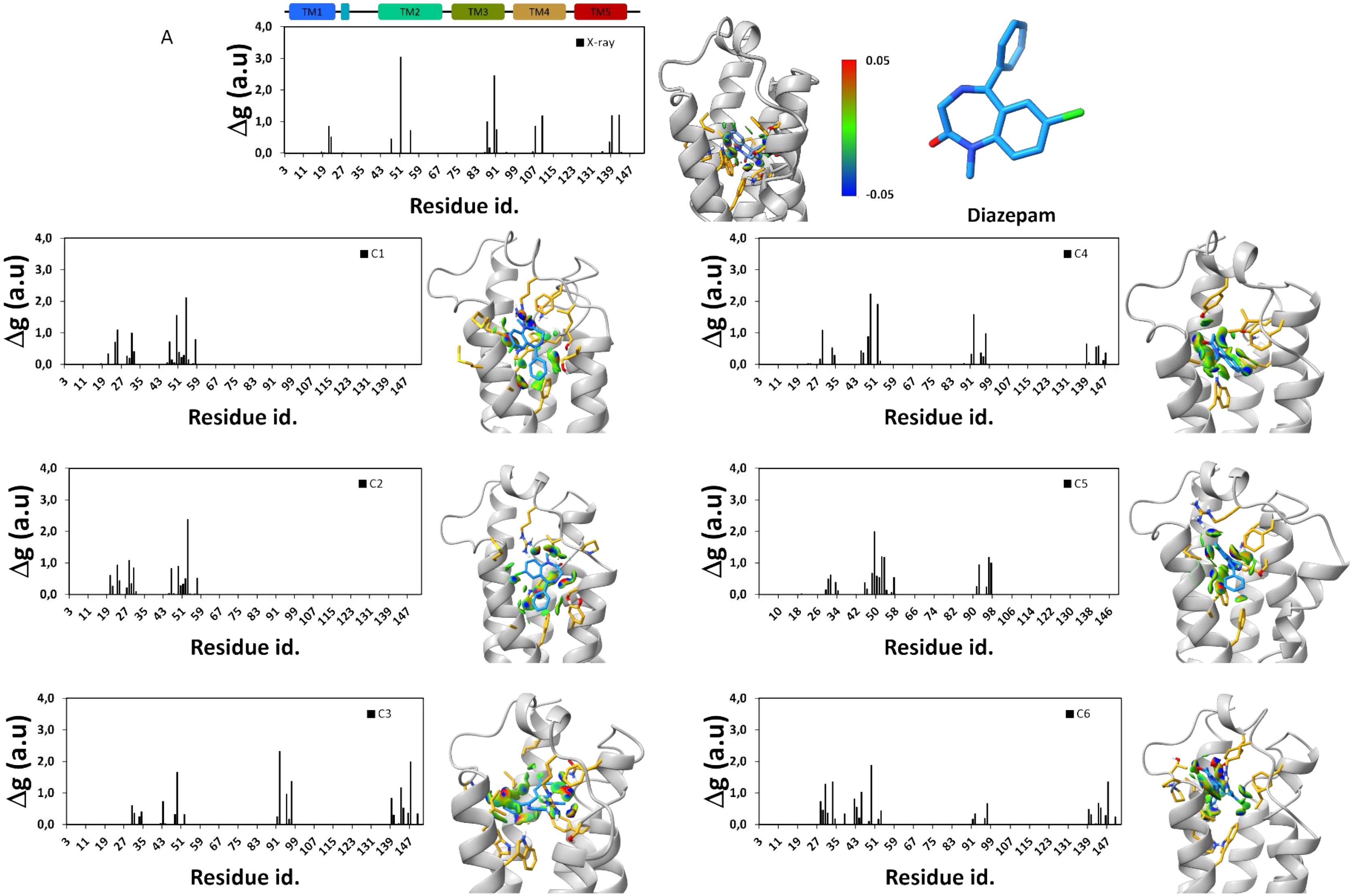

B

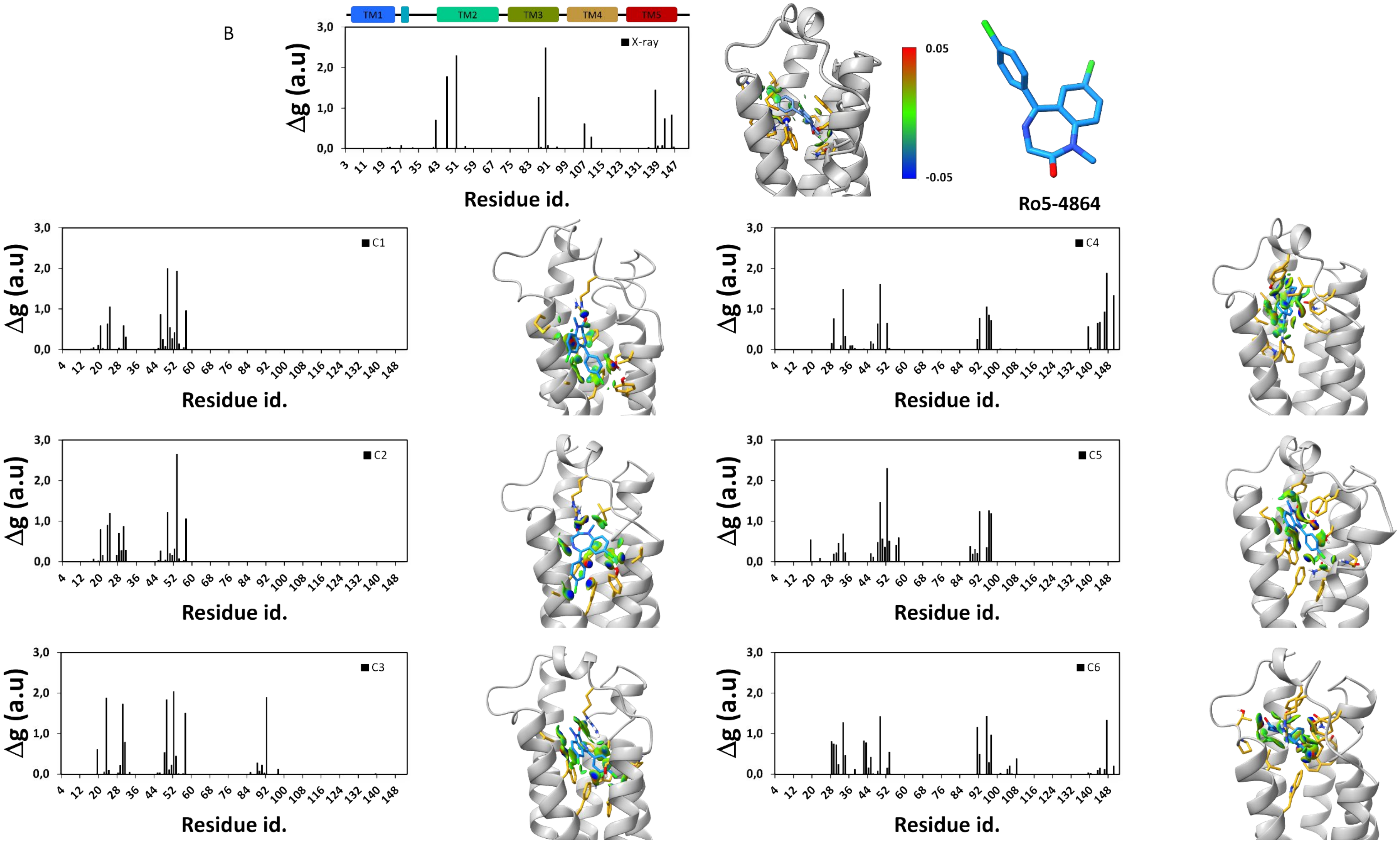

TM1
TM2
TM3
TM4
TM5
X-ray
Δg (a.u)
3,0
2,0
1,0
0,0
3 11 19 27 35 43 51 59 67 75 83 91 99 107 115 123 131 139 147
Residue id.
0.05
-0.05
Ro5-4864
C1
Δg (a.u)
3,0
2,0
1,0
0,0
4 12 20 28 36 44 52 60 68 76 84 92 100 108 116 124 132 140 148
Residue id.
C4
Δg (a.u)
3,0
2,0
1,0
0,0
4 12 20 28 36 44 52 60 68 76 84 92 100 108 116 124 132 140 148
Residue id.
C2
Δg (a.u)
3,0
2,0
1,0
0,0
4 12 20 28 36 44 52 60 68 76 84 92 100 108 116 124 132 140 148
Residue id.
C5
Δg (a.u)
3,0
2,0
1,0
0,0
4 12 20 28 36 44 52 60 68 76 84 92 100 108 116 124 132 140 148
Residue id.
C3
Δg (a.u)
3,0
2,0
1,0
0,0
4 12 20 28 36 44 52 60 68 76 84 92 100 108 116 124 132 140 148
Residue id.
C6
Δg (a.u)
3,0
2,0
1,0
0,0
4 12 20 28 36 44 52 60 68 76 84 92 100 108 116 124 132 140 148
Residue id.

C

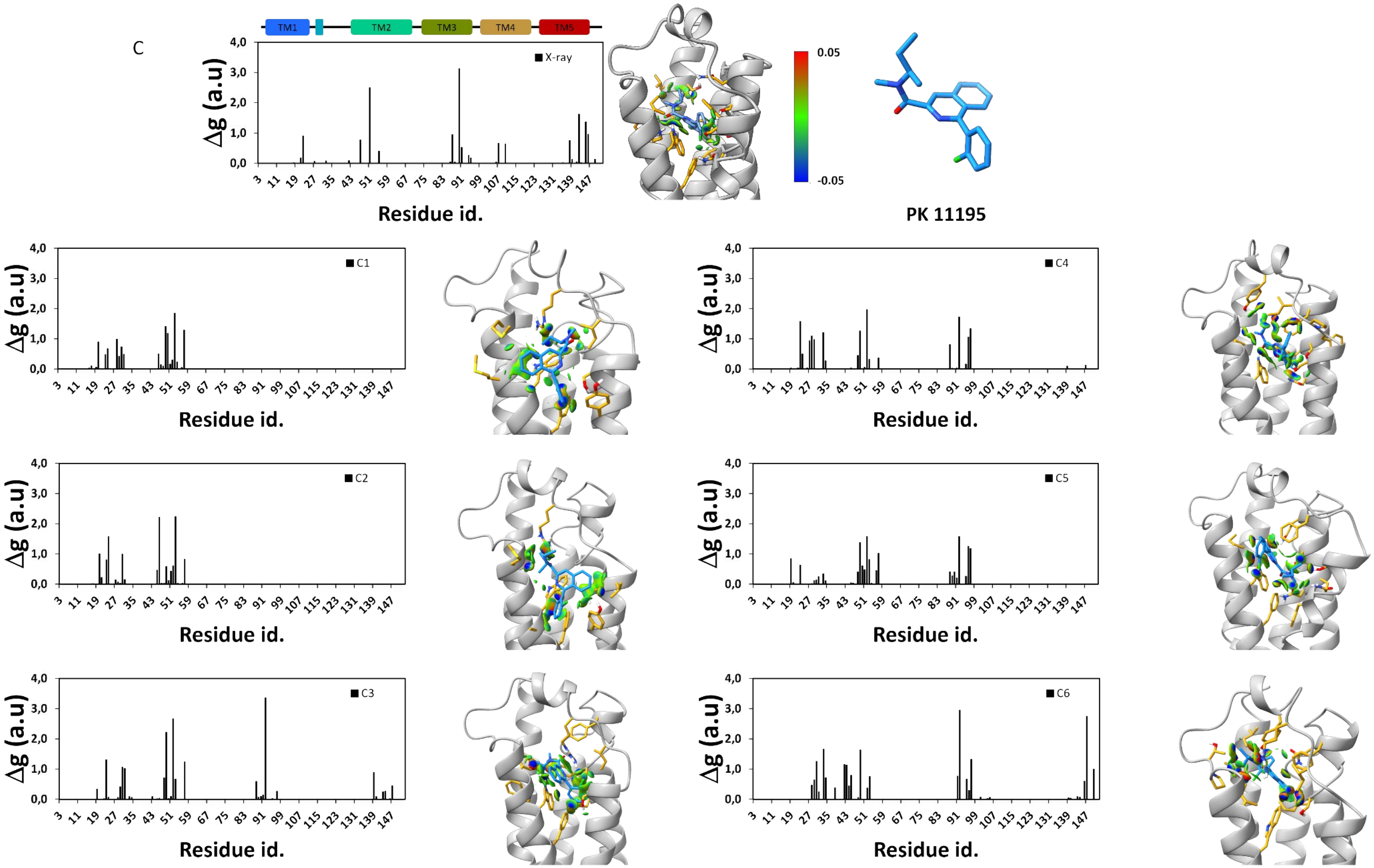


TM1
TM2
TM3
TM4
TM5
Δg (a.u)
4,0
3,0
2,0
1,0
0,0
X-ray
3 11 19 27 35 43 51 59 67 75 83 91 99 107 115 123 131 139 147
Residue id.
0.05
-0.05
PK 11195
Δg (a.u)
4,0
3,0
2,0
1,0
0,0
C1
3 11 19 27 35 43 51 59 67 75 83 91 99 107 115 123 131 139 147
Residue id.
Δg (a.u)
4,0
3,0
2,0
1,0
0,0
C4
3 11 19 27 35 43 51 59 67 75 83 91 99 107 115 123 131 139 147
Residue id.
Δg (a.u)
4,0
3,0
2,0
1,0
0,0
C2
3 11 19 27 35 43 51 59 67 75 83 91 99 107 115 123 131 139 147
Residue id.
Δg (a.u)
4,0
3,0
2,0
1,0
0,0
C5
3 11 19 27 35 43 51 59 67 75 83 91 99 107 115 123 131 139 147
Residue id.
Δg (a.u)
4,0
3,0
2,0
1,0
0,0
C3
3 11 19 27 35 43 51 59 67 75 83 91 99 107 115 123 131 139 147
Residue id.
Δg (a.u)
4,0
3,0
2,0
1,0
0,0
C6
3 11 19 27 35 43 51 59 67 75 83 91 99 107 115 123 131 139 147
Residue id.

D

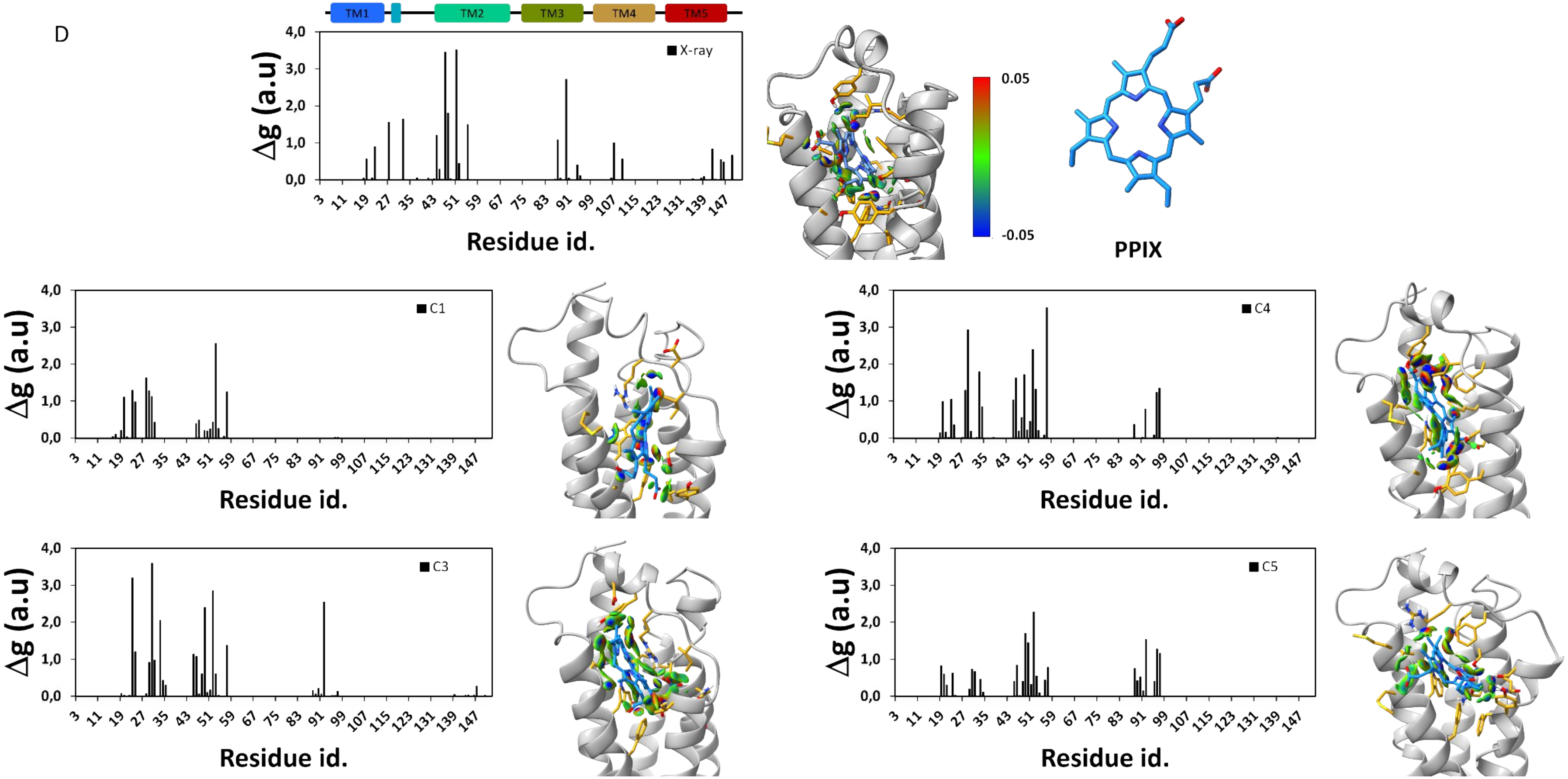


TM1
TM2
TM3
TM4
TM5
X-ray
Δg (a.u)
4,0
3,0
2,0
1,0
0,0
3 11 19 27 35 43 51 59 67 75 83 91 99 107 115 123 131 139 147
Residue id.
0.05
-0.05
PPIX
C1
Δg (a.u)
4,0
3,0
2,0
1,0
0,0
3 11 19 27 35 43 51 59 67 75 83 91 99 107 115 123 131 139 147
Residue id.
C4
Δg (a.u)
4,0
3,0
2,0
1,0
0,0
3 11 19 27 35 43 51 59 67 75 83 91 99 107 115 123 131 139 147
Residue id.
C3
Δg (a.u)
4,0
3,0
2,0
1,0
0,0
3 11 19 27 35 43 51 59 67 75 83 91 99 107 115 123 131 139 147
Residue id.
C5
Δg (a.u)
4,0
3,0
2,0
1,0
0,0
3 11 19 27 35 43 51 59 67 75 83 91 99 107 115 123 131 139 147
Residue id.

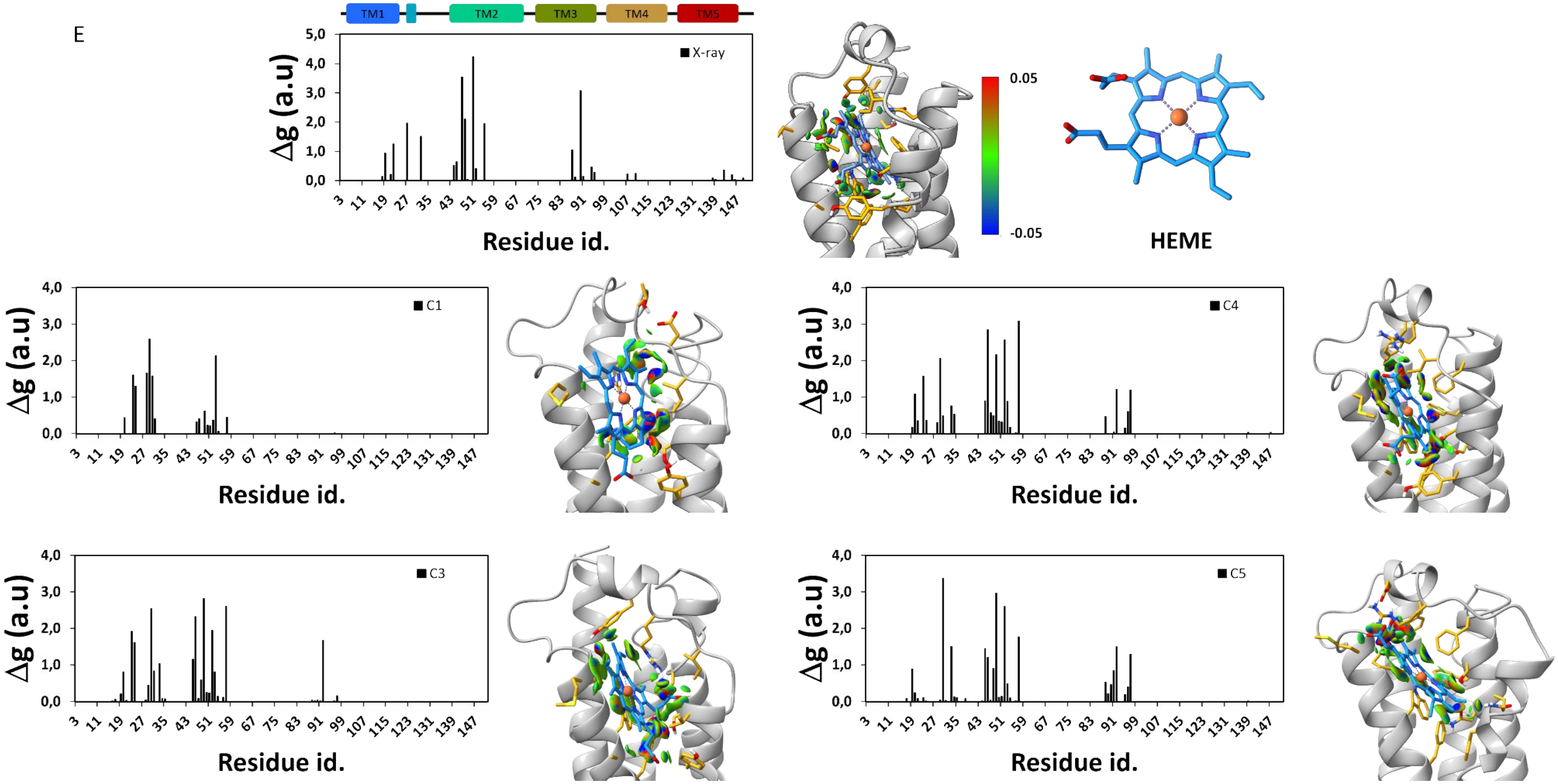


**Figure S9:** Ligand binding cavity and electronic interactions in *Bc*TSPO. 3D views show the *Bc*TSPO binding cavity (white ribbon) complexed with five different ligands shown in stick representation: A) Diazepam, B) Ro5-4864, C) PK 11195, D) HEME, and E) PPIX. For each complex, residues within 4 Å of the ligand are highlighted to define the active site. These structural representations are based on the X-ray crystal structure (PDB ID: 4RYI) and conformational clusters (C1 to C6) from Apo molecular dynamics (MD) simulations. Per-residue IGM contact scores $\Delta g_i$ of interacting BcTSPO residues, obtained by summing the atomic $\delta g$ contributions within each residue. The distributions are shown for both the X-ray structure and all MD simulation clusters (C1 to C6) to provide insights into the electronic interaction landscape within the binding site for each ligand. IGM $\delta g$ isosurfaces (isovalue 0.01 a.u.) are colored according to the signed density from blue = attractive interactions to red = non-bonding. Ligand-cluster complexes stability

### 4. Molecular dynamics simulations of ligands docked into *Bc*TSPO (4RYI) and cluster structures

#### 4.1 Protein and ligand RMSD

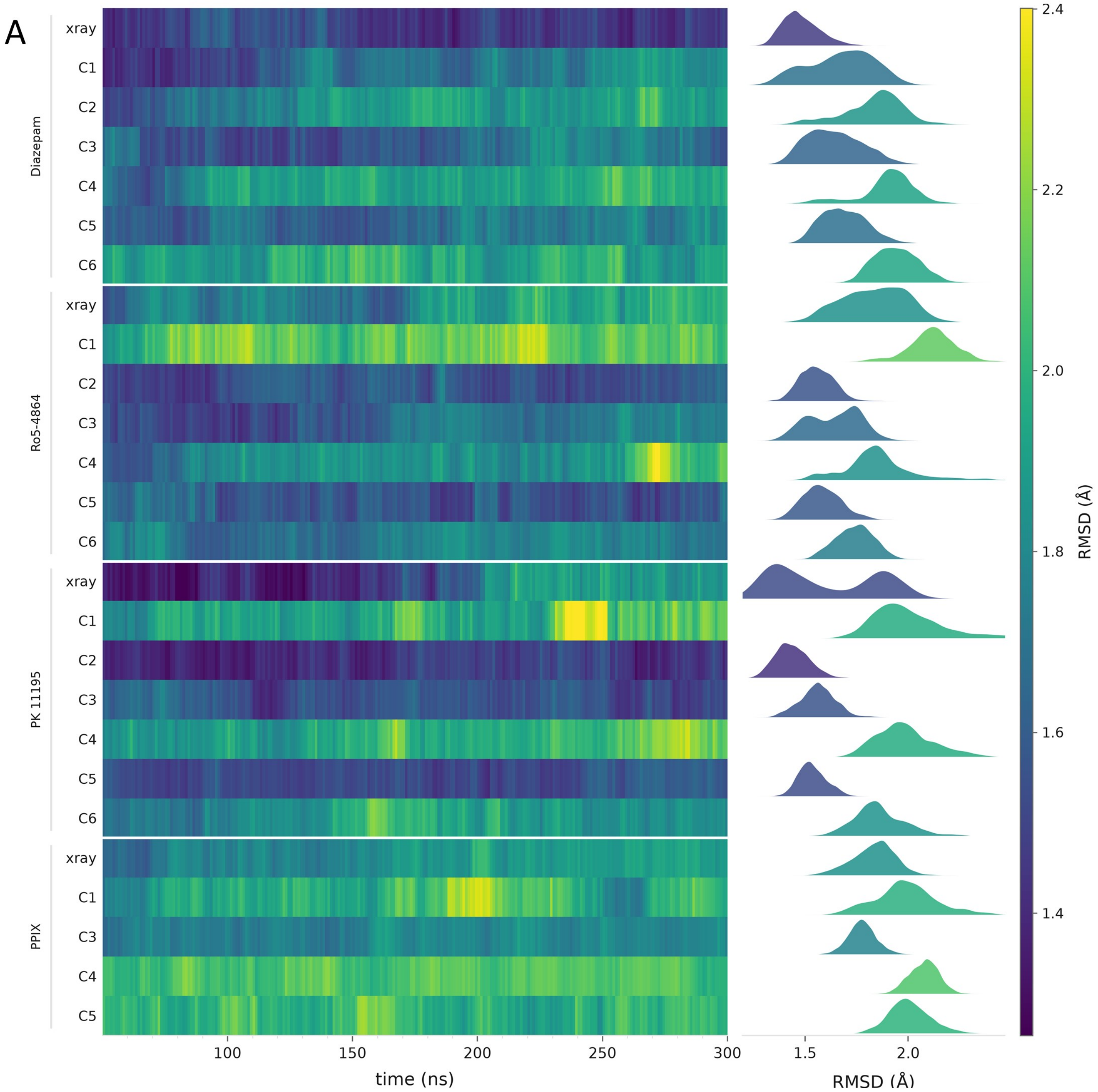

**B**

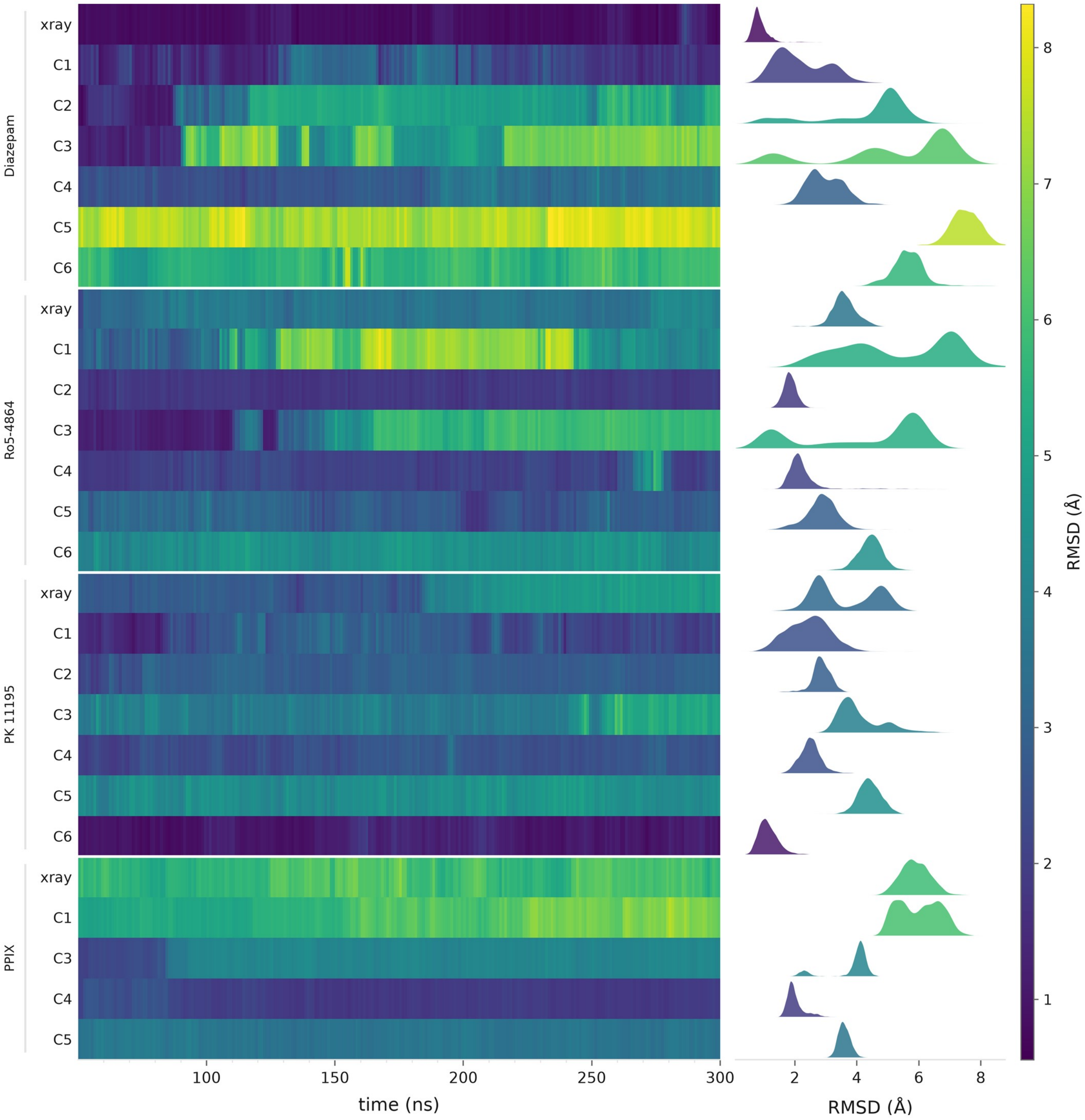


Diazepam
xray
C1
C2
C3
C4
C5
C6
Ro5-4864
xray
C1
C2
C3
C4
C5
C6
PK 11195
xray
C1
C2
C3
C4
C5
C6
PPIX
xray
C1
C3
C4
C5
100 150 200 250 300
time (ns)
2 4 6 8
RMSD (Å)
8
7
6
5
4
3
2
1
RMSD (Å)

C

PK 11195-X-ray complex

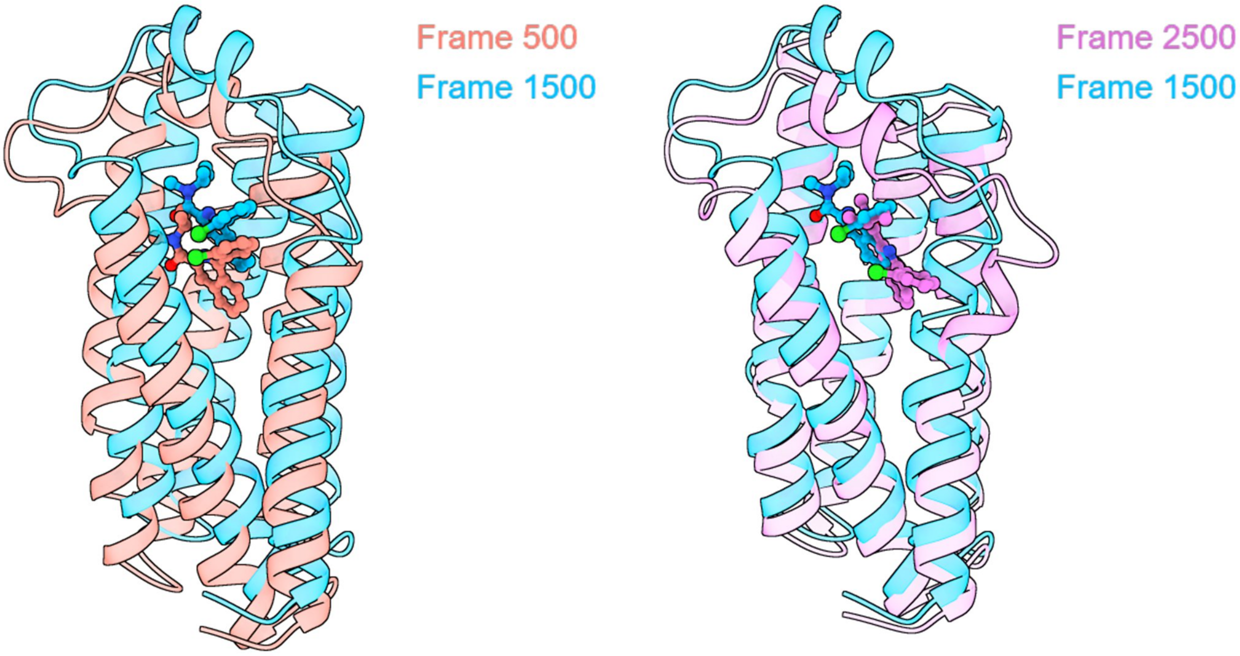


PK 11195-C3 complex

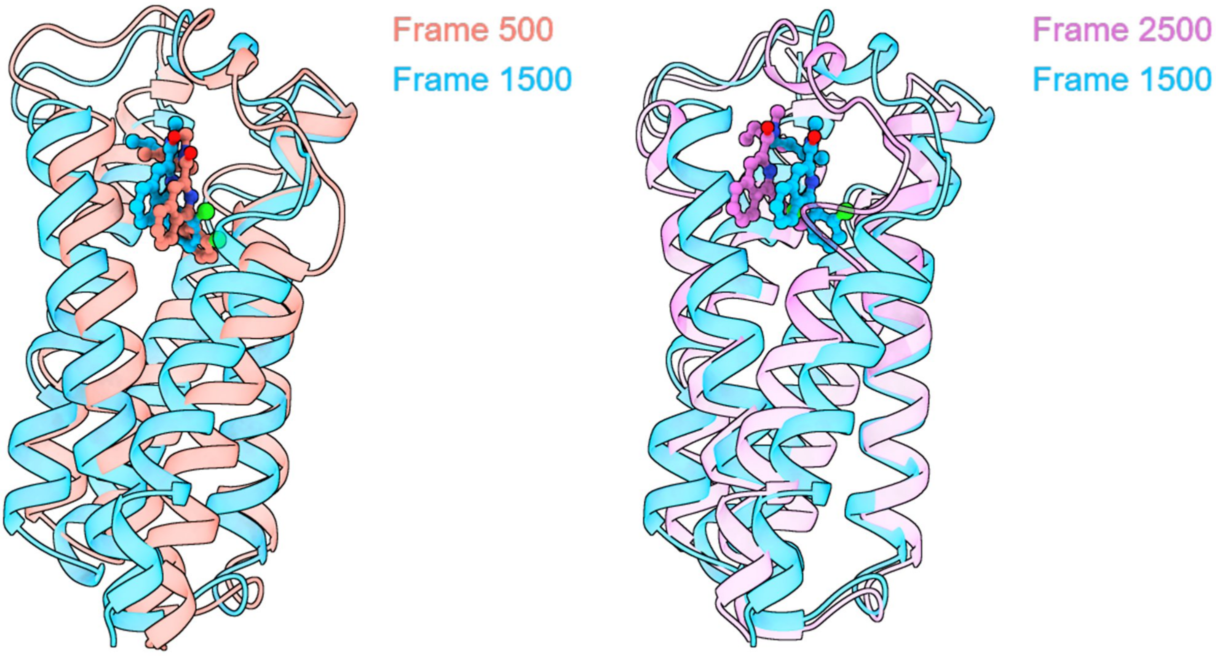

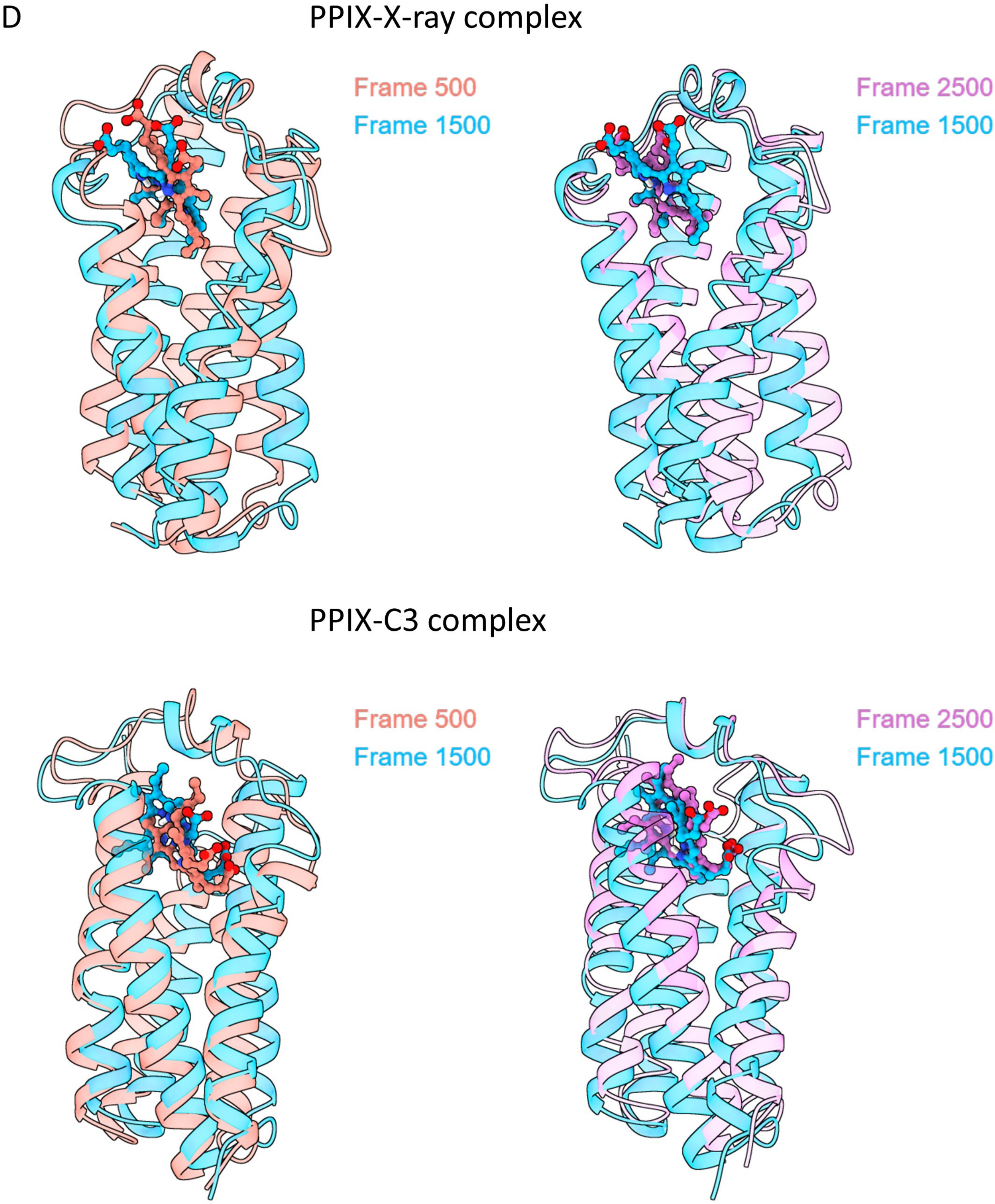



**Figure S10:** A) Protein RMSD (Å) heatmap across all docked *Bc*TSPO-ligand complexes (left) and their corresponding distribution (right) over frames 500 to 3000 of 300 ns (initial 50 ns discarded for equilibration). B) Ligand RMSD heatmap (left) and distribution. Both RMSDs were calculated by least-squares fit on the protein backbone. C) Overlay of docked PK 11195-X-ray and PK 11195-C3 complexes of 3 frames (500, 1500, 2500). Complex with the X-ray structure shows a two-peaked distribution in both protein backbone and ligand pose RMSDs whereas the one with C3 complex has a single distribution. D) Similar analysis for docked PPIX-X-ray and PPIX-C3 complexes which show single distribution (protein backbone and ligand).

#### 4.2 MMPBSA input parameters

```
# (AMBER) Possion-Boltzmann namelist variables
&pb
  ipb                  = 2                                              # Dielectric model for PB
  inp                  = 1                                              # Nonpolar solvation method
  sander_apbs          = 0                                              # Use sander.APBS?
  indi                 = 1.0                                            # Internal dielectric constant
  exdi                 = 80.0                                           # External dielectric constant
  emem                 = 4.0                                            # Membrane dielectric constant
  smoothopt            = 1                                              # Set up dielectric values for finite-difference grid edges that are located across the solute/solvent dielectric boundary
  istrng               = 0.0                                            # Ionic strength (M)
  radiopt              = 1                                              # Use optimized radii?
  prbrad               = 1.4                                            # Probe radius
  iprob                = 2.0                                            # Mobile ion probe radius (Angstroms) for ion accessible surface used to define the Stern layer
  sasopt               = 0                                              # Molecular surface in PB implict model
  arcres               = 0.25                                           # The resolution (Å) to compute solvent accessible arcs
  memopt               = 0                                              # Use PB optimization for membrane
  mprob                = 2.7                                            # Membrane probe radius in Å
  mthick               = 40.0                                           # Membrane thickness
  mctrdz               = 0.0                                            # Distance to offset membrane in Z direction
  poretype             = 1                                              # Use exclusion region for channel proteins
  npbopt               = 0                                              # Use NonLinear PB solver?
  solvopt              = 1                                              # Select iterative solver
  accept               = 0.001                                          # Sets the iteration convergence criterion (relative to the initial residue)
  linit                = 1000                                           # Number of SCF iterations
  fillratio            = 4.0                                            # Ratio between the longest dimension of the rectangular finite-difference grid and that of the solute
  scale                = 2.0                                            # 1/scale = grid spacing for the finite difference solver (default = 1/2 Å)
  nbuffer              = 0.0                                            # Sets how far away (in grid units) the boundary of the finite difference grid is away from the solute surface
  nfocus               = 2                                              # Electrostatic focusing calculation
  fscale               = 8                                              # Set the ratio between the coarse and fine grid spacings in an electrostatic focussing calculation
  npbgrid              = 1                                              # Sets how often the finite-difference grid is regenerated
  bcopt                = 5                                              # Boundary condition option
  eneopt               = 2                                              # Compute electrostatic energy and forces
  frcopt               = 0                                              # Output for computing electrostatic forces
  scalec               = 0                                              # Option to compute reaction field energy and forces
```

```
  cutfd                = 5.0                                            # Cutoff for finite-difference interactions
  cutnb                = 0.0                                            # Cutoff for nonbonded interations
  nsnba                = 1                                              # Sets how often atom-based pairlist is generated
  decompopt            = 2                                              # Option to select different decomposition schemes when INP = 2
  use_rmin             = 1                                              # The option to set up van der Waals radii
  sprob                = 0.557                                          # Solvent probe radius for SASA used to compute the dispersion term
  vprob                = 1.3                                            # Solvent probe radius for molecular volume (the volume enclosed by SASA)
  rhow_effect          = 1.129                                          # Effective water density used in the non-polar dispersion term calculation
  use_sav              = 1                                              # Use molecular volume (the volume enclosed by SASA) for cavity term calculation
  cavity_surften       = 0.0378                                         # Surface tension
  cavity_offset        = -0.5692                                        # Offset for nonpolar solvation calc
  maxsph               = 400                                            # Approximate number of dots to represent the maximum atomic solvent accessible surface
  maxarcdot            = 1500                                           # Number of dots used to store arc dots per atom
  npbverb              = 0                                              # Option to turn on verbose mode
/
# Decomposition namelist variables
&decomposition
  idecomp              = 2                                              # Which type of decomposition analysis to do
  dec_verbose          = 2                                              # Control energy terms are printed to the output
  print_res            = "within 10"                                    # Which residues to print decomposition data for
  csv_format           = 1                                              # Write decomposition data in CSV format
/
```

#### 4.3 ΔTOTAL energy from MM/PBSA analysis of all docked ligand-protein complexes over 300 ns MD runs

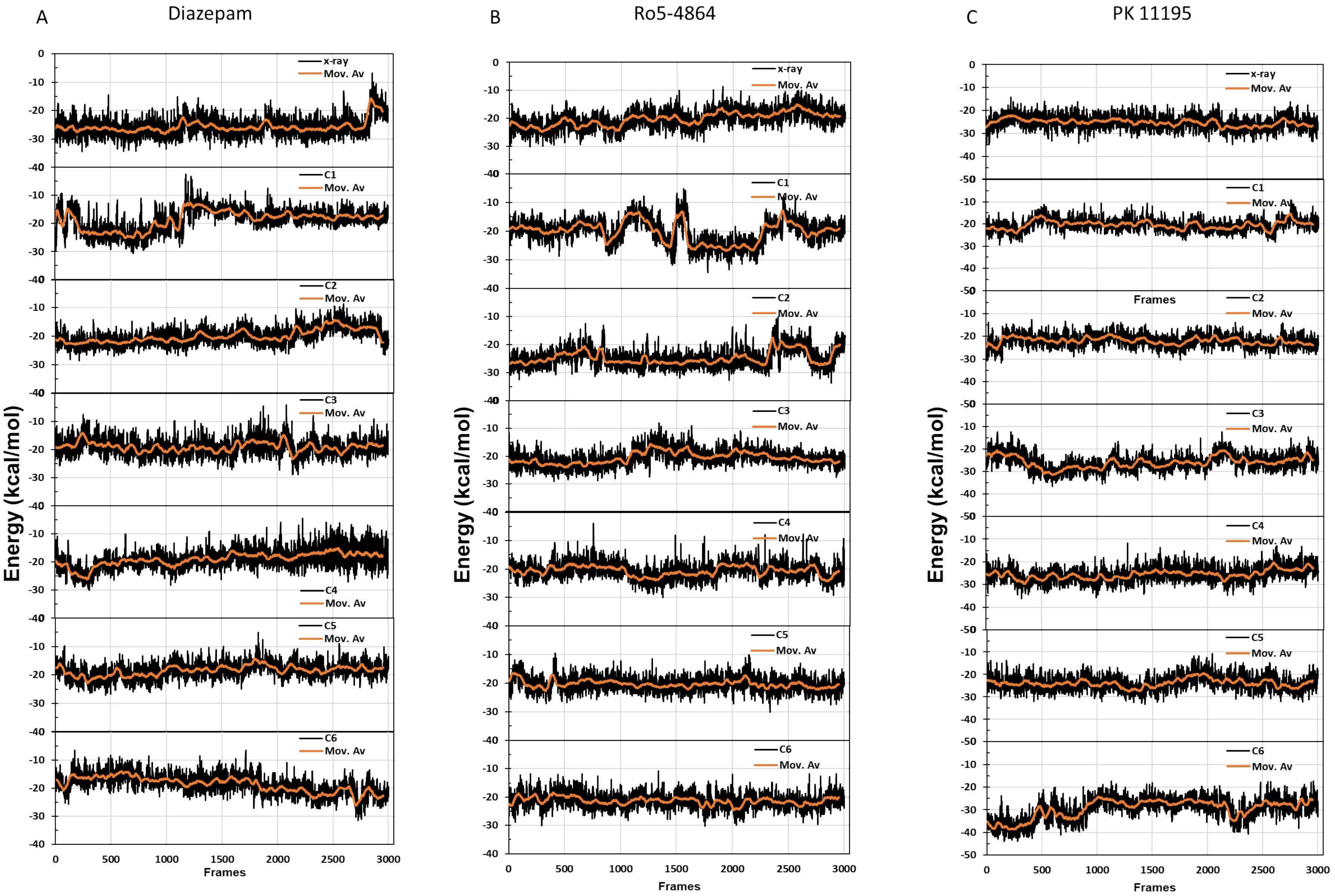

D

PPIX

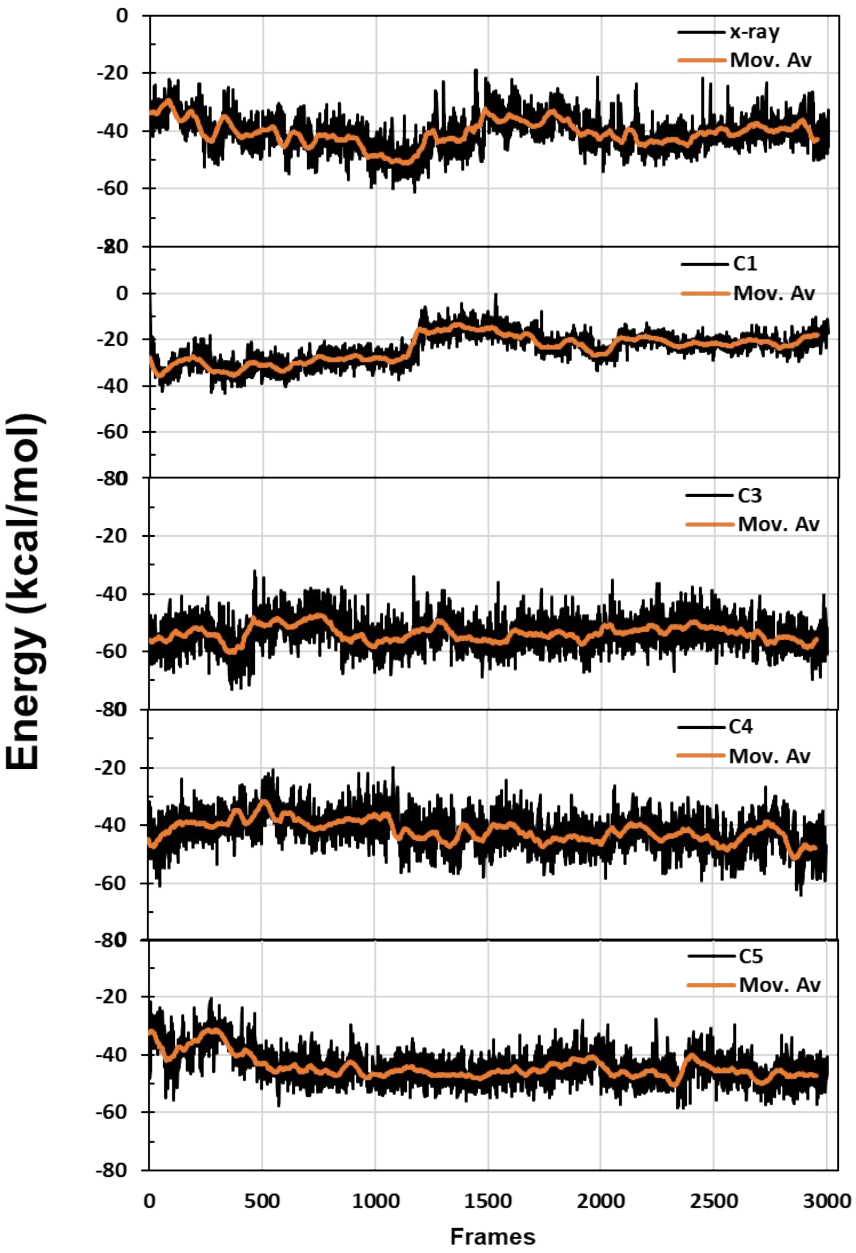

Energy (kcal/mol)
0
-20
-40
-60
-80
x-ray
Mov. Av
20
0
-20
-40
-60
-80
C1
Mov. Av
0
-20
-40
-60
-80
C3
Mov. Av
0
-20
-40
-60
-80
C4
Mov. Av
0
-20
-40
-60
-80
C5
Mov. Av
0
500
1000
1500
2000
2500
3000
Frames

**Figure S11:** ΔTOTAL (kcal/mol) over 3000 frames calculated using the MM/PBSA method for each ligand in complex with *Bc*TSPO (X-ray and clusters). Each column represents a distinct ligand: A) Diazepam, B) Ro5-4864, C) PK 11195 and D) PPIX. The black line represents the instantaneous total binding energy, while the orange line indicates the average of the energy profile over 50 frames.

#### 4.4 IGMPlot & MMPBSA analysis over 300 ns trajectory

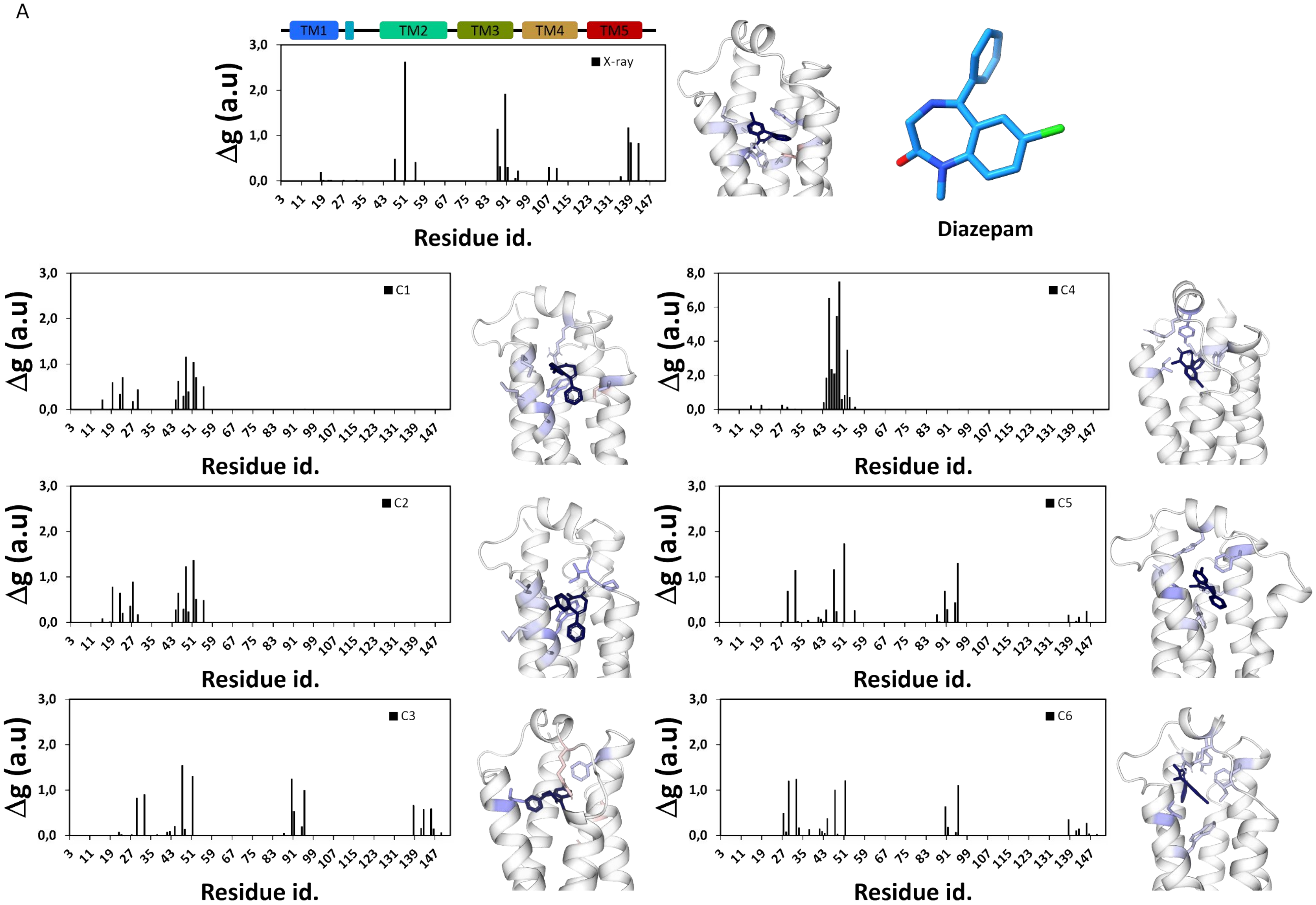

B

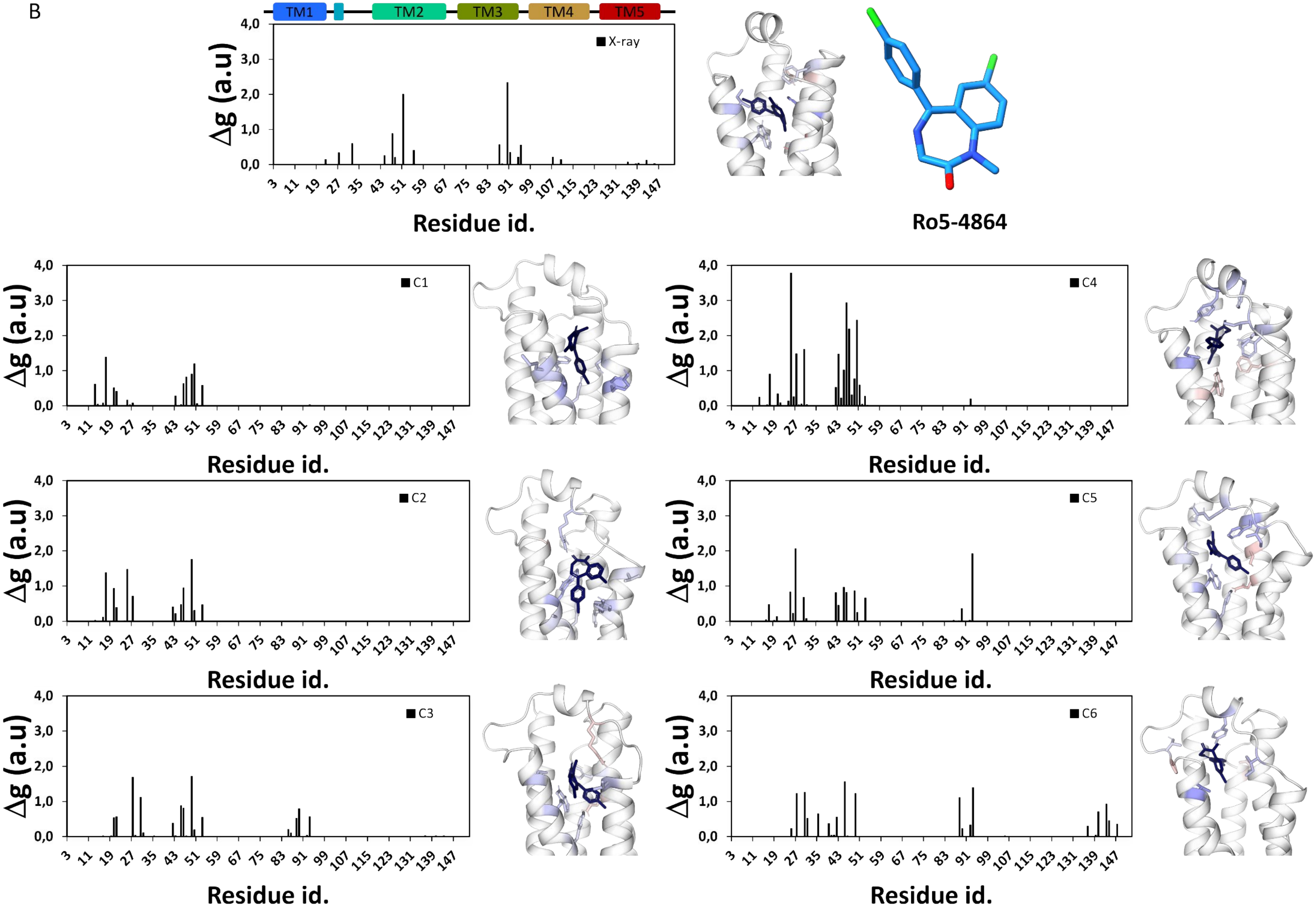

TM1
TM2
TM3
TM4
TM5
X-ray
Δg (a.u)
4,0
3,0
2,0
1,0
0,0
3 11 19 27 35 43 51 59 67 75 83 91 99 107 115 123 131 139 147
Residue id.
Ro5-4864
C1
Δg (a.u)
4,0
3,0
2,0
1,0
0,0
3 11 19 27 35 43 51 59 67 75 83 91 99 107 115 123 131 139 147
Residue id.
C4
Δg (a.u)
4,0
3,0
2,0
1,0
0,0
3 11 19 27 35 43 51 59 67 75 83 91 99 107 115 123 131 139 147
Residue id.
C2
Δg (a.u)
4,0
3,0
2,0
1,0
0,0
3 11 19 27 35 43 51 59 67 75 83 91 99 107 115 123 131 139 147
Residue id.
C5
Δg (a.u)
4,0
3,0
2,0
1,0
0,0
3 11 19 27 35 43 51 59 67 75 83 91 99 107 115 123 131 139 147
Residue id.
C3
Δg (a.u)
4,0
3,0
2,0
1,0
0,0
3 11 19 27 35 43 51 59 67 75 83 91 99 107 115 123 131 139 147
Residue id.
C6
Δg (a.u)
4,0
3,0
2,0
1,0
0,0
3 11 19 27 35 43 51 59 67 75 83 91 99 107 115 123 131 139 147
Residue id.

C

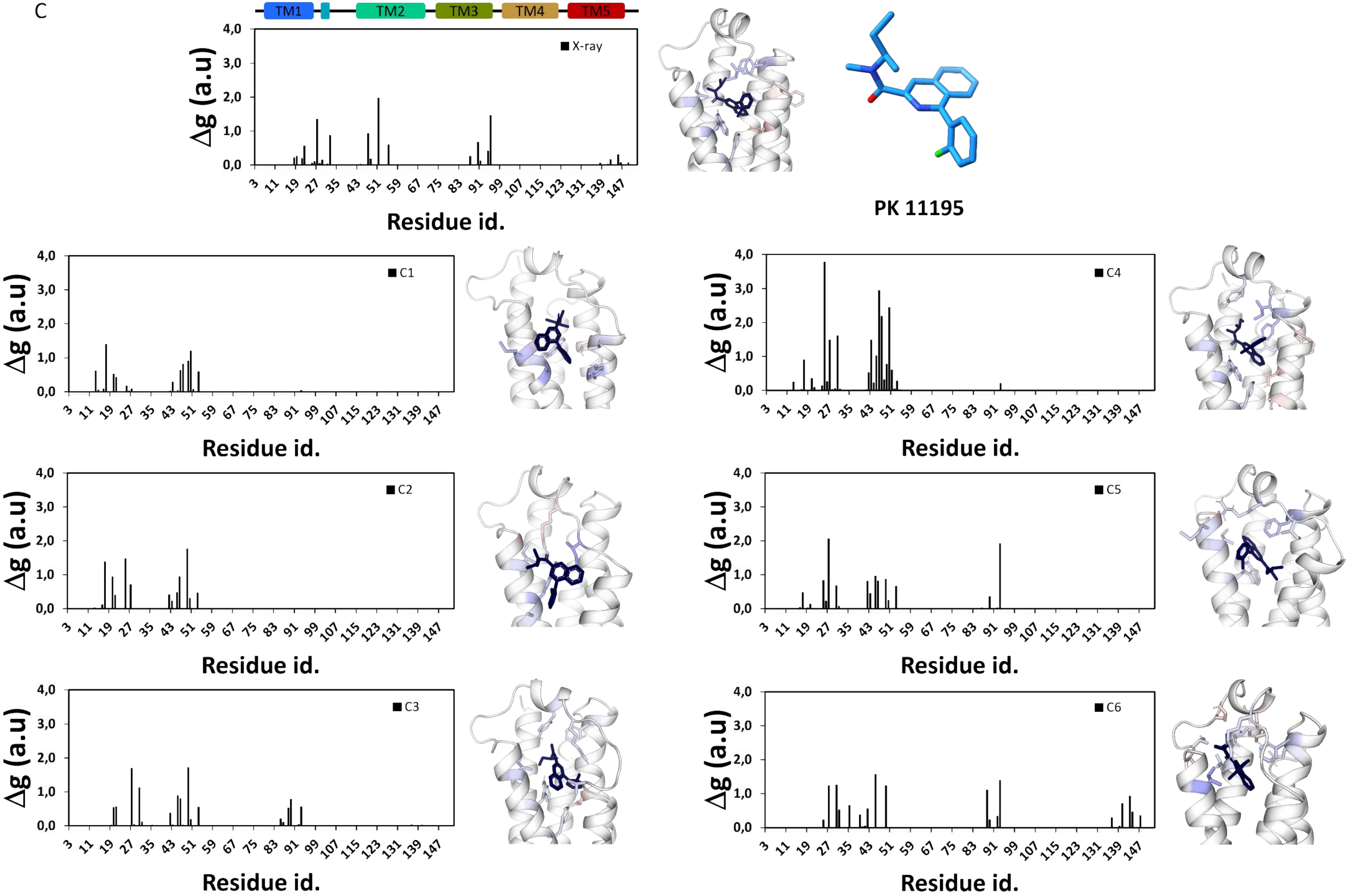

TM1
TM2
TM3
TM4
TM5
X-ray
Δg (a.u)
4,0
3,0
2,0
1,0
0,0
3 11 19 27 35 43 51 59 67 75 83 91 99 107 115 123 131 139 147
Residue id.
PK 11195
C1
Δg (a.u)
4,0
3,0
2,0
1,0
0,0
3 11 19 27 35 43 51 59 67 75 83 91 99 107 115 123 131 139 147
Residue id.
C4
Δg (a.u)
4,0
3,0
2,0
1,0
0,0
3 11 19 27 35 43 51 59 67 75 83 91 99 107 115 123 131 139 147
Residue id.
C2
Δg (a.u)
4,0
3,0
2,0
1,0
0,0
3 11 19 27 35 43 51 59 67 75 83 91 99 107 115 123 131 139 147
Residue id.
C5
Δg (a.u)
4,0
3,0
2,0
1,0
0,0
3 11 19 27 35 43 51 59 67 75 83 91 99 107 115 123 131 139 147
Residue id.
C3
Δg (a.u)
4,0
3,0
2,0
1,0
0,0
3 11 19 27 35 43 51 59 67 75 83 91 99 107 115 123 131 139 147
Residue id.
C6
Δg (a.u)
4,0
3,0
2,0
1,0
0,0
3 11 19 27 35 43 51 59 67 75 83 91 99 107 115 123 131 139 147
Residue id.

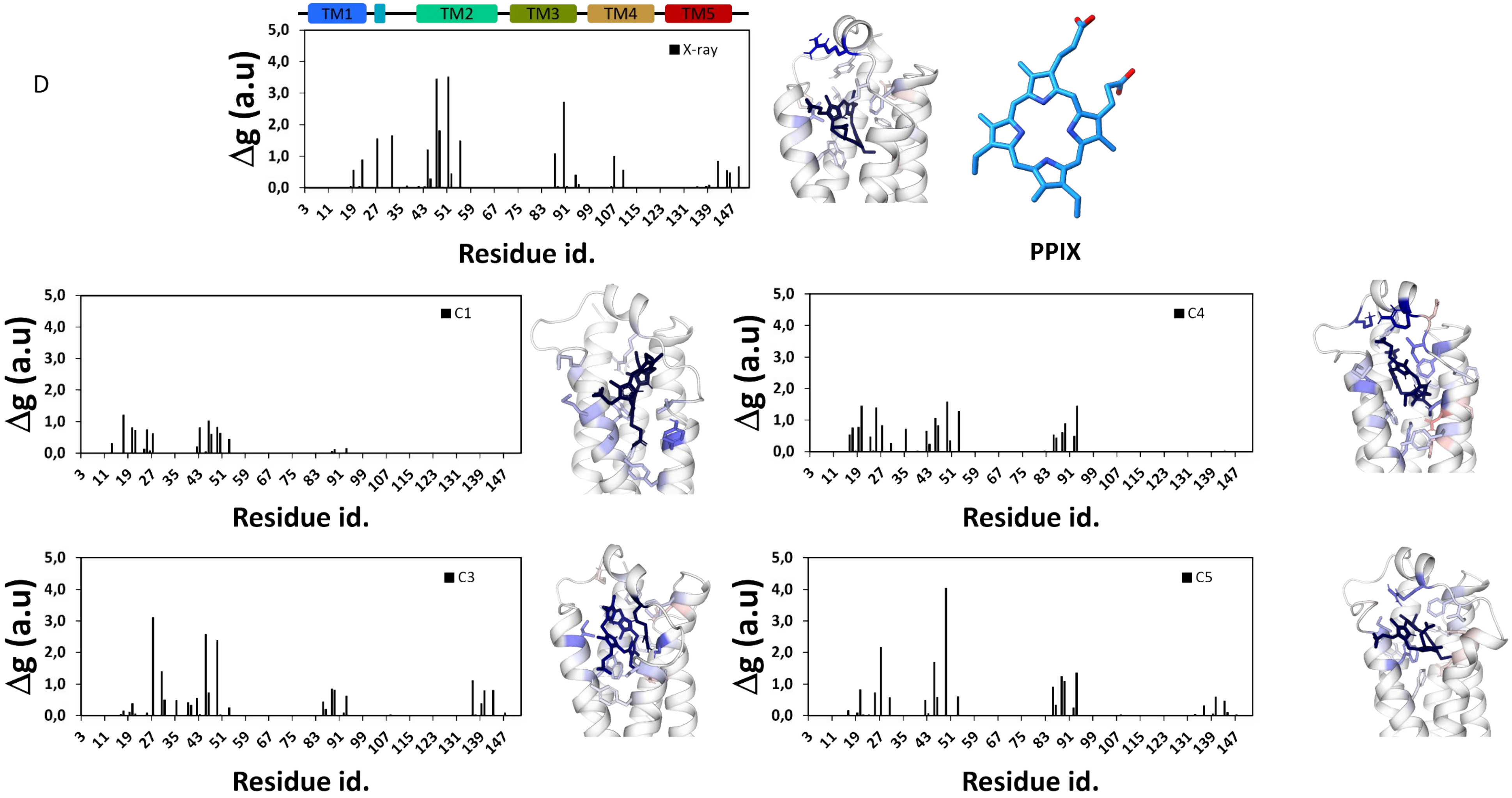


**Figure S12:** Structural views and per-residue electron density decomposition for *Bc*TSPO-ligand binding. (A-E) 3D views of the *Bc*TSPO binding cavity (white ribbon) complexed with (A) PK 11195, (B) Diazepam, (C) Ro5-4864, and (D) PPIX (stick representation). Interacting residues within 5 Å of each ligand are highlighted. These structural views correspond to the X-ray crystal structure (PDB ID 4RYI) and conformational clusters (C1 to C6) identified from apo molecular dynamics simulations. The histograms of the integrated promolecular electron density ($\Delta g$) for *Bc*TSPO amino acids interacting for each complex’s protein ligand. $\Delta g$ represents the sum of the electron density of all atoms in each residue, integrated over 100 ns trajectory. These histograms are shown for both the X-ray structure and all clusters (C1 to C6), providing insights into the overall electronic interactions within the binding site.

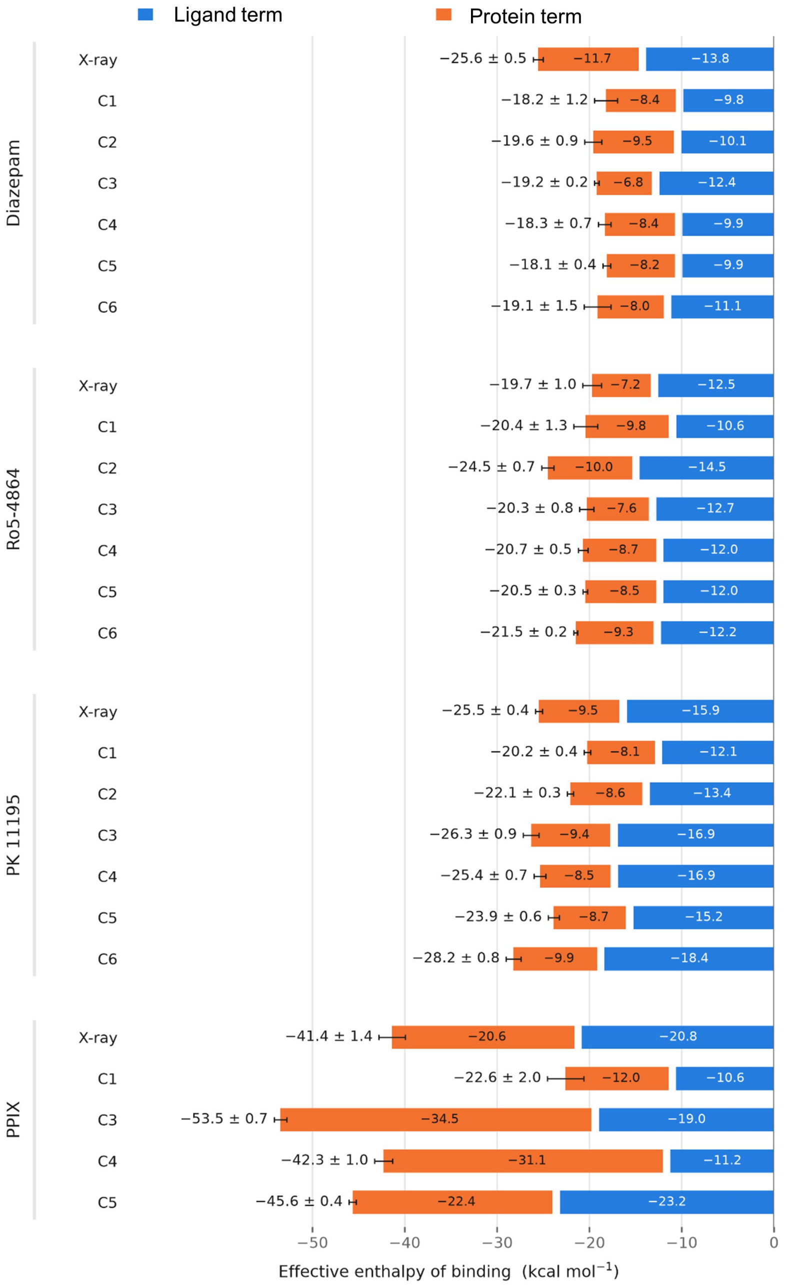


**Figure S13:** Bar split each binding energy into ligand’s self-term (including 1/2 non-polar) in blue and the protein-attributed remainder in orange. Standard error of the mean is indicated. Decomposition from idecomp=2, which splits each protein-ligand interaction between the two partners. Since inp=1 was used in MM/PBSA calculations, the non-polar solvation term is not resolved per residue. So, half of it is assigned to the ligand and half to the protein.

### 5. Sequence alignment

```
                                                           40         51
BcTSPO      MFMKKSSIIVFLLTYGL--------FYVSSVLFPIDRTWYDALEKPSWTPPGMTIGMIWA  52
RsTSPO      --MNM-DWALFLTFLAACGAPATT---GAL---LKPDEWYDNLNKPWWNPPRWVFPLAWT  51
CtTSPO      --MNK-QILTLALCIGLC---LAVGFAGSTFTPKPASWYYTTLVKPSWNPPDWLFPPVWT  54
mTSPO       --MPE-SW---VPAVGLTLVPSLGGFMGAYFVRGEGLRWYAGLQKPSWHPPRWTLAPIWG  54
hTSPO1      --MAP-PW---VPAMGFTLAPSLGCFVGSRFVHGEGLRWYAGLQKPSWHPPHWVLGPVWG  54
              *            .            :         :*  * ** * **   :   *

                                                 87 90   95
BcTSPO      VLFGLIALSVAIIYNNYGFKPKTF---WFLFLLNYIFNQAFSYFQFSQKNLFLATVDCLL  109
RsTSPO      SLYFLMSLAAMRVAQL-----EGSGQALAFYAAQLAFNTLWTPVFFGMKRMATALAVVMV  106
CtTSPO      ILFIMMGTALAKVLG-TGWKKNEVNVGVVLFAIQLMLNLGWSASFFGMQSPLAGLVDIVL  113
mTSPO       TLYSAMGYGSYIVWKELGGFTEDAMVPLGLYTGQLALNWAWPPIFFGARQMGWALADLLL  114
hTSPO1      TLYSAMGYGSYLVWKELGGFTEKAVVPLGLYTGQLALNWAWPPIFFGARQMGWALVDLLL  114
             *:  :. .   :        :       ::  :  :*  :    *. :    . .  ::

                                        138    145
BcTSPO      VAITTLLLIAVSSKLSKVSTWLLIPYFLWSAFATYLSWTIYSIN-----------       153
RsTSPO      MWLFVAATMWAFFQLDTWAGVLFVPYLIWATATTGLNFEAMRLNWNRPEAR----       157
CtTSPO      LWIFIVLTMLAFARVSKPASLLLVPYLCWVSFASYLNFTILQLNP----------       158
mTSPO       VSGVATATTLAWHRVSPPAARLLYPYLAWLAFATVLNYYVWRDNSGRRGGSRLAE       169
hTSPO1      VSGAAAATTVAWYQVSPLAARLLYPYLAWLAFTTTLNYCVWRDNHGWRGGRRLPE       169
            :         .  ::.  :  *: **: * : :: *.:     *
```

**Figure S14:** Sequence alignment of different TSPO species (*Bc*TSPO, *Rs*TSPO, *Ct*TSPO for *Chlorobium tepidum* TSPO, mTSPO, and hTSPO1 for human TSPO isoform 1). Identical residues are marked with an asterisk (*), conserved substitutions with a colon (:), and semi-conserved substitutions with a period (.). The alignment highlights regions of structural conservation across the different TSPO homologs. Residues in the binding cavity of *Bc*TSPO are highlighted in yellow.
